# Genome-wide CRISPR Screens Link β-glucocerebrosidase Regulators to the Genetic Architecture of Parkinson’s Disease

**DOI:** 10.64898/2026.12.10.773003

**Authors:** Melissa A. Roberts, Shan V. Andrews, Natasha M. Puri, Connie Ha, Brian Lau, Michael T. Maloney, Lily Sarrafha, Jian Guo, Sonnet S. Davis, Wondwossen M. Yeshaw, Marcus Y. Chin, Oliver B. Davis, Jung H. Suh, Dara E. Leto, Thomas Sandmann, Anastasia G. Henry

## Abstract

Heterozygous *GBA1* variants are the most common genetic risk factor for Parkinson’s disease (PD), yet only a minority of *GBA1* variant carriers develop disease. This incomplete penetrance suggests that additional factors, including genetic modifiers, ultimately determine individual disease risk. One contributing factor may be endolysosomal GCase activity itself, whose regulation remains poorly understood. To identify positive and negative regulators of GCase activity, we performed parallel genome-wide CRISPR knockout screens in wild type cells and cells expressing a PD-linked *GBA1* variant (E326K) that has reduced GCase activity, revealing shared and divergent genetic modifiers, including some that rescue variant activity. Screen hits define regions enriched for PD GWAS heritability and nominate potential causal genes at PD loci. Across several whole-genome sequencing cohorts, PD cases exhibit evidence of increased burden of rare, damaging variants in GCase enhancer genes and decreased burden of these variants in E326K-specific suppressor genes. Taken together, our results implicate GCase activity in PD through both common and rare genetic drivers, providing the first evidence that genetic variation boosting GCase activity is protective against PD.

## Main

Variants in *GBA1* constitute the most common genetic risk factors for Parkinson’s disease (PD), affecting 5-20% of PD patients^1,2^. Homozygous or compound heterozygous *GBA1* variants cause the lysosomal storage disorder Gaucher disease (GD), whereas heterozygous variants, including PD-specific variants such as E326K, increase risk for PD. However, it is estimated that only 10-30% of *GBA1* carriers develop PD^3–5^. The genetic factors regulating this incomplete penetrance are incompletely understood; however, previous studies have suggested that GBA1-PD patients have a higher burden of deleterious variants in lysosomal storage disease (LSD) genes^6^ and higher PD polygenic risk scores^7^ compared to *GBA1* variant carriers without PD. Deficits in the levels and activity of the enzyme encoded by *GBA1*, glucocerebrosidase (GCase), have also been observed in sporadic PD patients (sPD, those without pathogenic variants in *GBA1*, *LRRK2*, or *SNCA*) relative to controls^8–12^, suggesting that GCase deficiency may play a broader role in PD pathogenesis beyond *GBA1* pathogenic variant carriers. While prior CRISPR-based screens^13–16^ have provided important insights into the regulation of GCase activity, a comprehensive understanding of the genetic networks that modulate GCase function remains incomplete. A particular unmet need is the systematic identification of modifiers across the full spectrum of GCase regulation, including both enhancers and suppressors, and their potential to act specifically in the context of PD-linked *GBA1* variants. The relationship of these GCase modifiers to the genetic architecture of PD, including both rare and common genetic drivers, also remains unclear.^13–16^.

To address these gaps, we conducted parallel genome-wide CRISPR knockout (KO) screens in wild type (WT) and E326K variant A549 cell lines. The A549 lung carcinoma cell line was selected for these screens based on their sensitivity to changes in GCase activity and high expression of LRRK2, a putative regulator of GCase activity and established PD risk gene. We leveraged a highly selective fluorescence-quenched activity-based probe of endolysosomal GCase activity^17^ to identify genes whose knockout decreased or increased GCase activity, termed “GCase enhancers” and “GCase suppressors,” respectively. Using summary statistics from the largest PD genome-wide association study (GWAS) conducted to date^18^, we evaluated whether PD heritability is enriched in regions surrounding GCase modifier genes and leveraged our screening results to nominate causal genes in PD GWAS loci. Using four independent whole genome sequencing (WGS) cohorts of PD cases and controls, we quantified differential burden of rare, predicted damaging variants in GCase enhancers and suppressors. Together, our work maps the GCase activity regulatory network and suggests that common and rare genetic drivers act through this network to either elevate risk for or protect against PD.

We first optimized the use of the LysoFQ-GBA^17^ reporter for flow cytometry and confirmed the expected reduction in GCase enzymatic activity in E326K A549 cells (Extended Data Fig. 1a). With this readout validated, we introduced a genome-wide sgRNA library containing 4 guides per gene and 1,000 non-targeting controls^19^ into WT and E326K A549 cells stably expressing Cas9 nuclease (Fig. 1a). Guide-expressing cells were treated with LysoFQ-GBA, and the brightest 25% and dimmest 25% populations, corresponding to knockout cells with the highest and lowest levels of GCase activity, respectively, were isolated by fluorescence-activated cell sorting (FACS) (Fig. 1a).

**Figure 1.**
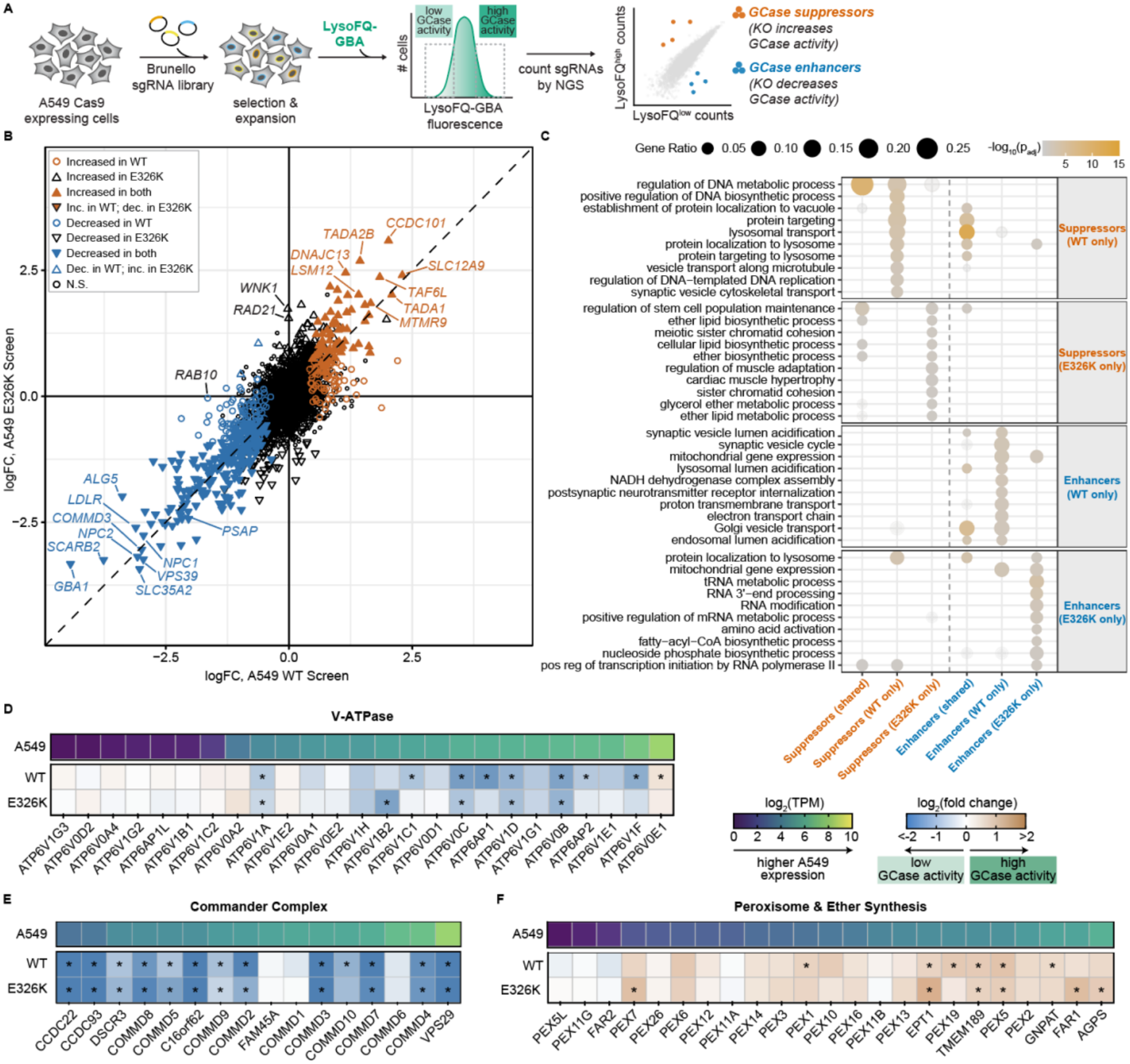
Parallel genome-wide screens reveal shared and distinct modifiers of GCase activity in WT and E326K cells. **(A)** Schematic of the genome-wide screen design. A549 cells expressing wild-type *GBA1* or the E326K variant were transduced with a lentiviral sgRNA library (4 guides per gene). sgRNA-expressing cells were antibiotic selected and expanded, incubated in 2.5 µM LysoFQ-GBA for 2 hours, and the highest 25% and lowest 25% GCase activity cells were sorted by FACS. Guides from each population were sequenced to determine enrichment of gene knockouts. **(B)** Scatter plot comparing gene-level log2 fold changes (logFC) between wild type (x-axis) and E326K (y-axis). Genes are colored and shaped according to their significance (FDR < 0.05 and ≥1.2-fold change in either direction) across the two screens: increased in WT only (open orange circle), increased in E326K only (open black triangle), increased in both (filled orange triangle), decreased in WT only (open blue circle), decreased in E326K only (open black inverted triangle), decreased in both (filled blue inverted triangle), and not significant (N.S., black circle). **(C)** Gene Ontology (biological process) enrichment analysis of GCase suppressor and enhancer hits (excluding *GBA1*) specific to the WT or E326K genotypes. Significant terms were filtered based on semantic similarity to reduce redundancy (see Methods). Dot size reflects the gene ratio (proportion of genes in the pathway represented among hits) and color reflects the −log10(adjusted P value) of the enrichment. The top 10 terms (based on adjusted p-value) for each gene list are displayed, and results are shown within all 6 possible gene list groups (e.g. shared or specific enhancers and suppressors). The top terms from the shared enhancer and suppressor gene lists are displayed in Extended Data Fig. 1f. **(D-F)** Heatmaps of V-ATPase **(D)**, Commander complex **(E)**, and peroxisome and ether lipid biosynthesis genes **(F)** showing baseline expression in A549 cells^47^ (log-transformed transcripts per million, top color bar) and log2 fold change in gene-level abundance between GCase^High^ and GCase^Low^ activity populations in the WT and E326K screens (blue–red scale). Asterisks denote statistically significant hits (FDR < 0.05).

Our parallel CRISPR screens demonstrated consistent signal across replicates (Extended Data Fig. 1b,c) and yielded a total of 687 significant (FDR < 0.05 and 1.2-fold change in either direction) regulators of GCase activity in at least one genotype. Of these hit genes, 270 were shared across both genotypes, including 201 enhancer hits and 69 suppressor hits (Fig. 1b, Supplementary Data 1). Among the shared enhancer hits were positive controls *GBA1* (Extended Data Fig. 1d, e, logFC_WT_ = −4.43, logFC_E326K_ = −3.33), *SCARB2* (logFC_WT_ = −3.76, logFC_E326K_ = −3.24) which encodes LIMP2, the receptor that enables GCase delivery to the endolysosomal pathway^20^, and *PSAP* (logFC_WT_ = −2.20, logFC_E326K_ = −2.36), which encodes prosaposin, a precursor to the GCase co-activator saposin C^21^. Gene ontology analyses of WT and E326K enhancer and suppressor hits revealed that the most significant pathway enrichment results were shared across genotypes, an expected result given the concordance of hits (Fig. 1c, Extended Data Fig. 1f, Supplementary Data 2). Among the most enriched pathways were terms related to lysosomal protein transport (e.g., ‘protein localization to lysosome,’ ‘lysosomal transport’) among suppressor hits and endolysosomal acidification (e.g., ‘lysosomal lumen acidification,’ ‘endosomal lumen acidification’) among enhancer hits, highlighting pathways with clear relevance to GCase trafficking and endolysosomal activity (Fig. 1c). In addition to hits implicated in lysosome biogenesis and acidification (Fig. 1d), we detected hits in genes associated with multiple other cellular pathways and compartments, including the Commander complex, which was recently identified as a GCase activity and lysosomal regulator^14^; peroxisome biogenesis; HOPS/CORVET complexes; adaptor protein complexes; and myotubularin-related (MTMR) lipid phosphatase family genes (Fig. 1e,f, Extended Data Fig. 2). These findings are consistent with regulation of GCase activity by multiple, functionally distinct cellular pathways.

Across all genes, effect sizes were modestly correlated between the WT and E326K screens (Spearman correlation, ρ = 0.26) but this correlation increased substantially when restricting to hits in either screen (ρ = 0.81) and both screens (ρ = 0.91), suggesting that among identified regulators, the magnitude of effect on GCase activity is largely genotype-independent.

Our screens identified 165 hits unique to the WT background and 250 unique to the E326K background. An example of a WT-specific hit was *RAB10* (logFC_WT_ = −1.65, logFC_E326K_ = −0.04), a Rab GTPase phosphorylated by the PD-associated kinase LRRK2^22^. Examples of E326K-specific hits include *WNK1* (logFC_WT_ = −0.03, logFC_E326K_ = 1.73), *RAD21* (logFC_WT_ = −0.01, logFC_E326K_ = 1.55), and *GRN* (logFC_WT_ = 0.08, logFC_E326K_ = −0.53). These results suggest that while most GCase regulators are conserved across genotypes, the mild loss of function imparted by E326K^23^ reveals additional genotype-dependent GCase suppressors and enhancers.

Genome-wide screens prioritize unbiased coverage over per-gene sensitivity; we therefore rescreened candidate hits in a focused sublibrary, where increased sgRNA representation and replicate depth allow both greater sensitivity to modest phenotypes and stringent exclusion of false positives. We re-tested candidates identified in the genome-wide screens with the LysoFQ-GBA reporter using a custom “GCase Regulators” sgRNA library (6 guides per gene) and confirmed that 80 percent of the hits (769 of the 959 hits across both screens) remain significant (consistent sign of effect and nominal p-value < 0.05; Extended Data Fig. 3a-c, Supplementary Data 1).

Because multiple genes involved in lysosome biogenesis, acidification, and endolysosomal trafficking significantly impaired GCase activity, we sought to determine which hit genes influence GCase activity through broader effects on lysosome function. We re-screened the GCase Regulators sgRNA library with an orthogonal readout and sorted cells according to acidic compartment abundance (LysoView) (Extended Data Fig. 3d). About half of the hit genes from our GBA-WT batch retest screen were also hits (FDR < 0.05 and ≥1.2-fold change in either direction) in the lysosome function screen (202 out of 406 hits from the batch retest), suggesting that this subset of genes may be modifying GCase activity by influencing lysosome homeostasis (Extended Data Fig. 3e).

Having observed some genotype-specific differences within our own paired screens, we next asked how well GCase regulators replicate across published screens that vary broadly in cell type, genotype, and screening methodology. We compared our findings to four previous CRISPR screens of GCase activity, each of which differ from the A549 screens conducted herein in at least two of the following aspects: investigated cell line and *GBA1* genotype, CRISPR library modality and size, GCase activity reporter, and reporting of both enhancer and suppressor hits^13–16^ (Extended Data Figs. 4-5). Most identified hits are only reported in a single screen, a result that is likely driven by both technical and biological differences in screen design and by the specific thresholds applied in each study. Despite these differences, correlations between effect sizes among shared hits are moderate to strong, particularly when comparing our A549 WT screen to the previous HEK WT screen^14^ (ρ = 0.71), and when comparing our A549 E326K screen to the previous H4 WT screen^15^ (ρ = 0.73), suggesting that our screens identified hits that are consistent with multiple independent efforts across distinct genetic backgrounds. Seven genes were identified as GCase enhancer hits across all genome-wide screens in human cells (WT and E326K screens;^14,15^): *GBA1*, *SCARB2*, *RAB7A*, *WDR91*, *VPS39*, *VPS41*, and *RRAGC* (Extended Data Figs. 4-5). Future studies would benefit from expanding the range of cell types investigated while also limiting technical differences across screens (e.g. by continuing use of LysoFQ-GBA).

We next sought to establish the relevance of our identified regulators of GCase activity to human disease by integrating our results with genetic data spanning both common and rare variation. First, to understand if regions of the genome containing GCase activity regulators were enriched for PD-associated common variants, we leveraged PD GWAS summary statistics from subjects of European ancestry^18^ to perform linkage disequilibrium score regression (LDSC). We observed significant enrichment of PD heritability in regions defined by hits (excluding *GBA1* itself) from both the WT (p = 9.28E-4) and E326K (p = 8.63E-5) screens; significant enrichment was also observed when examining regions defined by E326K enhancers (p = 2.21E-3) and suppressors (p = 5.59E-3) separately (Fig. 2a). To evaluate the specificity of this enrichment, we repeated these LDSC analyses using GWAS summary statistics from 107 traits across the phenotypic spectrum. No other neurological or neurodegenerative disease beyond PD showed nominally significant (p < 0.05) enrichment in regions defined by GCase activity hits from either screen. This result suggests that GCase activity is uniquely relevant to PD GWAS signal rather than neurological or neurodegenerative disease more broadly. Of note, a set of 6 correlated immune cell phenotypes reflecting peripheral blood cell counts and compositions displayed consistently stronger enrichment than PD across regions defined by both screens (Extended Data Fig. 6, Supplementary Data 3). This enrichment is consistent with the known hematological manifestations observed in Gaucher disease and recent evidence that PD GWAS variants modulate myeloid cell gene expression^24,25^. Overall, these data suggest that common variation influences GCase activity in a manner specific to PD rather than neurodegenerative disease broadly, and that this regulatory network intersects with immune cell biology relevant to both PD and Gaucher disease.

**Figure 2.**
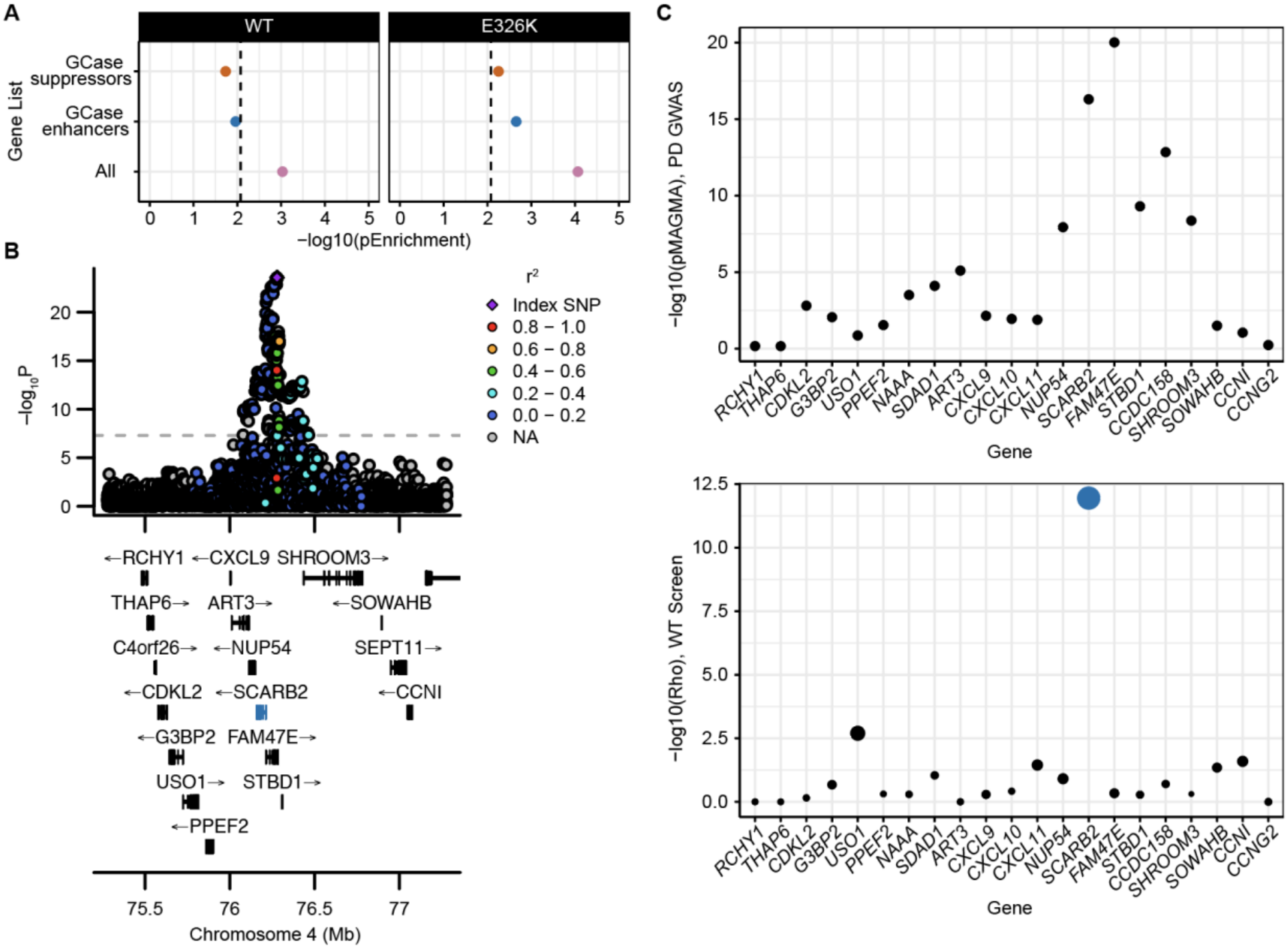
GCase screen hits define regions enriched for PD GWAS heritability and nominate potential causal genes at PD loci. **(A)** LD score regression results quantifying the enrichment of PD GWAS^18^ signal in regions defined by all screen hits, or suppressors or enhancers separately, in both WT and E326K screens. Dashed lines indicate Bonferroni corrected p-value thresholds for six tests. **(B)** Regional association plot for *FAM47E*/*STBD1* region on chromosome 4 from PD GWAS^18^ (Locus #40), with variant points colored by linkage disequilibrium r^2^ value with the index SNP in 1000 Genomes European samples, as generated by the locuszoomr R package^48^. In the gene track, genes are colored by hit status from WT/E326K screens (black = not a hit in either screen, blue = enhancer hit in both screens). **(C)** Gene-based p-values generated from PD GWAS data via MAGMA (top) and Rho values from the WT screen (bottom) for each gene in the *FAM47E*/*STBD1* region, arranged by genomic position. In the bottom panel, screen hits are indicated by color (black = not a hit, blue = enhancer hit) and point size is proportional to enrichment fold change.

While these results demonstrate a connection of PD GWAS signal to GCase activity at the genome-wide level, we next asked whether our screen could help nominate candidate causal genes at individual PD GWAS loci. For example, a region harboring *SCARB2* contains a well-established genome-wide significant signal for PD (Fig. 2b). There is strong consensus for *SCARB*2 as the causal gene in this region^26^ given LIMP2’s role in trafficking GCase to the lysosome, yet gene-based p-values derived from the PD GWAS signal (via MAGMA, see Methods) do not pinpoint *SCARB2* as the candidate gene with the most significant association with PD in the region. When incorporating data from the WT and E326K GCase activity screens, however, *SCARB2* uniquely emerges as the relevant gene in the region (Fig. 2c), highlighting how functional data on a disease-relevant cellular phenotype can resolve causal gene ambiguity in GWAS loci. Of the 134 loci associated with PD in the latest GWAS study^18^, half contain at least one GCase activity regulator identified in the WT and/or E326K screens. For each of these regions (excluding the HLA locus), we report causal gene nominations informed by hit evidence from both screens, as well as current consensus from the literature (see Methods; Supplementary Data 4, Supplementary Figures 1-66).

To functionally validate a subset of our high-confidence screen hits, we generated individual knockout pools for six candidate genes (*RAB21*, *RAB3GAP1*, *SLC12A9*, *LSM12*, *UBE2G2*, and *WNK1*) (Fig. 3a,b; Extended Data Fig. 7a-g; Supplementary Figure 67). We prioritized genes that scored as high-confidence hits in the WT and/or E326K genome-wide screens (FDR <0.05 and ≥1.2-fold change in either direction) that reside in PD GWAS loci lacking a strong consensus causal gene. Using an imaging-based approach to measure endolysosomal GCase activity in each KO cell line, we demonstrated that loss of the candidate genes reproduced the effects on GCase activity observed in the CRISPR screens (Fig. 3c-e; Extended Data Fig. 7h-l). To determine whether these alterations in GCase activity translated to changes in GCase substrate levels, we quantified levels of the GCase substrates glucosylceramide and glucosylsphingosine in each KO cell line using mass spectrometry (Fig. 3f,g) and observed significant changes in glucosylceramide levels in the *LSM12, UBE2G2, WNK1* KO lines. Glucosylsphingosine levels were not significantly impacted in any of the KO cell lines, suggesting that larger changes in GCase activity may be required to modulate this substrate in cells. The candidate genes participate in diverse cellular processes, consistent with GCase activity being regulated by multiple, functionally distinct pathways. For example, LSM12 is an NAADP receptor required for two-pore channel activation and Ca^2+^ release from endolysosomes^27^, and *UBE2G2* encodes a ubiquitin conjugating E2 enzyme that plays a role in protein quality control at the endoplasmic reticulum^28^. Future mechanistic studies are warranted to define how each candidate gene influences GCase activity and to further support causal gene nominations. Taken together, heritability enrichment and locus-by-locus analyses of PD GWAS data and GCase activity screen hits suggest that GCase activity is a central node of PD common variant signal.

**Figure 3.**
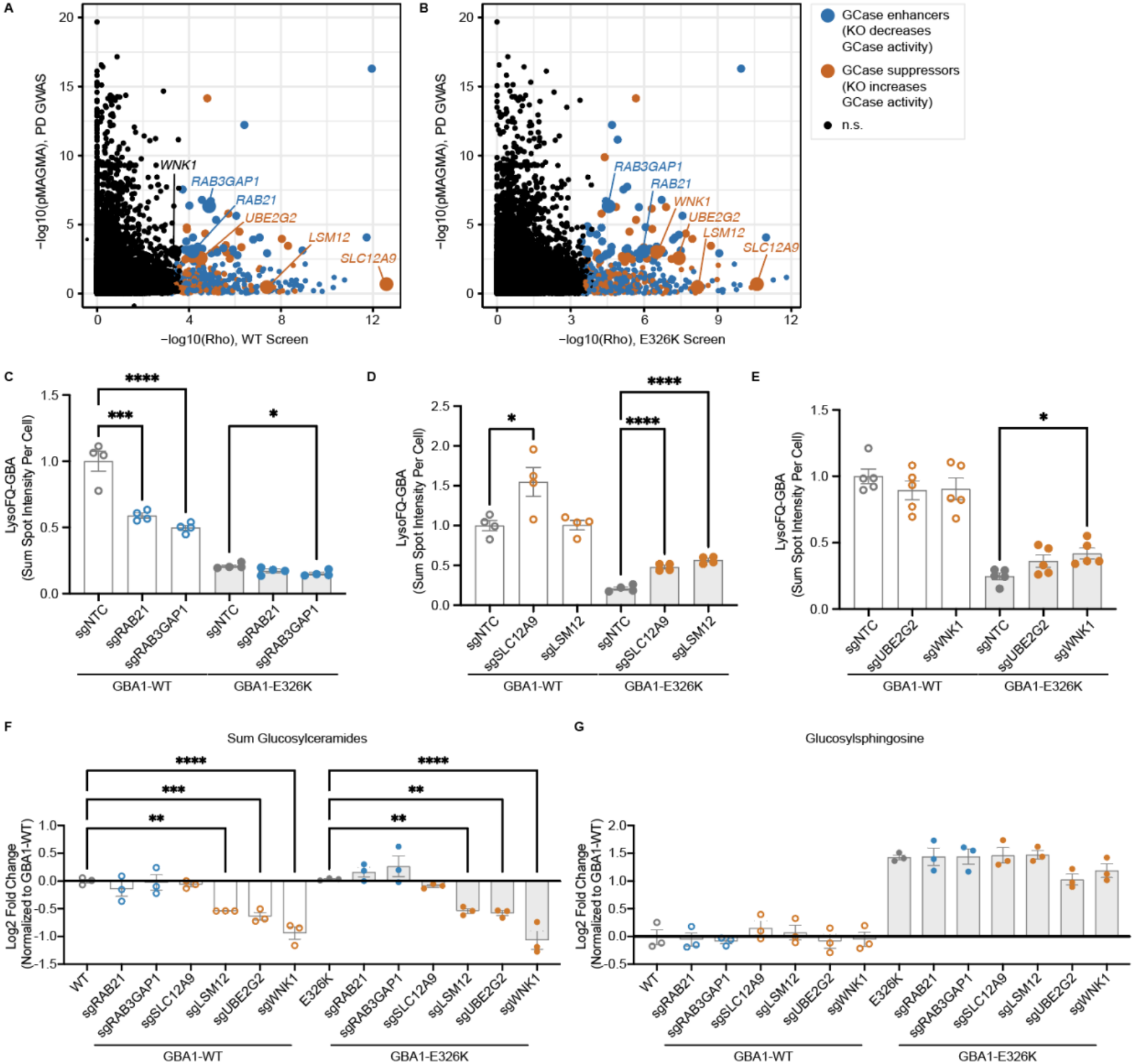
Genes at PD risk loci impact lysosomal GCase activity and glycosphingolipid levels. **(A,B)** Scatter plots depicting gene-based p-values from PD GWAS as generated by MAGMA vs. rho values from the WT (A) or E326K (B) CRISPR screen. Points are colored according to hit status from the respective screen (black = not a hit, blue = enhancer hit, orange = suppressor hit) and are sized in proportion to fold change in the screen. Highlighted genes are those selected for functional follow-up as they were hits in PD GWAS loci lacking a strong consensus causal gene. **(C-E)** Quantification of flow cytometry measurements of LysoFQ-GBA fluorescence. The sum of spot intensities of the LysoFQ-GBA signal was quantified per cell and normalized to the median within each experiment and to the average of the GBA1-WT controls across experiments. Data are shown as mean ± SEM; n = 4-5 independent experiments. Statistical significance was determined using one-way ANOVA followed by Dunnett’s multiple comparisons test. *p<.05, ***p≤0.001, ****p≤0.0001. **(F,G)** Log2 fold change (over GBA1-WT) of glucosylceramide **(F)** or glucosylsphingosine **(G)** levels in whole cell samples from A549 cells of the indicated genotype. Data are shown as mean ± SEM; n = 3 independent experiments. Statistical significance was determined using one-way ANOVA followed by Dunnett’s multiple comparisons test. **p<.01, ***p≤0.001, ****p≤0.0001.

We next sought to understand if rare genetic variation also implicates GCase activity in PD. We compared the burden of rare variants (maximum annotated minor allele frequency of 1% in any population) in GCase enhancer and suppressor genes between PD cases and controls. Within hits from our WT and E326K screens, we distinguished three groups of variants: synonymous variants (as negative controls), predicted loss-of-function (pLoF) variants, and a more general “predicted damaging” variant category, consisting of variants annotated to be pLoF and/or deleterious per the Sorting Intolerant From Tolerant (SIFT) tool^29^ and/or “probably damaging” from the Polymorphism Phenotyping v2 (PolyPhen2) tool^30^. Gene burden studies were meta-analyzed across 2 independent cohorts of PD case-control WGS data: European samples from the Accelerating Medicines Partnership – Parkinson’s Disease (AMP-PD) cohort (N_PD_ = 3,207 and N_controls_ = 4,023)^31^, and European samples (N_PD_ = 16,618 and N_controls_ = 3,868) from the Global Parkinson’s Genetics Program (GP2)(Fig. 4a). After verifying the absence of signal in synonymous variant groups, we observed that PD cases had an increased burden of predicted damaging variants in GCase enhancers shared across WT and E326K genotypes versus controls (Odds Ratio, OR = 1.11, p = 0.02)(Fig. 4b). A similar result was observed when restricting the analysis to sPD samples compared to controls without a *GBA1*, *LRRK2*, or *SNCA* pathogenic variant in the AMP-PD cohort (WT enhancers: OR = 1.21, p = 0.01; E326K enhancers: OR = 1.20, p = 0.01)(Supplementary Data 5). Together, these results indicate that PD cases carry a higher burden of variants predicted to reduce GCase activity, implicating reduced GCase activity as a driver of PD risk beyond *GBA1* pathogenic variants alone.

**Figure 4.**
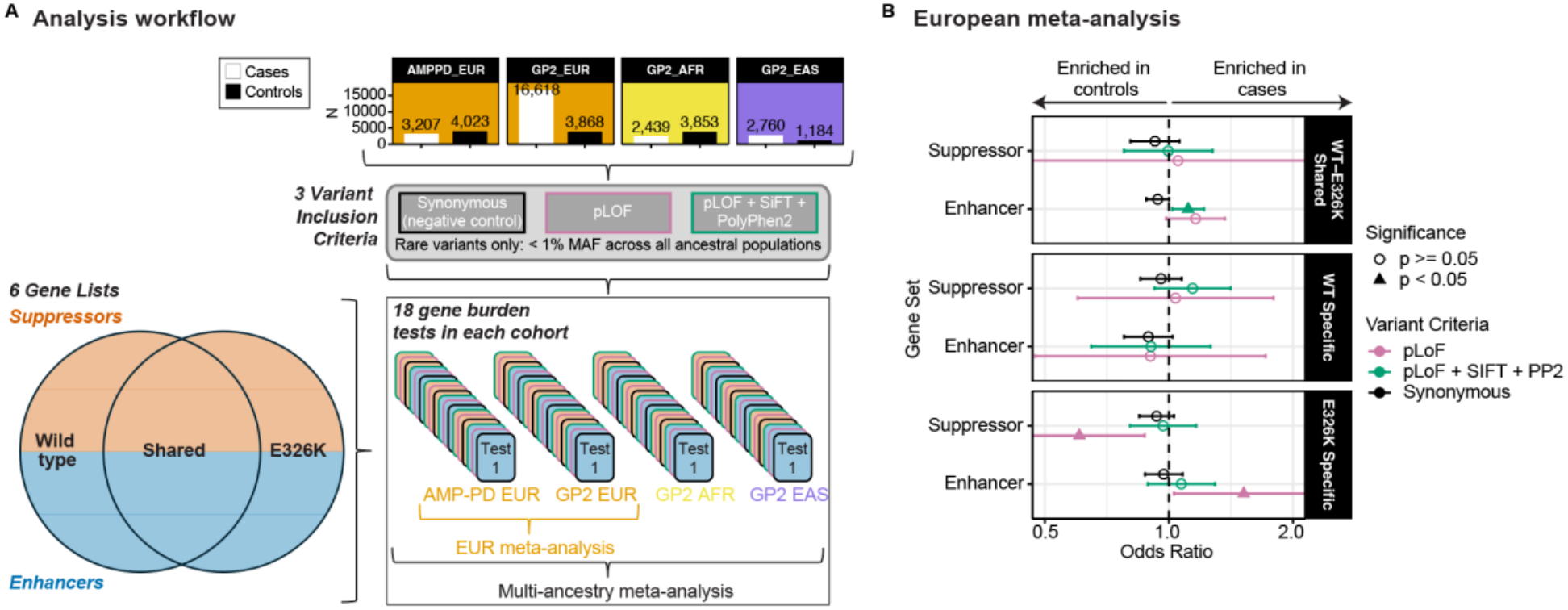
Burden of rare, damaging variants in GCase activity enhancers and suppressors confers bi-directional risk for Parkinson’s disease. **(A)** Analysis workflow. 4 different WGS cohorts of PD cases and controls from AMP-PD and GP2 across 3 different ancestries were analyzed. In each cohort, data were filtered to include rare variants (maximum annotated MAF across any ancestry of < 1%,) in 6 independent gene lists of screen hits shared across genotypes or specific to each genotype, considering enhancers and suppressors separately, and 3 different types of variants: synonymous (negative controls), pLoF, or pLoF and/or “damaging” per SIFT and/or “probably damaging” per PolyPhen2. 18 different gene burden tests were conducted from each combination of gene list and variant category within each cohort via RVTESTS (CMC Wald burden test, SKAT-O kernel), adjusted for sex and 10 genetic principal components. Per-cohort results were meta-analyzed using a random-effects model (REML) across the two European cohorts (EUR meta-analysis) and across all 4 cohorts (multi-ancestry meta-analysis). **(B)** Forest plot of odds ratios (points) and 95% confidence intervals (error bars) from the EUR meta-analysis, shown separately for the shared, WT-specific, and E326K-specific gene lists (black panels), and for suppressor and enhancer gene lists within each. Points are colored by variant inclusion criteria; shape indicates nominal significance (circle, p ≥ 0.05; triangle, p < 0.05). Dashed vertical line indicates no association (OR = 1).

We next examined rare variant burden in hits specific to the E326K background, allowing us to focus on genes whose influence on GCase activity is revealed only in a sensitized background of reduced enzyme activity. In this context, we observed an increased burden of pLoF variants in enhancers in PD cases relative to controls (OR = 1.52, p = 0.04) and a reduced burden of pLoF variants in suppressors (OR = 0.61, p = 0.007)(Fig. 4b). A similar result in E326K suppressors was observed when specifically examining GBA1-PD vs GBA1 controls in AMP-PD (OR = 0.44, p = 0.04) and in a multi-ancestry meta-analysis of the two European cohorts and the GP2 African and East Asian cohorts (OR = 0.68, p = 0.03) (Supplementary Data 5). These suppressor findings suggest that rare variants enhancing GCase activity offer a means to compensate for GCase activity deficits conferred by rare or more common *GBA1* variants, thereby escaping a PD diagnosis. Our findings may help explain the incomplete penetrance of *GBA1* pathogenic variants, providing some of the first direct genetic evidence that increasing GCase activity is protective against PD in a background of impaired GCase function.

Taken together, these results suggest a two-pronged genetic mechanism underlying both the incomplete penetrance of *GBA1* pathogenic variants in PD and the presence of GCase activity deficits in sporadic PD patients. One mechanism involves the accumulation of damaging variants in GCase enhancer genes across the genome, reducing GCase activity in addition to or in the absence of a *GBA1* pathogenic variant. The other involves the enrichment of damaging variants in GCase suppressor genes in controls relative to PD cases, providing the first direct genetic evidence that rare variants predicted to increase GCase activity are protective against PD. This finding supports the therapeutic strategy of GCase agonism or replacement in PD and strengthens the genetic rationale for *GBA1* as a therapeutic target, as targets with both risk and protective variants are predicted to progress further in the clinic^32^.

In conclusion, our genome-wide CRISPR screens identify numerous genes that regulate endolysosomal GCase activity and strengthen the case that genetic regulation of GCase activity contributes to PD risk. Regions defined by screen hits are enriched for PD GWAS heritability, with half of PD GWAS loci containing at least one regulator of GCase activity. Rare variants predicted to reduce GCase activity are enriched in PD cases, whereas those predicted to increase GCase activity are depleted in the setting of reduced GCase activity, providing the first, to our knowledge, direct genetic evidence that increased GCase activity is protective against PD. Together, these findings provide human genetic support for the therapeutic hypothesis that increasing GCase activity would be beneficial in PD. Further, this genetic framework can potentially be leveraged to help enable the development of therapies that restore GCase activity, from identifying new ways to boost GCase activity to guiding patient selection or stratification. For example, our findings could be applied in burden-based genetic analyses to identify a subset of sporadic PD patients with a signature of low GCase activity who might benefit from therapies aimed at restoring it. Beyond GCase and PD, our approach of integrating common variant GWAS, rare variant case-control genetics, and CRISPR screening of a disease-relevant cellular phenotype provides a general framework for dissecting how genetic variation shapes disease risk that can ultimately enable therapeutic development across complex diseases.

## Methods

### Cell culture & GBA1-E326K cell line generation

A549 cells were acquired from American Type Culture Collection (CCL-185). Cells were cultured in complete medium consisting of high-glucose Dulbecco’s Modified Eagle Medium containing 4.5 g/L glucose and L-glutamine (Gibco) supplemented with 10% (vol/vol) FBS (Avantor® Seradigm, Premium Grade Fetal Bovine Serum (VWR)) and 10 U/ml penicillin and 10 μg/ml streptomycin (Gibco). Cells were cultured in a humidified incubator at 37 °C with 5% CO2. A549 GBA1-E326K knock-in cells were generated and validated as described previously^23^.

### Generation of cells stably expressing Cas9

To generate Cas9-expressing cells, A549 WT and A549 GBA1-E326K cells were transduced with pLenti-EF1a-Cas9-Blast in complete medium containing 8 µg/mL polybrene. Cas9-expressing cells were selected in 8 µg/mL blasticidin HCl for 2 weeks.

### Generation of pooled knockout cell lines using CRISPR-Cas9

CRISPR guide sequences were cloned into pLentiGuide-Puro plasmids (GenScript). A list of CRISPR guide sequences can be found in **Supplementary Data 6**. Cas9-expressing A549 WT or GBA1-E326K cells were transduced with lentivirus containing pLentiGuide-Puro in media containing 8 µg/mL polybrene. Cells were grown for 48 hours prior to selection in 0.5 µg/mL puromycin for 5-7 days. Successful knock-out was confirmed using genomic DNA sequencing, and loss of protein was ascertained via western blotting.

### Western blotting

Cells were washed 2X with PBS pH 7.4 (Gibco) and scraped off plates in 3% SDS in water. Cells were collected into microcentrifuge tubes and incubated at 65 °C for 10 minutes prior to sonication at 20% amplitude for 10 seconds. Sample protein concentrations were measured using Pierce™ BCA Protein Assay Kits (Thermo Scientific). Total protein concentrations were normalized across samples in 4x Laemmli Sample Buffer (Bio-Rad) containing beta mercaptoethanol. Normalized samples were incubated at 95 °C for 5 minutes and loaded into 4 – 20% tris glycine precast protein gels (Bio-Rad) in running buffer containing 25 mM Tris, 192 mM glycine, and 0.1% SDS at pH 8.3 (Bio-Rad). Proteins were transferred onto 0.2 µm nitrocellulose membranes in Trans-Blot Turbo Transfer Buffer (Bio-Rad) using the TransBlot® Turbo™ Transfer System (Bio-Rad).

Membranes were blocked in 5% non-fat milk in TBS in 0.1% Tween-20 (TBST) for 30 minutes at room temperature and were washed 3X in 0.1% TBST. Membranes were incubated with primary antibodies in 1% BSA in 0.1% TBST either overnight at 4 °C or for 2 hours at room temperature. Membranes were washed 3X in 0.1% TBST prior to incubation in secondary antibodies diluted in 5% non-fat milk in 0.1% TBST for 30 minutes – 1 hour at room temperature, followed by 3X washes in 0.1% TBST. Membranes were imaged on a Li-Cor Odyssey CLx instrument (LI-COR Biotechnology).

Antibodies used are as follows: mouse anti-beta actin (Sigma Aldrich, A2228; 1/2,000 dilution); mouse anti-GAPDH (Sigma Aldrich, MAB374; 1/10,000 dilution); rabbit anti-alpha tubulin (Proteintech, 11224-1-AP; 1/2,000 dilution); rabbit anti-RAB21 (Proteintech, 31303-1-AP; 1/1,000 dilution); rabbit anti-RAB3GAP1 (Proteintech, 21663-1-AP; 1/1,000 dilution); mouse anti-LSM12 (Proteintech, 67029-1-Ig; 1/1,000 dilution); rabbit anti-UBE2G2 (Abcam, AB174296; 1/1,000 dilution); rabbit anti-WNK1 (Proteintech, 28357-1-AP; 1/2,000 dilution); IRDye 800CW Goat anti-Rabbit (Li-Cor, 925-32211; 1/10,000 dilution); Alexa Fluor 680 goat anti-mouse IgG (H+L) (Invitrogen, A21058; 1/20,000 dilution).

### Genomic DNA sequencing and indel analysis

Wild-type cells, GBA1-WT sgSLC12A9 and GBA1-E326K sgSLC12A9 pooled knockout cells were harvested by scraping, washed twice with cold PBS, and pelleted by centrifugation at 500x g for 5 minutes. Genomic DNA was extracted from cell pellets using the DNeasy Blood & Tissue Kit (Qiagen, 69504) according to the manufacturer’s instructions.

PCR amplification was performed using the forward primer TCGGAATCTATGCCACAGCG and reverse primer TCCCAGGGTGCCAATGAACT with Platinum™ SuperFi II PCR Master Mix (Invitrogen, 12368010) on a Bio-Rad C1000 Touch Thermal Cycler. Cycling conditions were as follows: initial denaturation at 98 °C for 30 s; 27 cycles of 98 °C for 10 s, 71 °C for 10 s, and 72 °C for 15 s; and a final extension at 72 °C for 5 min.

Amplicons were subjected to Sanger sequencing at ELIM Biopharm. Indel frequencies in the pooled knockout cells were estimated from Sanger sequencing reads using previously described methods³¹.

### Flow cytometry analysis of GCase activity

A549 GBA1-WT and GBA1-E326K cells were seeded in 6-well plates (100K cells per well) and grown overnight. The next day, cells were treated with 2.5 µM of LysoFQ-GBA^17^ at 37 °C for 2 hours. Cells were washed in PBS, lifted with 0.05% trypsin-EDTA, and transferred to FACS tubes. Cells were then washed 2X in PBS and resuspended in PBS containing 3% FBS and 1% BSA. Cellular LysoFQ-GBA fluorescence was measured using the FITC channel on a BD FACSCanto II instrument equipped with a 488 nm laser and 530/30 filter set. At least 10,000 events were recorded per sample. FlowJo (BD Biosciences) was used to generate histograms.

### Fluorescence microscopy analysis of GCase activity

For all fluorescence microscopy experiments, cells were seeded in collagen-coated PhenoPlate™ 96-well microplates (Revvity, cat#6055700) or Poly-D-lysine-coated 96-well Corning plates (354640). Briefly, A549 GBA1-WT and GBA1-E326K cells were seeded and grown for 72 hours. Cells were treated with 5 µM of LysoFQ-GBA^17^ and NucBlue™ Live ReadyProbes™ Reagent (Hoechst 33342) (R37605) at 37 °C for 1 hour. Cells were washed 3X in PBS and imaged in complete medium.

Cells were imaged on an Opera Phenix Plus High-Content Imaging System (Revvity). Acquisition of LysoFQ-GBA (ex:488 nm, em:500–550 nm) and NucBlue (Hoechst 33342) (ex:375 nm, em:435–480 nm) was performed with a 40X water immersion objective. For each field, Z-stacks of 1 µm thickness were acquired.

Harmony High-Content Image Analysis Software (Revvity) was used for image analysis and to generate representative images. First, raw images from each field were subjected to advanced flatfield correction and maximum intensity Z-stacks were generated. LysoFQ-GBA positive spots were identified using Harmony Spot Analysis, which was then used to quantify the “corrected spot intensity.” The sum of corrected spot intensities across each field of view were normalized to the total number of nuclei per field to account for differences in cell number. The sum corrected spot intensities per nuclei were normalized to the median within each experiment and to the average of the WT controls across experiments and reported as “LysoFQ-GBA per cell (Sum Spot Intensity per cell).

### Preparation of cell extracts for LC-MS/MS

A549 cells were seeded into standard 6-well cell culture plates at a density of 90K cells/well. Cells were harvested by aspirating medium then briefly washed with 1 mL of ice-cold 0.9% saline solution. Cells were extracted by scraping directly into 400 µL ice-cold extraction buffer containing internal standards. Extraction buffer consisted of 9:1 v/v LCMS grade MeOH/Ultrapure Water containing 2 µL internal standards per sample (ie: 2 µL I.S./400 µL). Extracts were transferred into 1.5 mL Eppendorf tubes and shaken at 2000 rpm for 20 minutes followed by centrifugation at 21K x g at 4 °C for 5 minutes. Cleared supernatant was transferred to LCMS glass vials, dried under N2 gas, and then stored at –80 °C until analysis.

### Lipidomics Analysis

For glycosphingolipid analysis, dried extracts were prepared as described previously^33^. Briefly, dried samples were reconstituted in acetonitrile:isopropanol:water (92.5:5:2.5, v/v/v) fortified with 5 mM ammonium formate and 0.5% formic acid for LC-MS analysis. Lipid and glycosphingolipid analyses were conducted using liquid chromatography (Agilent Infinity II 1290) coupled with electrospray mass spectrometry (QTRAP 6500+). Glycosphingolipids were analyzed in positive mode on a HALO HILIC column (150 × 3.0 mm, 2.0 μm, Advanced Materials Technology) at 45 °C, with an 8.5-minute gradient at 0.48 mL/min, also as previously described^34^. Quantification and peak integration were performed using MultiQuant 3.3 (ABSciex) with a minimum signal-to-noise (S/N) ratio of >5 and points across baseline >8. Analyte abundances were calculated as area ratios of endogenous lipids to class level stable isotope standards and exported for statistical analysis.

### Genome-wide CRISPR-Cas9 screen

#### Lentivirus production

Genome-wide CRISPR-Cas9 screens were performed using the Brunello Human CRISPR Knockout Pooled Library^19^. The library contains 76,441 sgRNAs targeting 19,114 genes (∼4 guides per gene) and 1000 non-targeting controls and is divided into 7 sublibraries. Each sublibrary was packaged separately into lentiviral particles using 3rd generation packaging vectors (pLP1, pLP2, and VSV-G). HEK293T/17 cells were seeded into 15-cm tissue culture plates at ∼10^6^ cells per plate. The next day, cells were co-transfected with 8 µg Brunello sublibrary plasmid and 8 µg lentiviral packaging vectors using TransIT®-Lenti Transfection Reagent (Mirus, MIR 6600) according to the manufacturer’s instructions. 48 hours later, lentiviral pooled libraries were harvested, filtered through 0.45 µm membranes, aliquoted, and stored at −80 °C.

#### Transduction

A549 GBA1-WT and GBA1-E326K Cas9-expressing cells were seeded into 15-cm plates at a density of 7 x 10^6^ cells per plate. Cells were transduced one sublibrary at a time in 8 µg/mL polybrene, with approximately 20-50% of cells infected per transduction. After ∼72 hours of expansion, cells were selected in 0.75 µg/mL puromycin to eliminate uninfected cells from the population. Cells were grown at 1000X coverage (i.e., ∼1000 cells per sgRNA) for 7-10 days prior to storage in liquid nitrogen.

#### Fluorescence-activated cell sorting (FACS)

For each sublibrary screen replicate, sgRNA-expressing cells were thawed and expanded in 15-cm plates for ∼5 days. Cells were treated with 2.5 µM LysoFQ-GBA for 2 hours at 37 °C. Cells were dissociated in 0.25% Trypsin-EDTA and washed 2X with PBS prior to resuspension in FACS buffer (HBSS supplemented with 1% BSA, 3 mM EDTA, and 20 mM HEPES). Cells were sorted on a Sony MA900 with the 488 nm laser line and FP1 channel (525/50) with the following settings: 100 µM sorting chip (Sony Biotechnology, LE-C3210); Targeted mode; Purity sort mode. Each sort was performed at ∼500X (i.e., we collected 500 cells per sgRNA). The brightest 25% and dimmest 25% LysoFQ-GBA positive cells were collected in medium containing DMEM supplemented with 10% FBS. Cells were pelleted by centrifugation at 1000x g for 10 minutes at 4 °C and stored at −80 °C.

### NGS preparation and sequencing

#### DNA Extraction

Genomic DNA was extracted from two sets of samples: FACS-sorted cells and unsorted cells. DNA from 2–5 × 10^6^ FACS-sorted cells per sample was isolated using the QIAamp DNA Blood Mini Kit (Qiagen, 51104) and eluted in 0.3 mL of elution buffer. DNA from 2–4.5 × 10^7^ unsorted cells per sample was isolated using the QIAamp DNA Blood Maxi Kit (Qiagen, 51194) and eluted in 1.6 mL of elution buffer. All extractions were performed according to the manufacturer’s instructions. DNA quality was assessed using the Agilent Genomic DNA ScreenTape assay (Agilent Technologies, 5067-5365).

#### Library Preparation

Amplicon libraries were generated using a two-step PCR workflow with NEBNext Ultra II Q5 Master Mix (New England Biolabs, M0544X). Gene-specific primers were designed with Illumina Nextera XT adapter overhang sequences. Each library utilized a single P7 primer paired with a pool of eight staggered P5 primers to increase sequencing read diversity. Adapter sequences were incorporated during the first round of PCR (PCR1), and Nextera index sequences were added during the second round of PCR (indexing PCR).

The entire volume of extracted gDNA from each sample was distributed across multiple PCR1 reactions using approximately 2.5 µg of input DNA per reaction for FACS-sorted samples and 5 µg per reaction for unsorted samples. PCR1 cycling conditions were as follows: initial denaturation at 98 °C for 30 s; 19-23 cycles of 98 °C for 10 s, 63 °C for 20 s, and 72 °C for 15 s; and a final extension at 72 °C for 2 min. Following amplification, PCR1 products from each sample were pooled into a single tube, then purified and concentrated using 0.8 × NucleoMag beads (Takara Bio USA, Inc., 744970). Approximately 500 ng of purified PCR1 product was used as input for a single indexing PCR reaction per sample, which was performed for eight amplification cycles. Indexed libraries were purified using 0.8 × NucleoMag beads following the second PCR.

#### Next-Generation Sequencing

Data were generated across multiple sequencing batches. Within each batch, libraries were pooled at equimolar concentrations prior to sequencing. Depending on the number of libraries in each batch, pooled libraries were sequenced either on an Illumina MiSeq platform using a single-end 150-cycle run or on a single 10B lane of an Illumina NovaSeq X instrument. MiSeq sequencing was performed in-house, whereas NovaSeq X sequencing was performed by SeqMatic (Fremont, CA).

### Batch retest CRISPR-Cas9 screens

#### Lentivirus production and transduction

Our custom “GCase regulators library” contains 7,372 guides, with 6,872 guides targeting 1,149 genes (∼6 guides per gene) and 500 negative control sgRNAs. Guide sequences were selected from the Brunello^19^ and Gattinara^35^ libraries. The library was synthesized by GenScript. GCase regulators library (GR library) lentivirus production was performed as described above (see Genome-wide CRISPR-Cas9 screen). For the transductions, A549 GBA1-WT and GBA1-E326K Cas9-expressing cells were seeded into 15-cm plates at a density of 7 x 10^6^ cells per plate. Cells were transduced with GR library in 8 µg/mL polybrene, with approximately 30% of cells infected per transduction. After ∼72 hours of expansion, cells were selected in 0.75 µg/mL puromycin to eliminate uninfected cells from the population. Cells were grown at 2000X coverage (i.e., ∼2000 cells per sgRNA) for 10 days prior to storage in liquid nitrogen.

#### Fluorescence-activated cell sorting (FACS) – LysoFQ-GBA Screens

Each screen replicate was sorted as described above (see *Genome-wide CRISPR-Cas9 screen*) with the following modification: each sort was performed at 1000X (i.e., we collected 1000 cells per sgRNA).

#### Fluorescence-activated cell sorting (FACS) – LysoView Screens

For each screen replicate, GBA1-WT sgRNA-expressing cells were thawed and expanded in 15-cm plates for 6 days. Cells were treated with LysoView™ 633 (Biotium, 70058) for 1 hour at 37 °C (1/1000 dilution). Cells were dissociated in 0.25% Trypsin-EDTA and washed 2X with PBS prior to resuspension in FACS buffer (HBSS supplemented with 1% BSA, 3 mM EDTA, and 20 mM HEPES).

Cells were sorted on a Sony MA900 with the 638 nm laser line and FP10 channel (665/30) with the following settings: 100 µM sorting chip (Sony Biotechnology, cat# LE-C3210); Standard mode; Purity sort mode. Each sort was performed at ∼1000X (i.e., we collected 1000 cells per sgRNA). The brightest 25% and dimmest 25% LysoView 633-positive cells were collected in medium containing DMEM supplemented with 10% FBS. Cells were pelleted by centrifugation at 1000x g for 10 minutes at 4 °C and stored at −80 °C.

#### NGS preparation and sequencing

DNA extractions, library preparation, and NGS was performed as described above (see *Genome-wide CRISPR-Cas9 screen)*.

### Statistical analysis of CRISPR screens

#### Guide counting, normalization, and differential abundance analysis

Raw sequencing reads were processed using `guide-counter` (v0.1.3, https://github.com/fulcrumgenomics/guide-counter). For each sample, the read offset corresponding to the start of the guide sequence was determined empirically from an initial sample of 100,000 reads (minimum offset fraction of 0.01), accommodating the variable (0–8 bp) cloning offset upstream of the U6 promoter; guide start positions were predominantly detected between bp 35–43. Guide sequences were matched to the Brunello sgRNA library annotation (76,441 guides targeting 19,114 genes, plus 1,000 non-targeting control guides, `-C Non_Targeting_Control`), yielding raw guide-level counts and summary QC statistics for each sample. For each sublibrary, a `DGEList` object (edgeR^36^) was constructed from the counts of all samples belonging to that sublibrary and normalized for library size using the trimmed mean of M-values (TMM) method. Differential abundance of individual guides between high and low LysoFQ-GBA sorted populations was modeled separately for each sublibrary and genotype using voom/limma (limma^37^, v3.62.2). A design matrix (∼0 + group) was constructed with sort group (unsorted, low, or high) as the model term, and correlated guide-level measurements arising from the same starting replicate population were modeled as a blocking factor (voomLmFit, block = replicate). Lowly expressed guides were removed from each sublibrary prior to model fitting (edgeR::filterByExpr). Moderated t-statistics and p-values for the high-vs-low contrast were obtained by empirical Bayes shrinkage with robust estimation of the prior variance (limma::eBayes, robust = TRUE).

#### Gene-level hit calling

For both the WT and E326K screens, gene-level statistics were derived from guide-level contrasts using a robust rank aggregation (RRA) approach implemented in gCrisprTools (v2.12.0; `ct.generateResults`, using the `RobustRankAggreg` package internally), for the high-vs-low contrast. An RRA α cutoff of 0.1 was used to define contributing guides, with 10,000 permutations to estimate the null distribution, and “combined” (bidirectional) scoring to detect both enrichment and depletion. This yields, for each gene, separate enrichment and depletion p-values, rho scores, with smaller values reflecting stronger, more consistent depletion or enrichment across a gene’s guides, and a median guide-level log2 fold change. A screen-wide FDR was calculated by pooling raw enrichment and depletion p-values across all sublibraries and applying Benjamini-Hochberg correction once across the full gene set, separately for the enrichment and depletion directions. The smaller of the two adjusted p-values was retained as the gene-level FDR. Because RRA p-values are estimated from 10,000 permutations, the smallest non-zero p-value is 1E-4; genes for which no permutation was as extreme (p = 0) were assigned p = 1E-5 for reporting. FDR values were calculated from the unfloored p-values. Genes were classified as GCase enhancer hits (knockout decreases GCase activity; logFC < 0) or suppressor hits (knockout increases GCase activity; logFC > 0) at a screen-wide FDR < 0.05 and an absolute log2 fold change greater than log2(1.2) (i.e., a > 1.2-fold change in either direction).

#### Analysis of batch retest and LysoView screens

Guide counting, count normalization, differential abundance modeling, and gene-level hit calling for the batch retest and LysoView screens were performed using the same statistical framework described above. Primary screen hits were cross-referenced against the batch retest screen to flag high-confidence regulators. A hit was labeled a high-confidence hit if the sign of its log2 fold change was consistent between the primary and batch retest screens and its nominal (unadjusted) batch retest p-value was < 0.05.

### A549 Gene Expression

Gene-level RNA-seq expression (log2 TPM) for the A549 cell line was obtained from the DepMap portal (ACH-000681; https://depmap.org/portal/cell_line/ACH-000681).

### Gene ontology analysis

Gene Ontology (GO) enrichment analysis was performed on suppressor and enhancer (excluding *GBA1*) hits from each genotype. Suppressor and enhancer gene lists were each further partitioned by overlap between genotypes into three categories — shared (significant in both WT and E326K), WT-only, and E326K-only — yielding six gene lists in total. Enrichment for GO Biological Process, Cellular Component, and Molecular Function terms was tested for all six gene lists simultaneously using clusterProfiler^38^, with all genes tested in the primary screen used as the statistical background (universe), gene sets restricted to 10–500 genes, and Benjamini-Hochberg correction for multiple testing. To reduce redundancy among enriched terms, significant terms (adjusted p < 0.05) in any of the six gene lists were pooled within each ontology, and pairwise semantic similarity between all pooled terms was calculated using GOSemSim^39^. Beginning with the most significant term, redundant terms with semantic similarity ≥ 0.7 to an already-selected representative term were iteratively removed.

### Heritability enrichment

To understand the relationship between our identified GCase activity screen hits and PD GWAS signal, we applied stratified LD score regression (LDSC) which partitions heritability based on GWAS summary statistics. We utilized the most recent PD GWAS of European ancestry from the Global Parkinson’s Genetics Program (GP2)^18^, specifically results derived from both biobank and case-control studies, across all European sub-ancestries (“GP2_ALL_EUR_ALL_DATASET_HG38_12162024.txt.gz”). We tested several groups of regions defined from screen hit genes, including all hits (pooling together GCase enhancer and suppressor hits), and then GCase enhancer and suppressor hits separately, derived from both the WT and E326K genotypes. When implementing LDSC (https://github.com/bulik/ldsc), regions were defined from these gene lists by imposing a window size of 100Kb, as previously demonstrated^40^. LDSC reference data was obtained from Zenodo (https://zenodo.org/records/10515792), and heritability enrichment estimates were obtained conditional on baseline model v2.2. To give further context to our PD (diagnosis) GWAS results, we repeated this heritability enrichment analysis using GWAS summary stats from related traits, including PD age of onset^41^, PD diagnosis in GBA1 carriers^7^, and PD age of onset in GBA1 carriers^7^, as well as a list of 104 traits across the phenotypic spectrum, also available via Zenodo (https://zenodo.org/records/10515792).

### PD GWAS locus analysis

We sought to understand how our GCase activity screen hits could inform inference of causal genes in PD GWAS loci. We first derived gene-based p-values from the GP2 PD European GWAS using the Multi-marker Analysis of GenoMic Annotation (MAGMA) tool^42^ as implemented via the map_snps_to_genes() function in the MAGMA.Celltyping R package^43^ using the default parameters. Next, we defined coordinates for PD GWAS loci by using a list of 157 genome-wide significant SNPs from the GP2 PD European GWAS (defining 157 independent signals, and 134 loci) and applying a 1MB buffer upstream and downstream of every SNP. We quantified which regions contained a hit from the WT and/or E326K-based GCase activity screen. Within each region containing at least one screen hit, we tabulated the top ranking gene(s) as reported by the “Evidence Per Gene” section from the GP2 PD GWAS locus browser (https://pdgenetics.shinyapps.io/GP2Browser/) tool, using the default weights. We also compared for each gene in the region the PD p-value (as represented by the MAGMA gene-based p-value) to the rho statistic from the screen.

### Rare variant gene burden analysis

We leveraged publicly available whole genome sequencing (WGS) cohorts of PD cases and controls to understand if PD cases harbored differential burden of rare, predicted damaging variants in GCase suppressors or enhancers as identified in our WT and E326K screens. To perform these analyses in the Accelerating Medicines Partnership – Parkinson’s Disease (AMP-PD) cohort^31^, we utilized the v4 release (“2023_v4release_1027”). Both diagnosis status and major PD gene variant status was available on 10,475 subjects. After limiting to subjects with a diagnosis of either PD, Dementia with Lewy bodies (DLB), or no diagnosed PD or other neurological disorders, the number of subjects was 10,197. Subjects were classified by their combination of disease status (PD, DLB, or control) and pathogenic variant status (*GBA1* variant and/or *LRRK2* variant and/or *SNCA* variant, or none of these variants). Of this group, 10,140 samples had available WGS data, and 9,854 were predicted to be of European (EUR) ancestry, as previously described^33^, and retained for downstream analysis. Variant classification for these WGS data was performed via Variant Effect Predictor (VEP), as previously described^31^ (https://amp-pdrd.org/vep-fields). For gene burden analyses (further described below), several different comparisons were made, including all PD subjects (N = 3,207) vs all controls (N = 4,023), sporadic PD (PD subjects without a *GBA1*/*LRRK2*/*SNCA* variant; N = 2,387) vs controls without a GBA1/LRRK2/SNCA variant (N = 3,246), and GBA1-PD (N = 335) vs controls with a GBA1 variant (N = 372).

To perform these analyses in the Global Parkinson’s Genetics Program (GP2) cohorts, we utilized release 12. After restricting to subjects with available clinical data, classified as PD or controls, removing subjects also in the AMP-PD cohort (to avoid sample overlap when meta-analyzing results, see below), retaining subjects with available WGS data, and 1 subject in pairs of related samples, 41,919 subjects remained. GP2 samples were already assigned to major ancestral groups, and we restricted analyses to those ancestries with an appreciable (PD + control count > 3,000) sample size. These included EUR ancestry samples (N_PD_ = 16,618 and N_controls_ = 3,868), African (AFR) ancestry samples (N_PD_ = 2,439 and N_controls_ = 3,853), and East Asian (EAS) ancestry samples (N_PD_ = 2,760 and N_controls_ = 1,184). Within each cohort, we annotated variants using VEP (v116.0) to obtain annotations comparable to those available for the AMP-PD cohort.

To perform gene burden analyses, we started from the full sets of significant hits in the WT and E326K GCase activity screens and narrowed them by effect size to define five gene lists: A) WT hit genes with |logFC|> 1.5, B) E326K hit genes with |logFC|> 1.5, C) hits shared between WT and E326K from the previous two lists, D) WT-specific hit genes (defined as genes that were WT hits with |logFC|> 1 and non-significant in the E326K screen with |logFC|< 0.5), and E) E326K-specific hit genes (defined as genes that were E326K hits with |logFC|> 1 and non-significant in the WT screen with |logFC|< 0.5). In each of these lists of genes, we separately evaluated GCase enhancer and suppressor hits. Within each of these gene groups, we performed burden studies of 3 different groups of variants: A) VEP-annotated synonymous variants (to serve as negative controls) B) predicted loss-of-function (pLoF) variants: defined as those with VEP-annotated consequences of “transcript_ablation”, “splice_acceptor_variant”, “splice_donor_variant”, “stop_gained”, or “frameshift_variant”, C) variants annotated to pLoF as in B) or “deleterious” per the Sorting Intolerant from Variant (SIFT) tool^29^ or “probably damaging” from the Polymorphism Phenotyping v2 (PolyPhen2) tool^30^. The purpose of the latter group was to examine high-confidence deleterious variants but allow for greater observed variant counts than achieved with the (more) stringent pLoF definition alone^44^. Variants were also restricted to those with a maximum annotated minor allele frequency (MAF) across any ancestry of < 1%, determined via the VEP-annotated “MAX_AF” field.

For each combination of gene list and qualifying variant criteria, we restricted available WGS data from the AMP-PD or GP2-defined groups of interest and implement burden testing via RVTESTS version 20190205^45^. All models utilized the CMC Wald burden testing approach (--burden cmcWald argument) and the SKAT-O kernel (--kernel skato) and were adjusted for sex and the first 10 principal components. Principal components were estimated using plink2^46^ after linkage disequilibrium pruning (--indep-pairwise 50 5 0.2) and filtering to variants with a MAF > 5%.

Finally, we conducted meta-analyses utilizing the derived AMP-PD European cohort (all PD vs. all controls comparison) and the three GP2 cohorts (EUR, AFR, EAS) using a random-effects model with restricted maximum likelihood (REML) estimation as implemented in the metafor R package (https://www.jstatsoft.org/article/view/v036i03). We conducted a European meta-analysis (AMP-PD EUR + GP2 EUR) and a multi-ancestry meta-analysis (AMP-PD EUR + GP2 EUR + GP2 AFR + GP2 EAS).

## Data Availability

Raw data for the genome-wide CRISPR screens, batch retest screens, and LysoView screens is available at GEO via GSE338844. AMP-PD and GP2 WGS data is available via the AMP-PD data use agreement (https://amp-pdrd.org/register-for-amp-pd). GP2 European GWAS summary statistics are available via the Neurodegenerative Disease Knowledge Platform (https://ndkp.hugeamp.org/research.html?pageid=a2f_downloads_280). LDSC resource files and GWAS summary statistics for 104 traits are available via Zenodo (https://zenodo.org/records/10515792).

## Code Availability

Analysis code will be made available in Zenodo upon publication.

## Acknowledgements

We thank Gilbert Di Paolo, Joseph Lewcock, and Cornelis Blauwendraat for helpful feedback. The AMP® PDRD program is a public-private partnership managed by the Foundation for the National Institutes of Health and funded by the National Institute of Neurological Disorders and Stroke (NINDS) in partnership with the Food and Drug Administration (FDA), National Institute on Aging (NIA), AbbVie Inc.; Aligning Science Across Parkinson’s (ASAP) initiative; C2N Diagnostics, LLC; CurePSP; GlaxoSmithKline plc (GSK); Denali Therapeutics Inc.; Laboratory Corporation of America Holdings (Labcorp); The Michael J. Fox Foundation for Parkinson’s Research (MJFF); Sanofi US Services Inc.; and Verily Life Sciences LLC.

Data used in the preparation of this article were obtained from Global Parkinson’s Genetics Program (GP2). GP2 is funded by the Aligning Science Against Parkinson’s (ASAP) Initiative and implemented by The Michael J. Fox Foundation for Parkinson’s Research (www.gp2.org). For a complete list of GP2 members see www.gp2.org.

## Author Contributions

M.A.R., S.V.A., N.M.P, and T.S. contributed to the conception, design, acquisition, analysis, data interpretation of this work and contributed to manuscript writing. M.T.M. and L.S. contributed to the conception, design, acquisition, analysis and data interpretation of this work.

C.H., B.L., J.G., S.S.D., W.Y., and M.Y.C. contributed to the acquisition, analysis, and data interpretation of this work. O.B.D., J.H.S., and D.E.L. contributed to the conception and design of the work. A.G.H. contributed to the conception, design, interpretation of data, and manuscript writing.

---

**Extended Data Figure 1.**
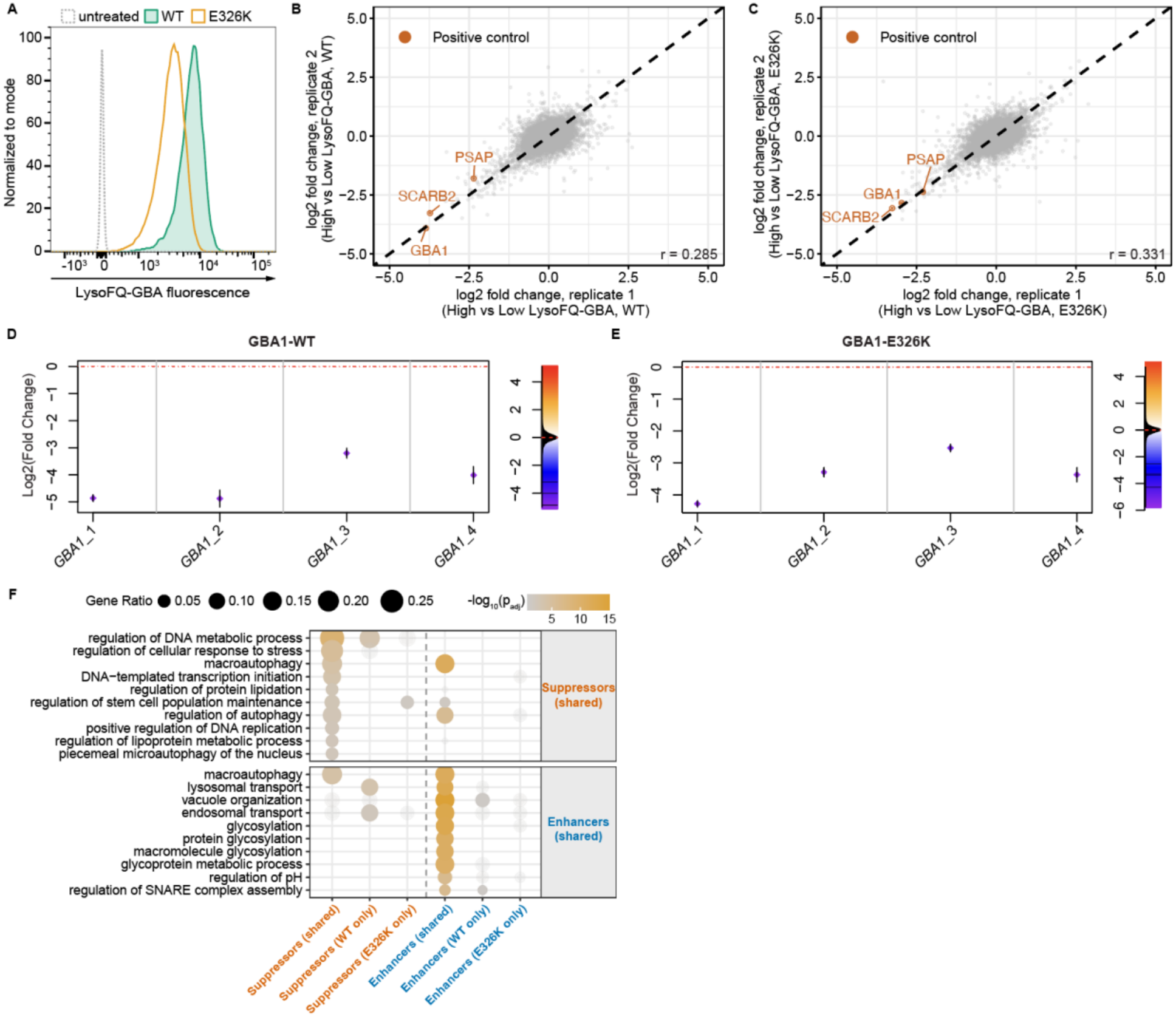
CRISPR screen quality control, reproducibility, and pathway enrichment analysis for hits shared across genotypes. **(A)** Representative flow cytometry histogram of LysoFQ-GBA fluorescence in untreated (dotted line) and GBA1-WT (teal) or GBA1-E326K (orange) cells. **(B,C)** Scatter plots comparing log2 fold changes (LysoFQ-GBA^High^ versus LysoFQ-GBA^Low^ populations) between two biological replicates of the genome-wide CRISPR screen in GBA1-WT **(B)** and GBA1-E326K **(C)** cells. Each point represents a single gene; positive control genes (*GBA1*, *SCARB2*, and *PSAP*) are highlighted in orange. r, Spearman’s correlation coefficient. **(D,E)** Log2 fold changes (LysoFQ-GBA^High^ versus LysoFQ-GBA^Low^ populations) for individual *GBA1*-targeting sgRNAs across replicates in the GBA1-WT **(D)** and GBA1-E326K **(E)** screens. Error bars represent guide-level point estimate ± standard error. Plots were generated with the ct.ViewGuides function (gCrisprTools R package). **(F)** Gene Ontology (biological process) enrichment analysis of GCase suppressor and enhancer hits (excluding *GBA1*), stratified by whether they were shared between WT and E326K screens or specific to one genotype. Dot size reflects the gene ratio (proportion of genes in the pathway represented among hits) and color reflects the −log10(adjusted P value) of the enrichment.

**Extended Data Figure 2.**
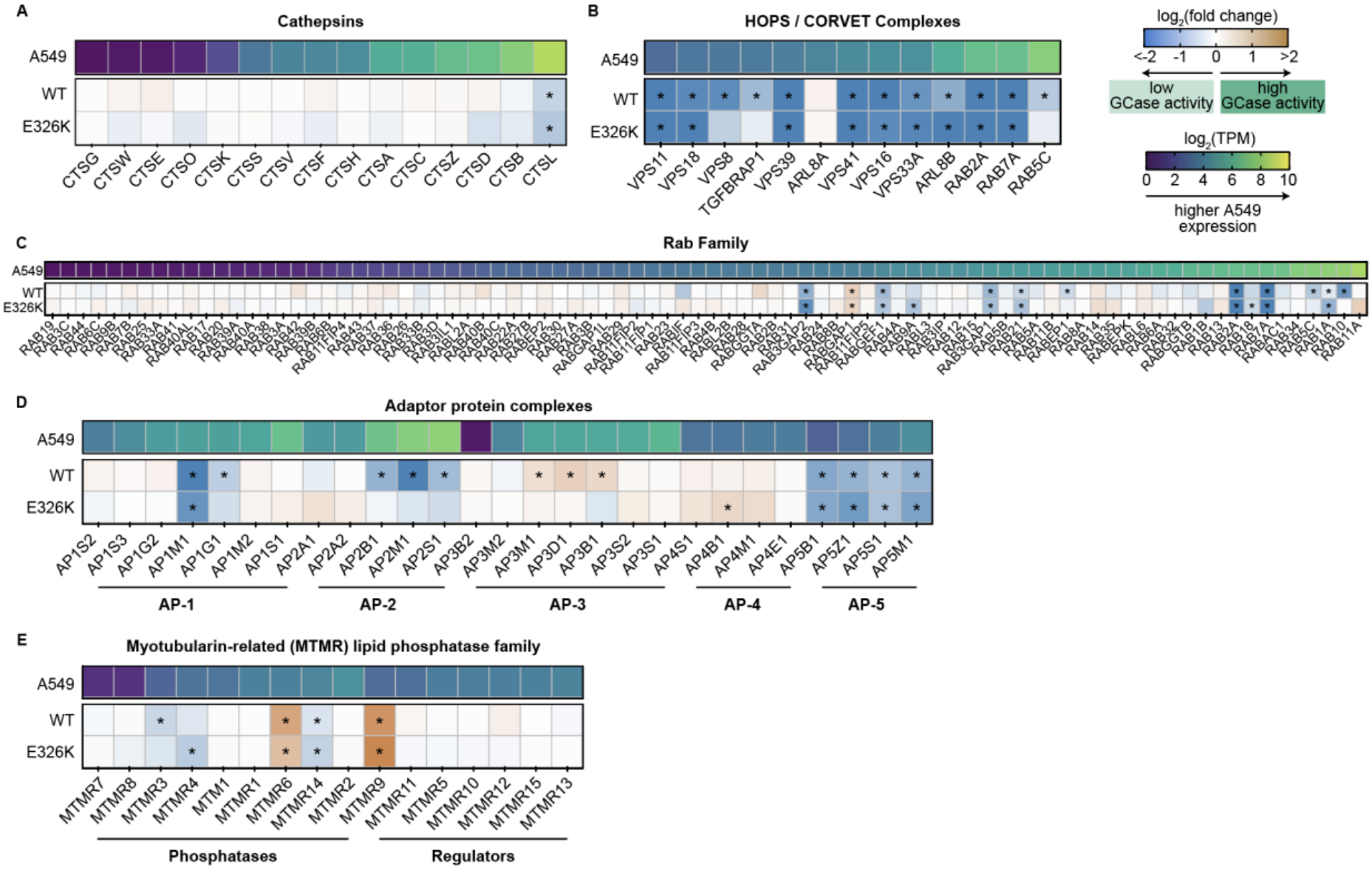
GCase activity is regulated broadly by endolysosomal trafficking pathways and by discrete genes across cathepsin, Rab GTPase, and MTMR gene families. **(A-E)** Heatmaps of cathepsins **(A)**, HOPS and CORVET complexes **(B)**, Rab family of genes **(C)**, adaptor protein (AP) complex **(D)**, and myotubularin-related lipid phosphatase family genes **(E)** showing baseline expression in A549 cells^47^ (log-transformed transcripts per million, top color bar) and log2 fold change in gene-level abundance between GCase^High^ and GCase^Low^ activity populations in the WT and E326K screens (blue–red scale). Asterisks denote statistically significant hits (FDR < 0.05).

**Extended Data Figure 3.**
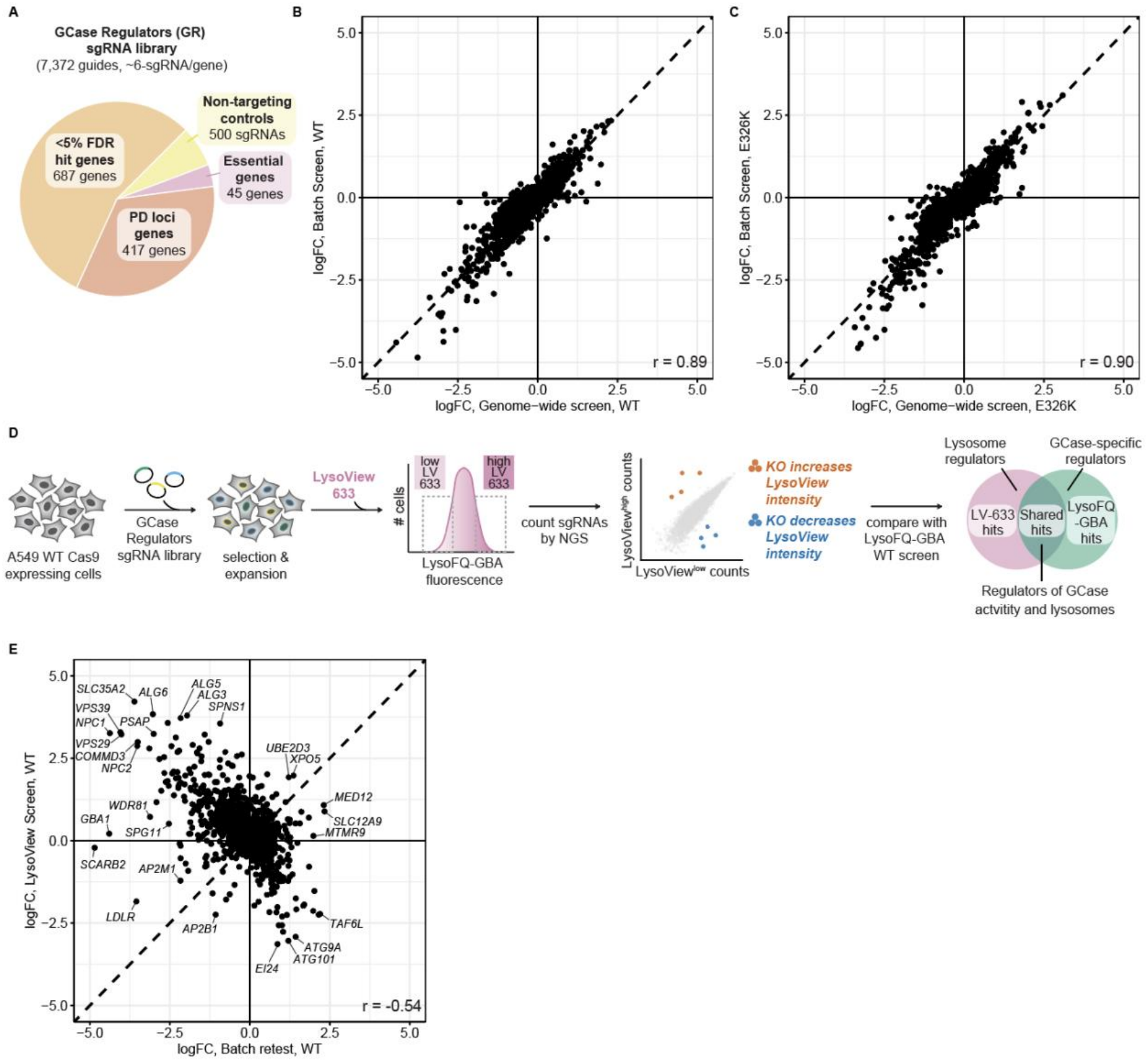
Design and screening of a custom “GCase Regulators” sgRNA library and orthogonal LysoView screen. **(A)** Composition of the custom GCase Regulators (GR) sgRNA library. **(B,C)** Scatter plots comparing log2 fold change (logFC) values for individual genes between the genome-wide screen (x-axis) and independent batch retest screens using the GR library (y-axis) in GBA1-WT **(B)** and GBA1-E326K **(C)** cells. r, Spearman’s correlation coefficient. **(D)** Schematic of the LysoView screen. A549 GBA1-WT cells were transduced with the custom GCase Regulators lentiviral sgRNA library (6 guides per gene). sgRNA-expressing cells were antibiotic selected and expanded, incubated in LysoView™ 633 for 1 hour, and the brightest 25% and dimmest 25% LysoView positive cells were sorted by FACS. Guides from each population were sequenced to determine enrichments in gene knockouts. **(E)** Scatter plot comparing log2 fold change (logFC) values for individual genes between the batch retest LysoFQ-GBA screen (x-axis) and the LysoView screen (y-axis) in GBA1-WT cells. r, Spearman’s correlation coefficient.

**Extended Data Figure 4.**
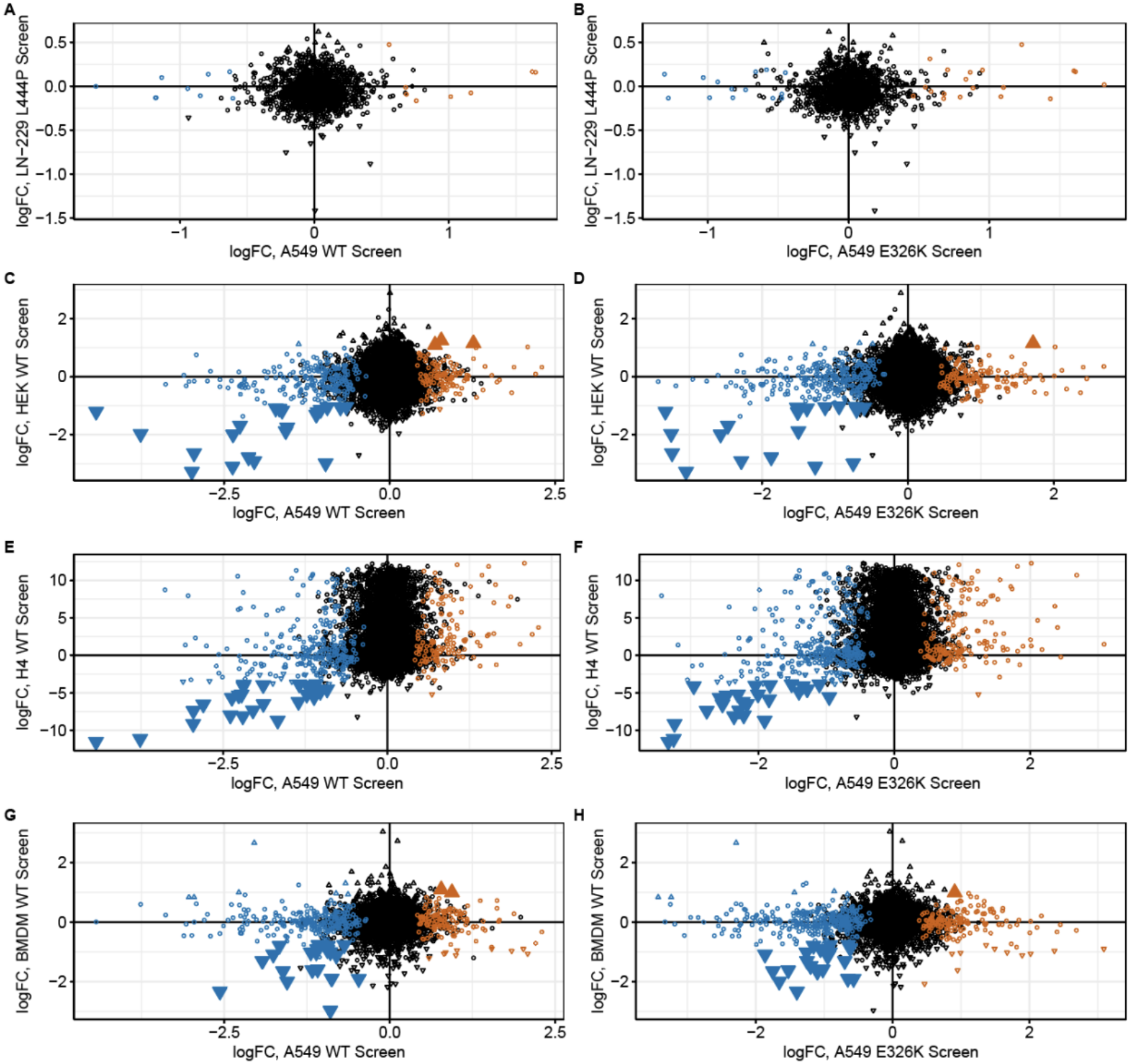
Cross-screen comparison of GCase activity regulators across cell types and *GBA1* genotypes. Scatter plots comparing log2 fold change (logFC) values for individual genes between the A549 GBA1-WT (left column) or GBA1-E326K (right column) CRISPR screens (x-axis) and four published CRISPR screens (y-axis). **(A,B)** LN-229 GBA1-L444P screen^13^, **(C,D)** HEK293 GBA1-WT screen^14^, **(E, F)** H4 GBA1-WT screen^15^, and **(G, H)** BMDM GBA1-WT screen^16^. Each point represents a single gene; GCase enhancers (blue) and suppressors (orange) are colored as in Figure 1B, with triangles/larger markers indicating shared hits in the same direction (e.g., suppressors or enhancers in both screens).

**Extended Data Figure 5.**
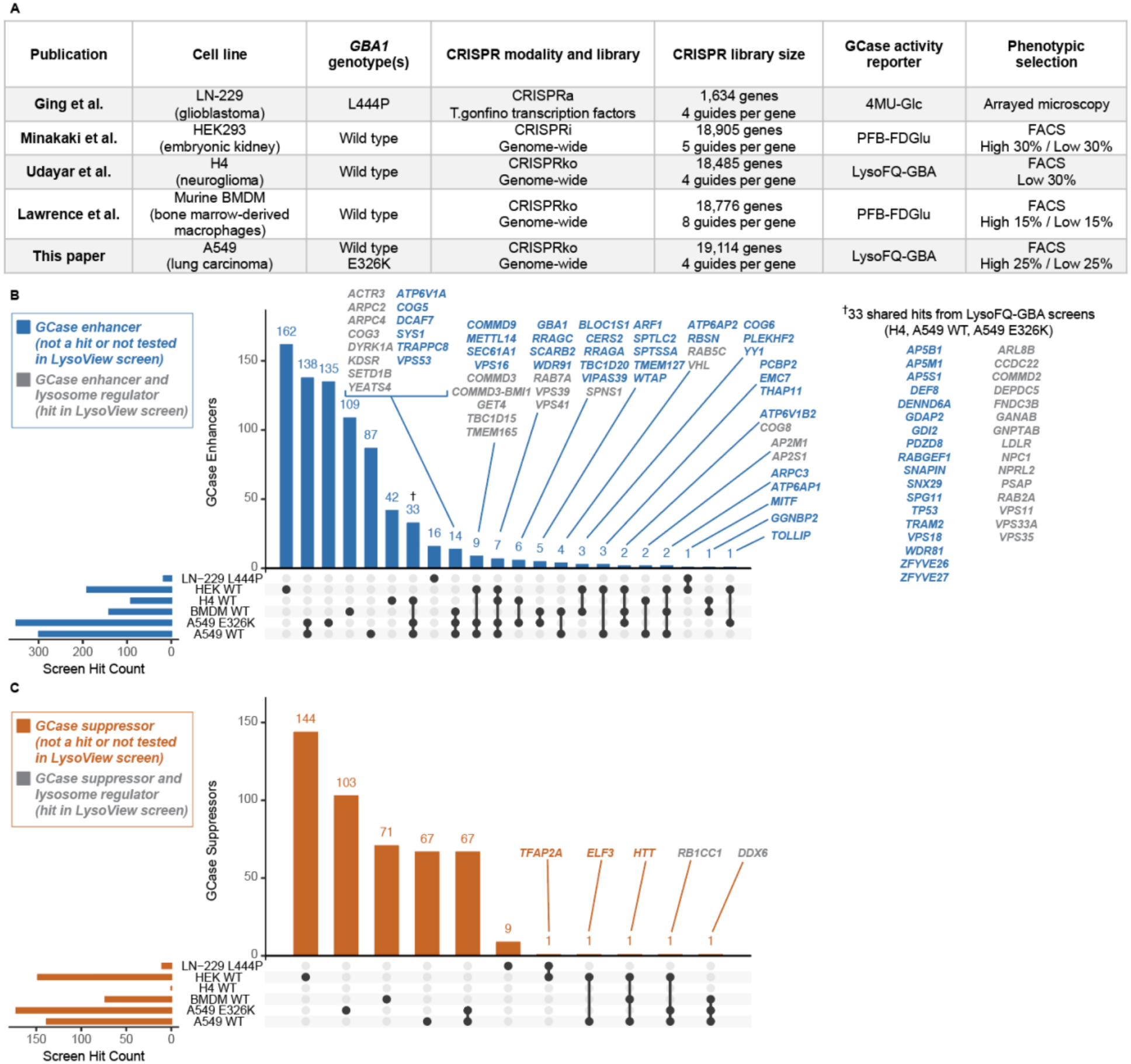
Summary of published GCase activity CRISPR screens and cross-screen overlap of hit genes. **(A)** Summary table of the CRISPR screens compared in this study. **(B,C)** UpSet plots showing the number of GCase enhancer **(B)** and GCase suppressor **(C)** hits identified in each individual screen (horizontal bars, bottom left) and in each combination of overlapping screens (vertical bars, top; dot matrix indicates which screen(s) contribute to each bar). Gene names are listed above intersection bars for shared genes from two or more different screen publications. Genes in blue (enhancers) or orange (suppressors) were not identified as hits or were not tested in the lysosome (LysoView) regulator screen, while genes in gray were also identified as hits in the LysoView screen, indicating they regulate lysosomal function more broadly. The 33 genes shared among all three LysoFQ-GBA-based screens (H4 WT, A549 WT, and A549 E326K) are listed separately at right (†).

**Extended Data Figure 6.**
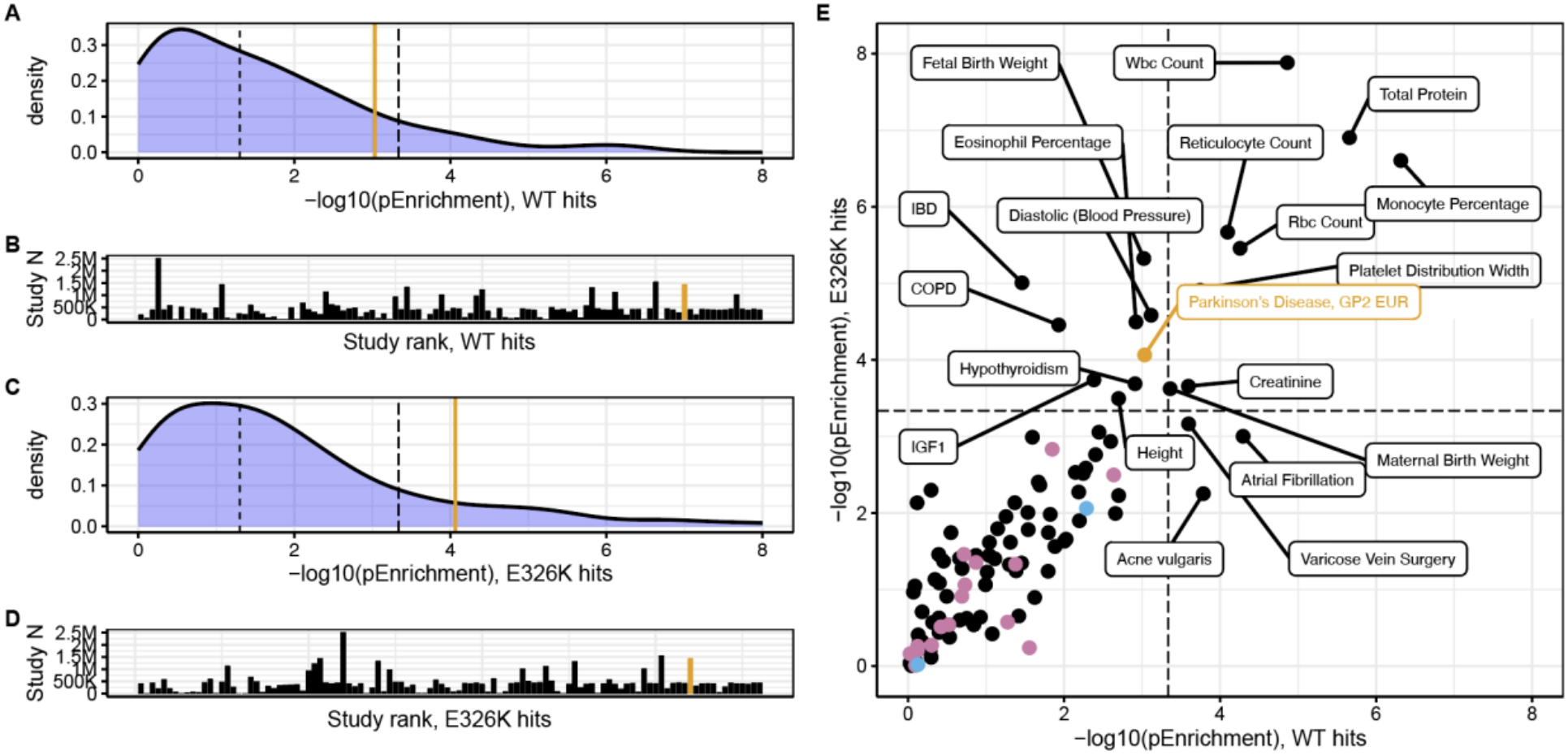
PD heritability enrichment in regions defined by GCase activity hits, compared with other traits. **(A,C)** Distribution (density) of heritability enrichment p-values from stratified LD score regression (LDSC), shown as −log10(p enrichment), across GWAS traits for regions defined by WT (A) or E326K (C) screen hits (enhancers and suppressors pooled, excluding *GBA1*). The orange line marks enrichment for the primary PD GWAS (GP2 European). Dashed lines indicate nominal significance (p = 0.05) and Bonferroni-corrected significance across traits. **(B,D)** Sample size of the GWAS for each trait in (A) and (C) (Study N), with studies ordered by enrichment rank for WT (B) or E326K (D) hits. The PD GWAS is shown in orange. **(E)** Enrichment in WT-hit regions (x-axis) versus E326K-hit regions (y-axis) for each trait. Dashed lines indicate the Bonferroni threshold, selected traits are labeled, and PD (GP2 EUR) is shown in orange. Blue dots indicate neurodegenerative diseases, and pink dots indicate neurological and/or psychiatric traits.

**Extended Data Figure 7.**
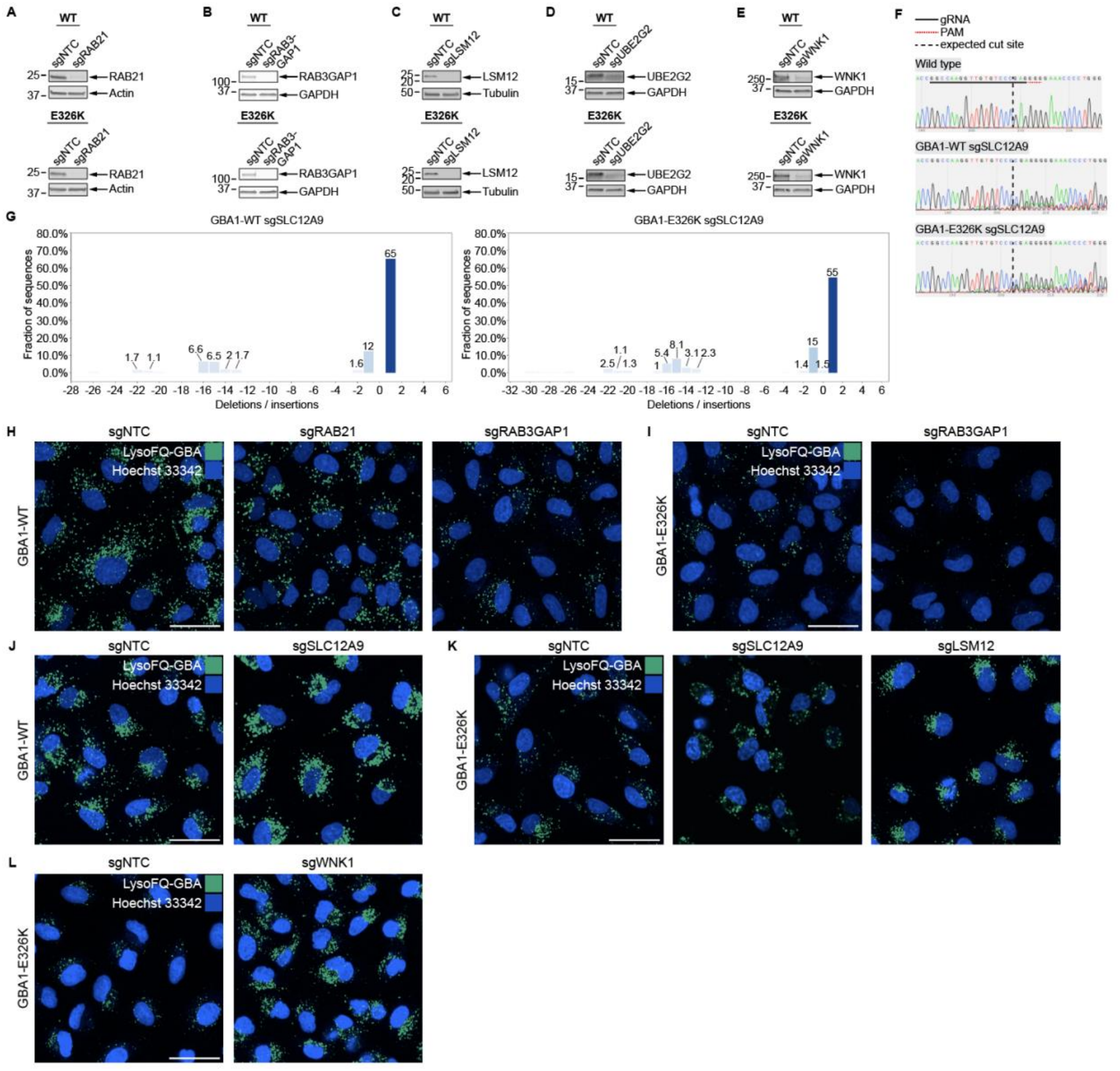
Western blot validation of CRISPR-mediated knockout of candidate GCase regulators and representative LysoFQ-GBA microscopy images. **(A-E)** Immunoblot of RAB21 **(A)**, RAB3GAP1 **(B)**, LSM12 **(C)**, UBE2G2 **(D)**, or WNK1 **(E)** in GBA1-WT (top) or GBA1-E326K (bottom) cells expressing a non-targeting guide or sgRNAs against the indicated gene. **(F)** Sanger sequence traces showing the region around the Cas9 cut site in genomic DNA extracted from A549 wild type control cells (top trace), GBA1-WT sgSLC12A9 cells (middle trace), or GBA1-E326K sgSLC12A9 cells (bottom trace). **(G)** Deconvolution plots showing the spectrum of indels and their frequencies for GBA1-WT sgSLC12A9 cells (left) and GBA1-E326K sgSLC12A9 cells (right). **(H-L)** Representative images of LysoFQ-GBA in GBA1-WT or GBA1-E326K A549 cells expressing a non-targeting guide or sgRNAs against RAB21 or RAB3GAP1 **(H,I)**, SLC12A9 or LSM12 **(J,K)**, or WNK1 **(L)**. Nuclei were stained with NucBlue (Hoechst 33342); scale bar = 20 um.

## Supplementary Data Files

**Supplementary Data 1. Gene-level results of the genome-wide CRISPR screens, with batch retest and LysoView screen results.** Separate tabs give gene-level results (19,114 genes each) for the genome-wide screens in GBA1-WT and GBA1-E326K A549 cells. For each gene, the tables report the median guide-level log2 fold change (logFC), RRA p-value, screen-wide FDR, and RRA ρ score, along with a direction call: “down”: GCase enhancer (knockout decreases GCase activity), “up”: GCase suppressor (knockout increases GCase activity), “n.s.”: not significant; a hit requires FDR < 0.05 and a ≥1.2-fold change. Baseline A549 expression (log2 TPM, DepMap) is included for each gene. Results from the batch retest screen with the custom GCase Regulators library (suffix “_retest”) are listed alongside. Each hit also carries a “high_confidence” flag, TRUE when the direction of effect matched the genome-wide screen and the nominal retest p-value was < 0.05. The WT tab also contains results from the LysoView lysosome function screen (suffix “_lysoview”). Blank cells indicate genes that were not tested or annotated.

**Supplementary Data 2. Gene Ontology enrichment results for GCase enhancer and suppressor hits.** Each tab gives clusterProfiler GO enrichment results (Biological Process, Cellular Component, and Molecular Function; column GO_category) for one of six hit gene lists, excluding *GBA1*. The lists are suppressors or enhancers that are shared between screens, WT-only, or E326K-only. Enrichment was tested against all genes tested in the primary screen, for gene sets of 10–500 genes, with Benjamini–Hochberg correction. Terms with q-value ≤ 0.2 are reported, and adjusted p < 0.05 was used as the significance threshold. For each term, the tables give the GO identifier and description, gene ratio, background ratio, enrichment statistics, p-value, adjusted p-value, q-value, and the Entrez IDs and number of hit genes annotated to the term.

**Supplementary Data 3. Partitioned heritability enrichment in regions defined by GCase screen hits across 108 GWAS.** The table gives stratified LD score regression results for 108 GWAS results, in regions defined by all hits (enhancers and suppressors pooled, excluding *GBA1*) from the WT (“WT_all”) and E326K (“E326k_all”) screens. For each GWAS and gene list, the table reports the proportion of SNPs and heritability in the annotation, heritability enrichment with its standard error and p-value, the annotation coefficient with its standard error and z-score, and the mean GWAS sample size.

**Supplementary Data 4. PD GWAS loci containing GCase activity screen hits.** The table lists the 66 loci (of 134 PD GWAS loci, excluding the HLA locus) that contain at least one hit from the WT and/or E326K screens, with one row per screen-hit gene per locus (109 rows, 105 unique genes). Genes that fall in overlapping 1 Mb windows appear under each locus. For each locus, the table gives the locus number, nearest gene, locus status (Known or Novel), and the top-ranking gene(s) from the GP2 PD GWAS locus browser “Evidence Per Gene” section. For each hit gene, it gives the MAGMA gene-based FDR from the PD GWAS and the screen results for WT and E326K (logFC, p-value, FDR, ρ, direction, and high-confidence flag, as in Supplementary Data 1).

**Supplementary Data 5. Rare variant gene burden analysis results.** The table gives gene burden results for rare (maximum annotated MAF < 1%) variants in GCase enhancer and suppressor gene lists in PD cases versus controls. The gene lists are the shared, WT-specific, and E326K-specific lists, each tested with three variant filters: synonymous (negative control), pLoF, and pLoF + SIFT + PolyPhen2. European and cross-ancestry meta-analysis tabs give random-effects (REML) meta-analysis results for the 18 tests per analysis (3 gene lists × 2 directions × 3 variant filters). Columns are the p-value, Benjamini–Hochberg-adjusted p-value (P.adj, computed across the 12 non-synonymous tests and left blank for synonymous tests), odds ratio with 95% CI, and I². The remaining tabs give per-cohort results: AMP-PD EUR, GP2 EUR, GP2 AFR, GP2 EAS, and two AMP-PD subgroup analyses: sporadic PD vs. controls without *GBA1*/*LRRK2*/*SNCA* variants and *GBA1*-PD vs. *GBA1*-variant controls. These tabs report case and control counts, variant and carrier counts, effect size (beta), standard error, p-value, and odds ratio with 95% CI.

**Supplementary Data 6. sgRNA sequences used for pooled knockout cell lines.** The table lists the 5′→3′ guide sequences used to generate pooled CRISPR knockout A549 cell lines: a non-targeting control and one guide each for *RAB21*, *RAB3GAP1*, *SLC12A9*, *LSM12, UBE2G2*, and *WNK1*.

## Supplementary Figures

**Supplementary Figures 1–66. PD GWAS and GCase activity screen results at PD GWAS loci containing screen hits.** Each figure shows one PD GWAS locus that contains at least one hit from the WT and/or GBA1-E326K GCase activity screen (excluding the HLA locus). Each locus window spans 1 Mb on either side of the lead SNP in the locus. (**A**) Regional association plot of the GP2 European PD GWAS, generated with the locuszoomr R package. Points are colored by linkage disequilibrium (r²) with the index SNP (purple diamond), taken as the lead SNP with the smallest P value in the locus, using 1000G European samples; gray points have no r² available. The dashed line marks genome-wide significance (p = 5E-8). The gene track shows protein-coding genes profiled in the screens. Screen hits are highlighted by direction: suppressors (orange), enhancers (blue), and genes that are a suppressor in one screen and an enhancer in the other (pink). Non-hit genes are black. (**B**) −log10 of the MAGMA gene-based P value from the GP2 European PD GWAS for each gene in the locus. (**C, D**) −log10(ρ) from the WT (**C**) and GBA1-E326K (**D**) screens for each gene in the locus. ρ is the RRA score from the gCrisprTools analysis. Point size is proportional to the absolute log2 fold change from the screen. Points are colored by that screen’s hit status (suppressor, orange; enhancer, blue; not a hit, black). Panels **C** and **D** share a y-axis scale. In **B–D**, genes are ordered by genomic position, and genes without a MAGMA gene-based P value are omitted. Accompanies Supplementary Data 4.

**Supplementary Figure 67. Raw western blots from Extended Data Figure 7. (A-E)**

Uncropped western blots from Extended Data Figures 7A-E.

