## Supplementary Figures for "Genome-wide CRISPR Screens Link β-glucocerebrosidase Regulators to the Genetic Architecture of Parkinson’s Disease"

### Supplementary Figure 1: PD GWAS and GCase activity screen results for *GBA1* locus (locus #3)

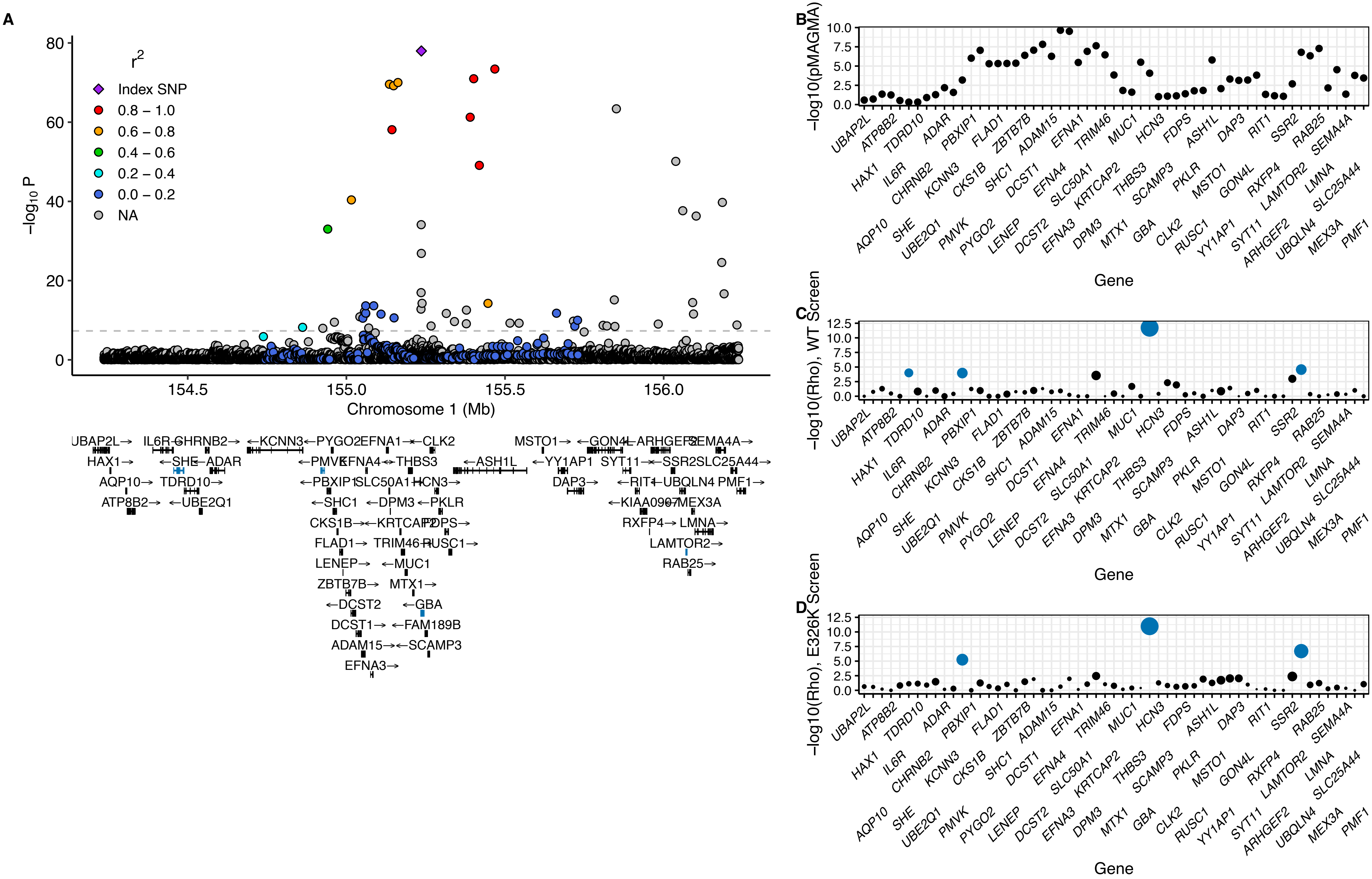

### Supplementary Figure 2: PD GWAS and GCase activity screen results for *F11R, ARHGAP30* locus (locus #4)

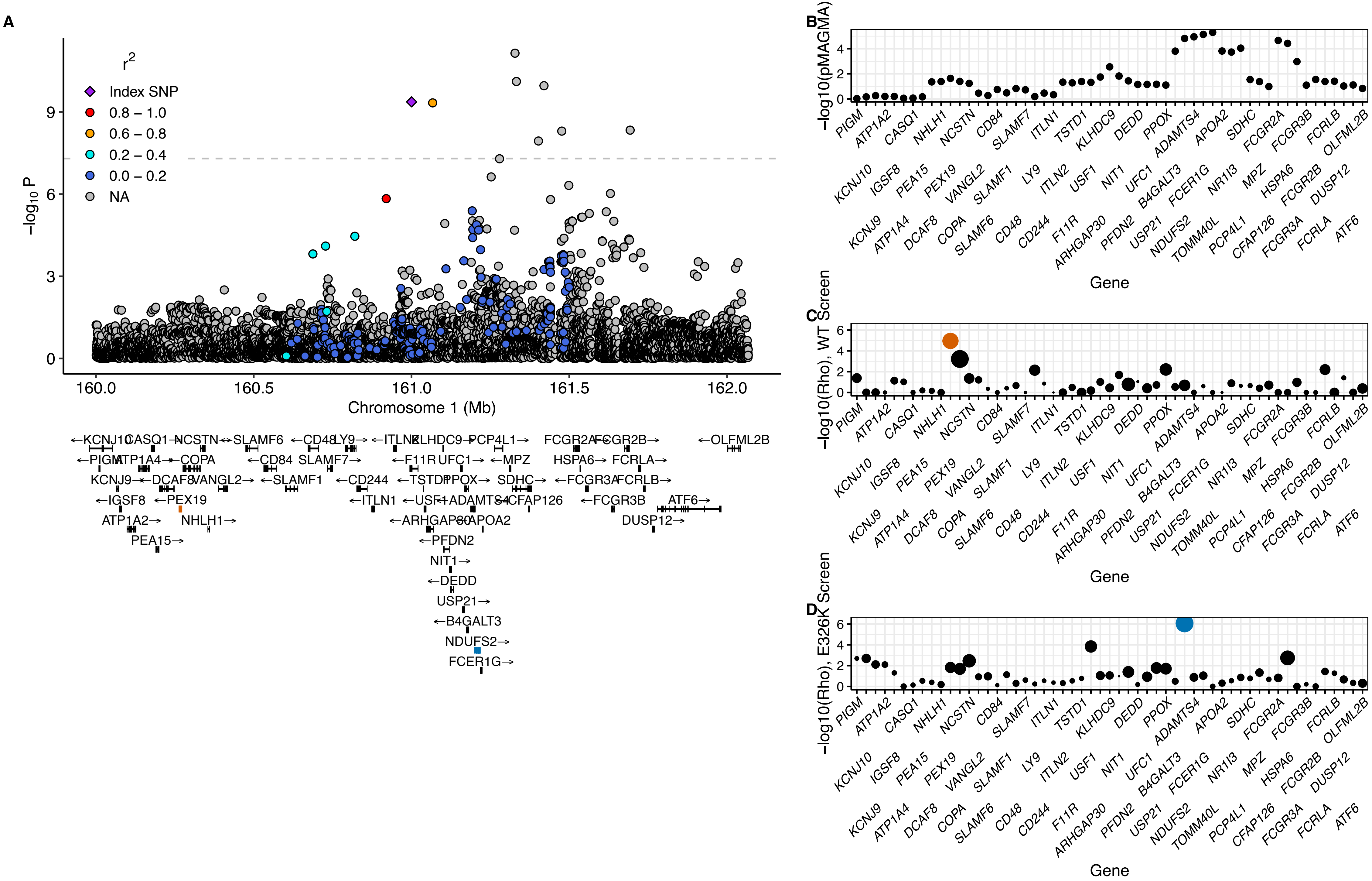

### Supplementary Figure 3: PD GWAS and GCase activity screen results for *SDHC* locus (locus #5)

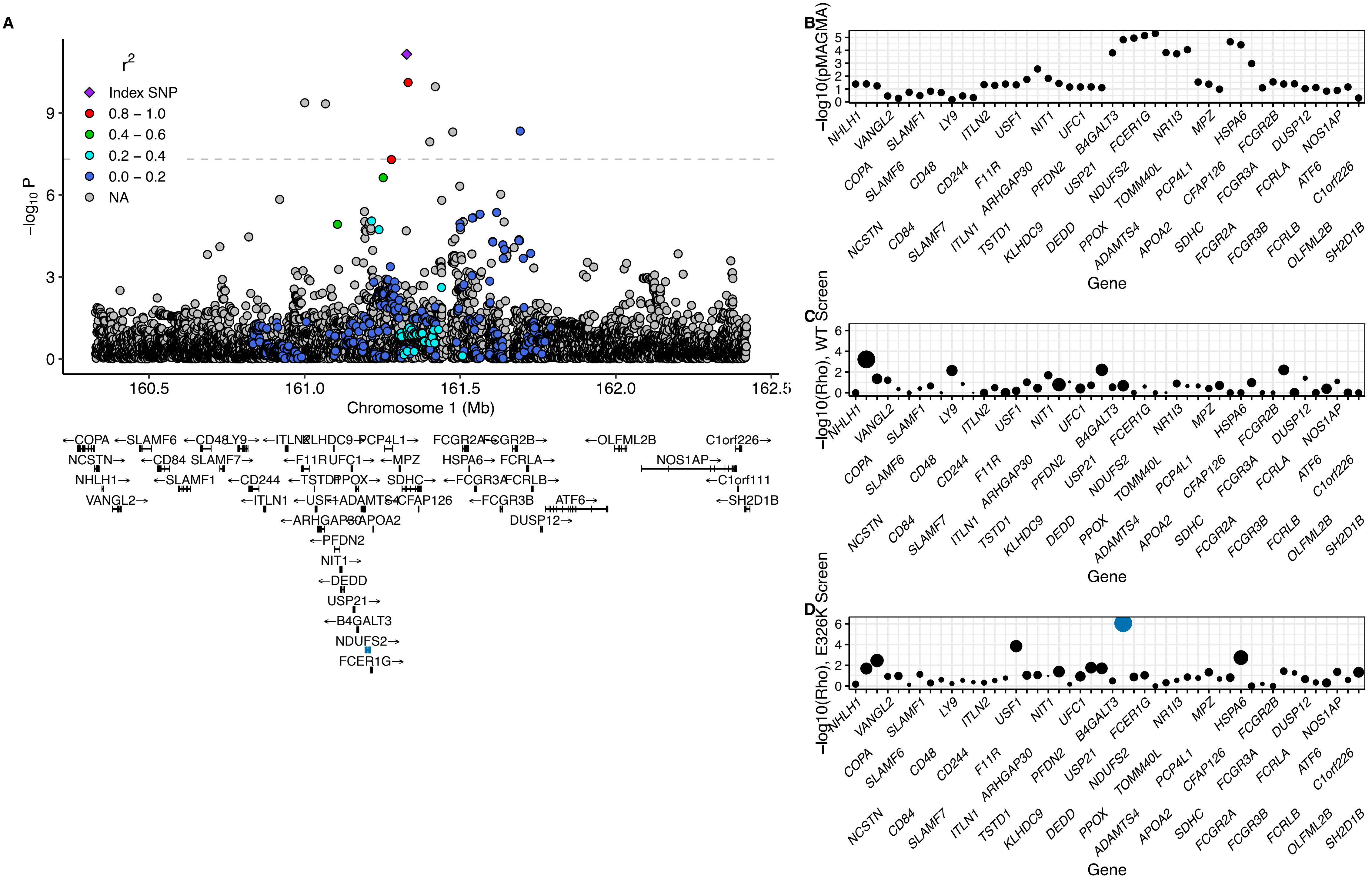

### Supplementary Figure 4: PD GWAS and GCase activity screen results for *RAB29* locus (locus #7)

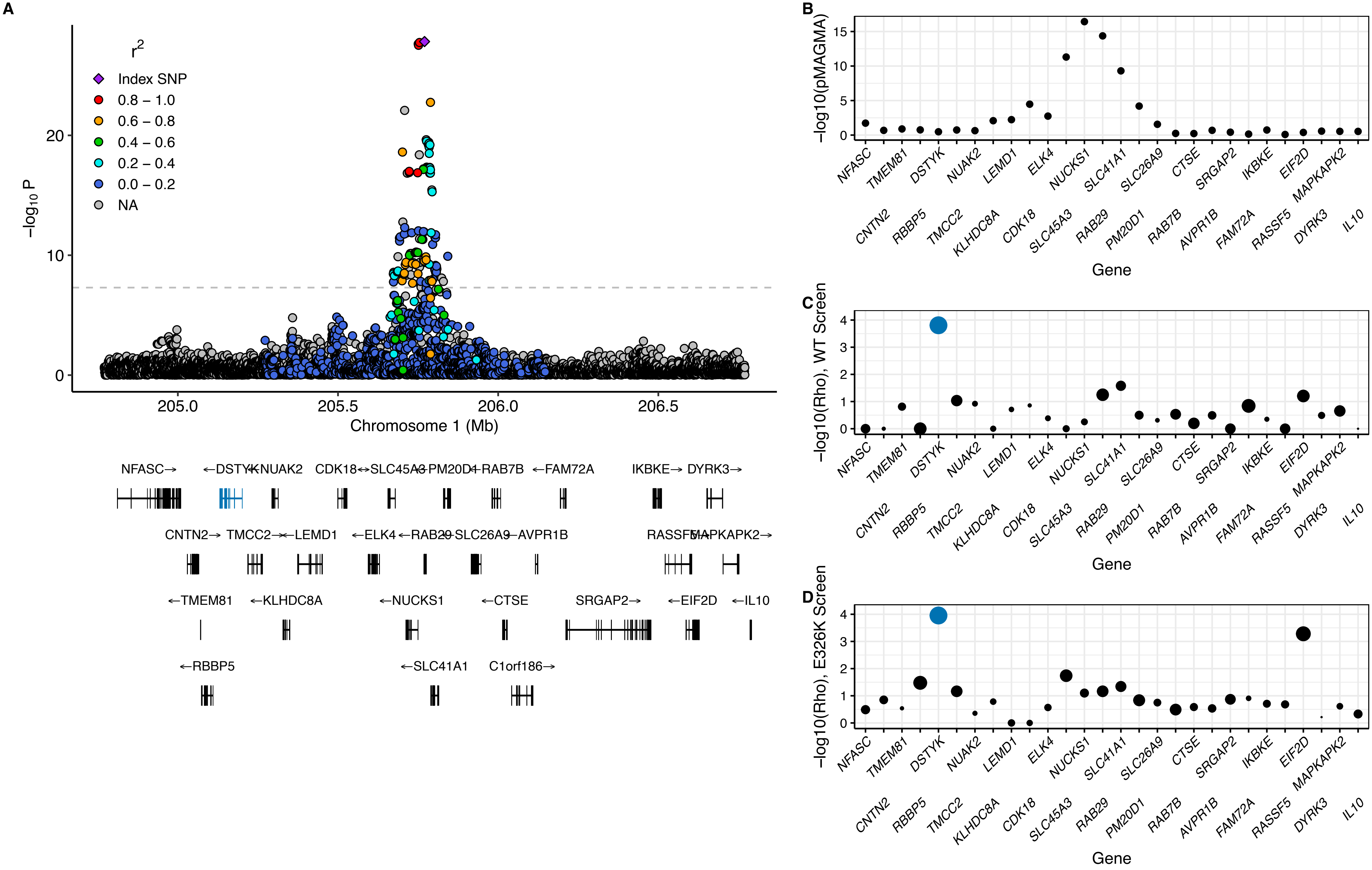

### Supplementary Figure 5: PD GWAS and GCase activity screen results for *ITPKB* locus (locus #8)

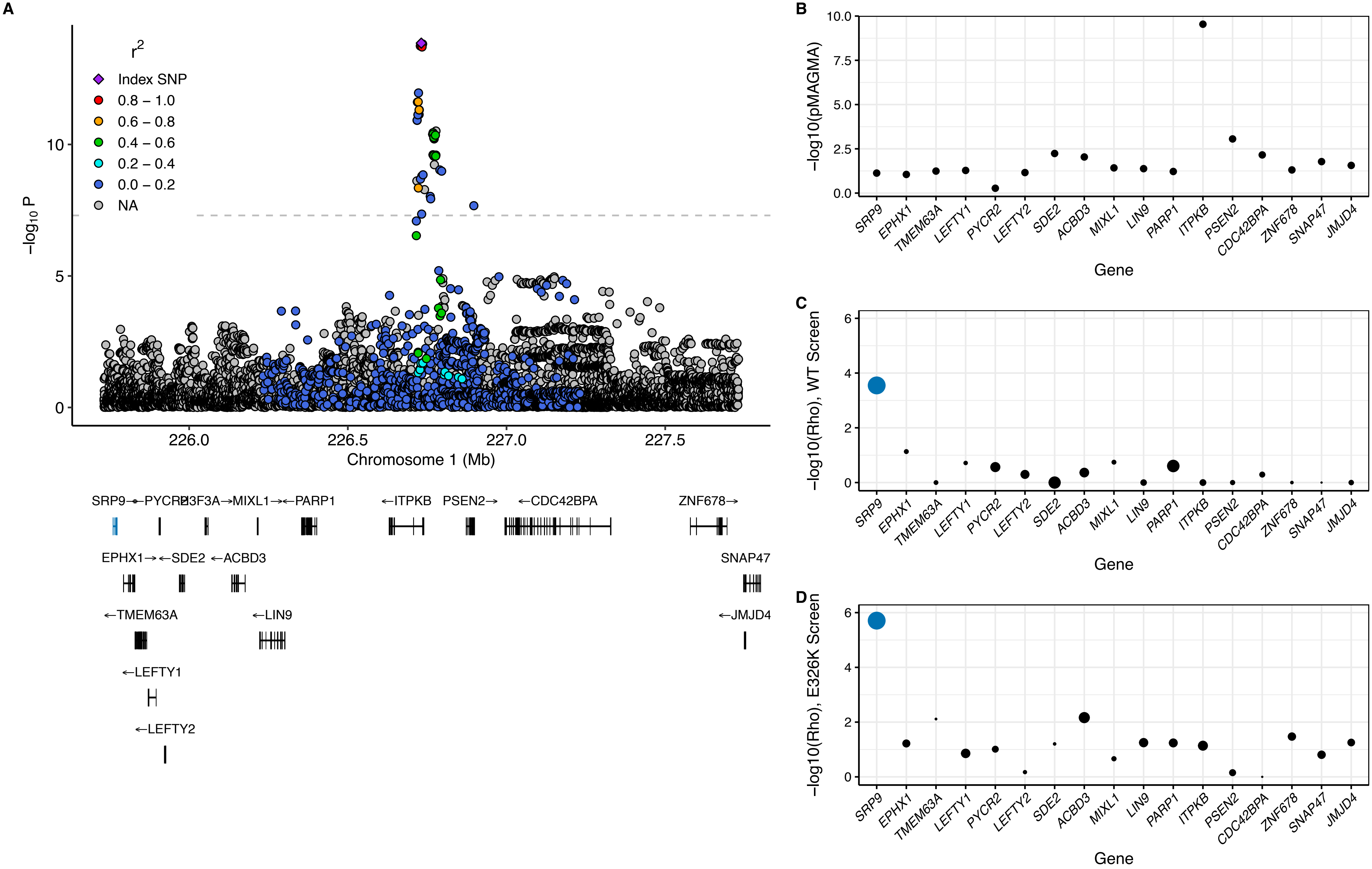

### Supplementary Figure 6: PD GWAS and GCase activity screen results for *XPO1* locus (locus #15)

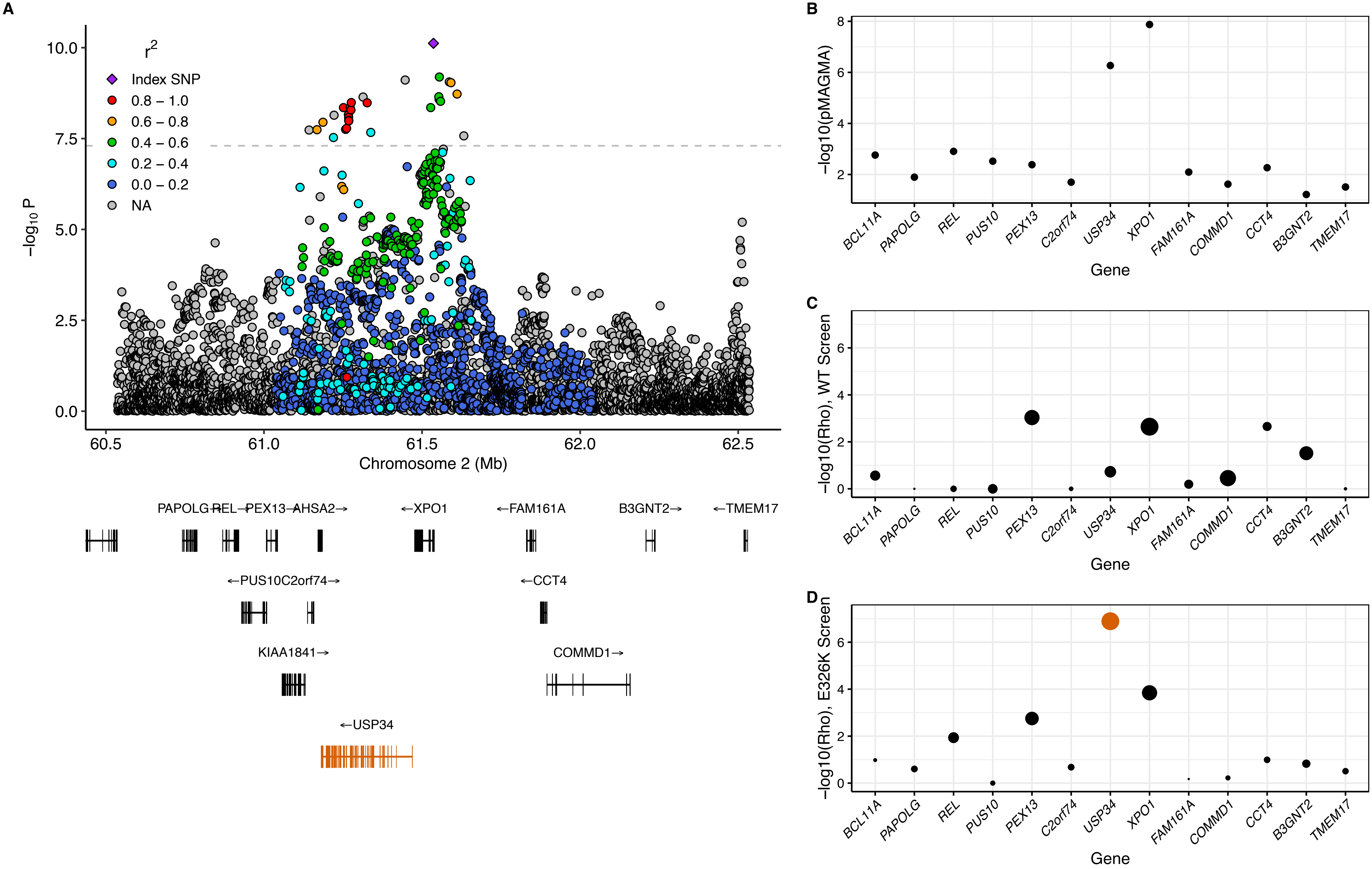

### Supplementary Figure 7: PD GWAS and GCase activity screen results for *KCNIP3* locus (locus #17)

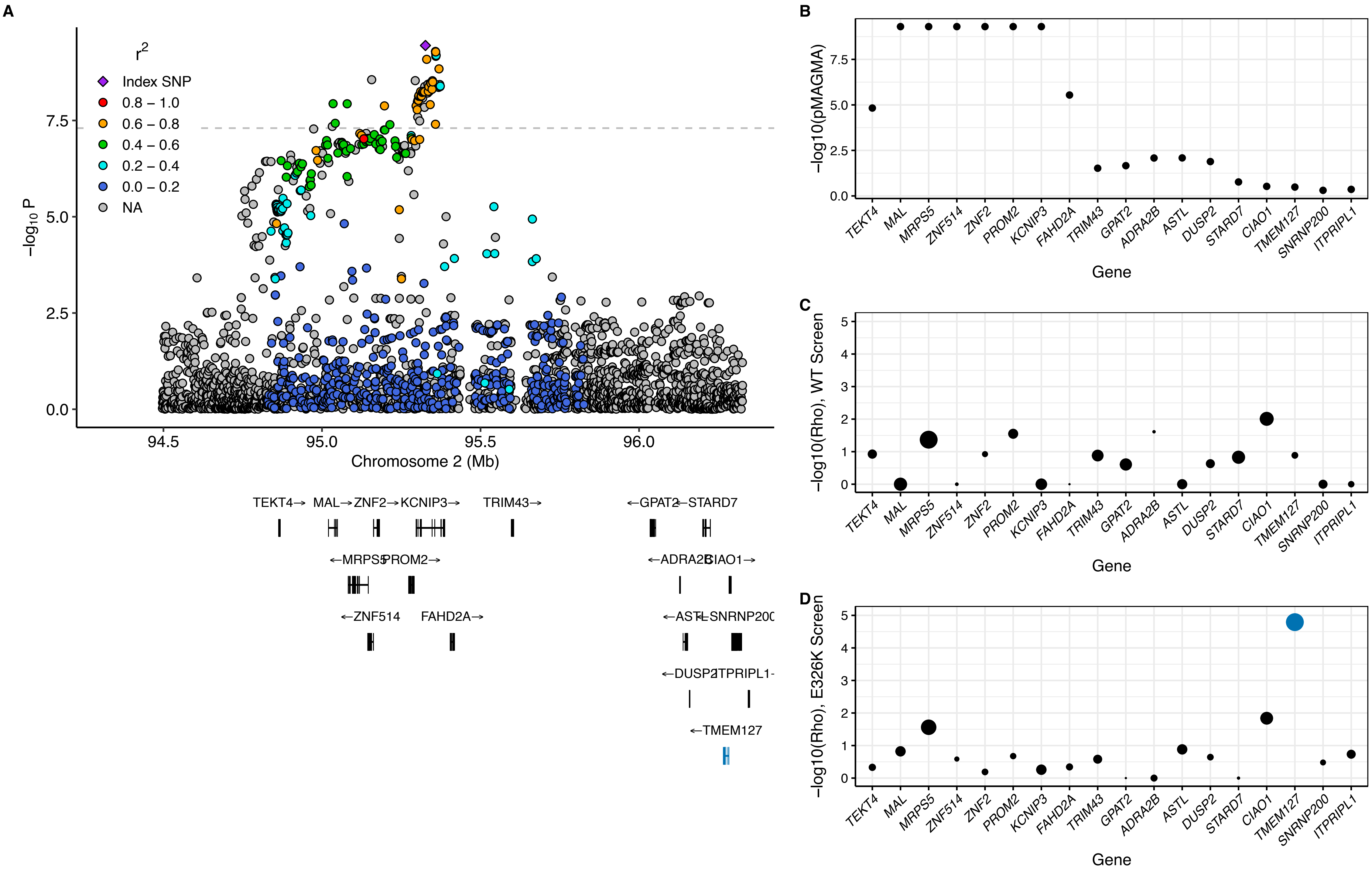

### Supplementary Figure 8: PD GWAS and GCase activity screen results for *ACMSD* locus (locus #19)

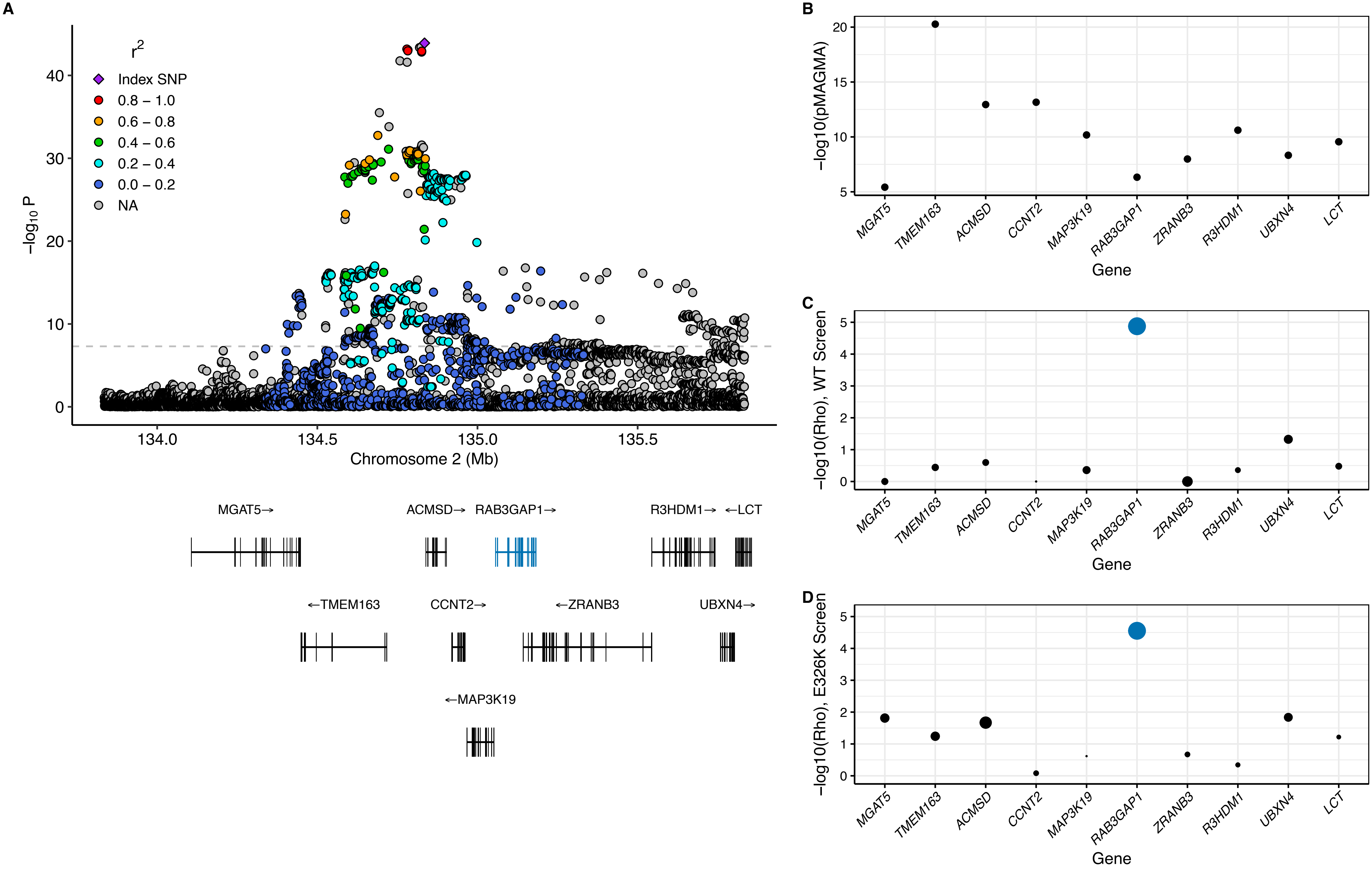

### Supplementary Figure 9: PD GWAS and GCase activity screen results for *MOBP* locus (locus #27)

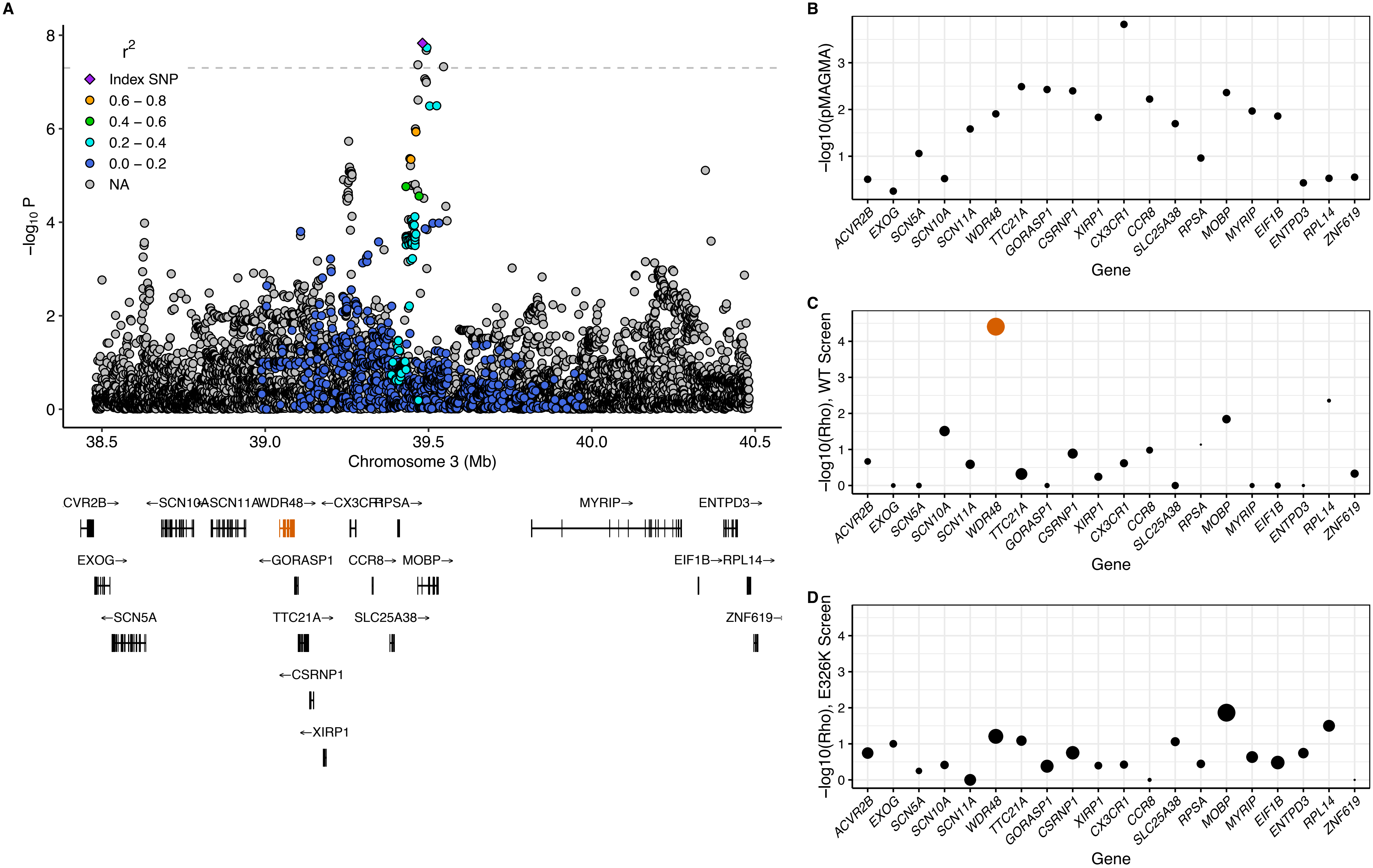

### Supplementary Figure 10: PD GWAS and GCase activity screen results for *PXK* locus (locus #28)

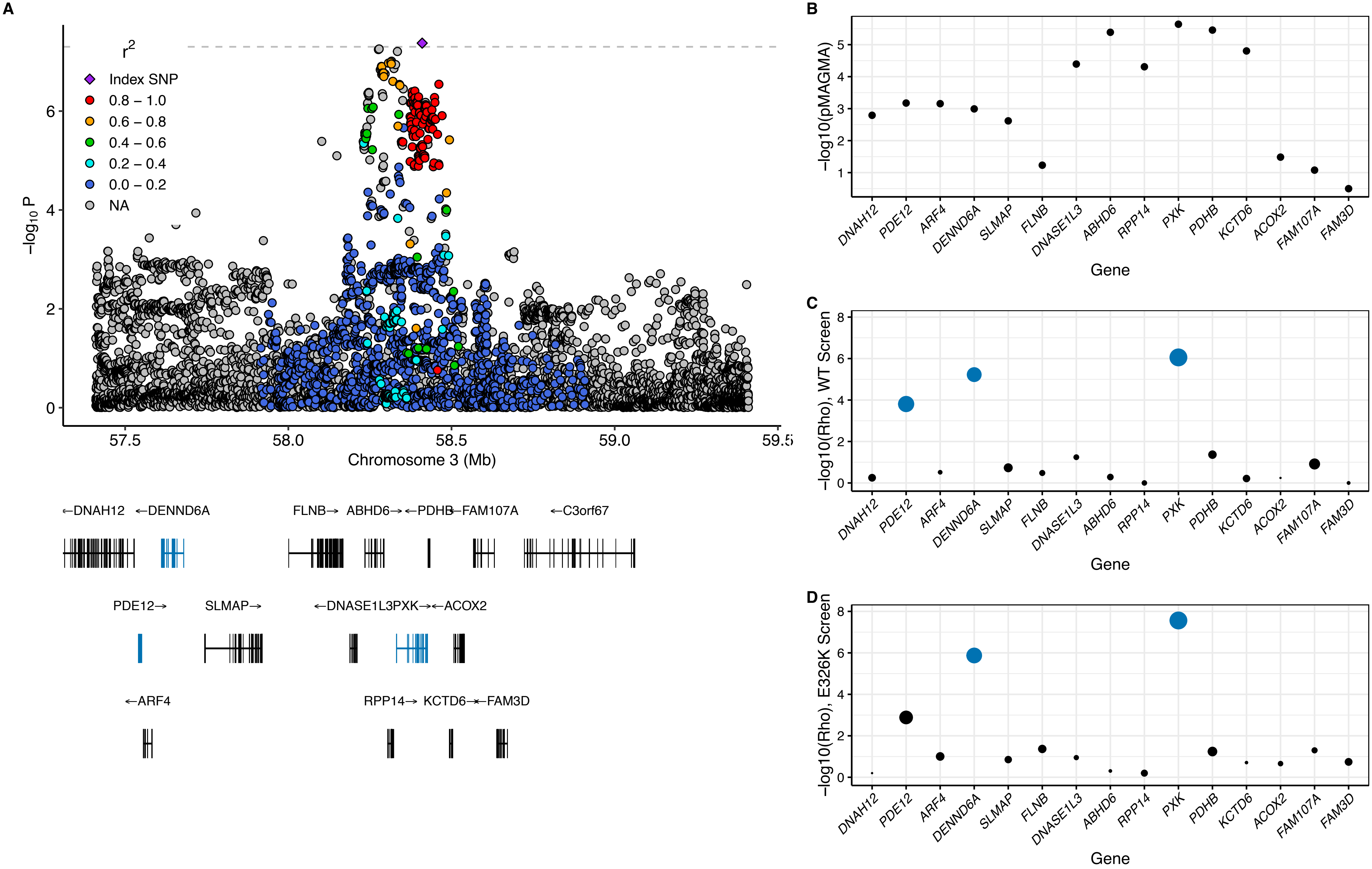

### Supplementary Figure 11: PD GWAS and GCase activity screen results for *EAF2* locus (locus #29)

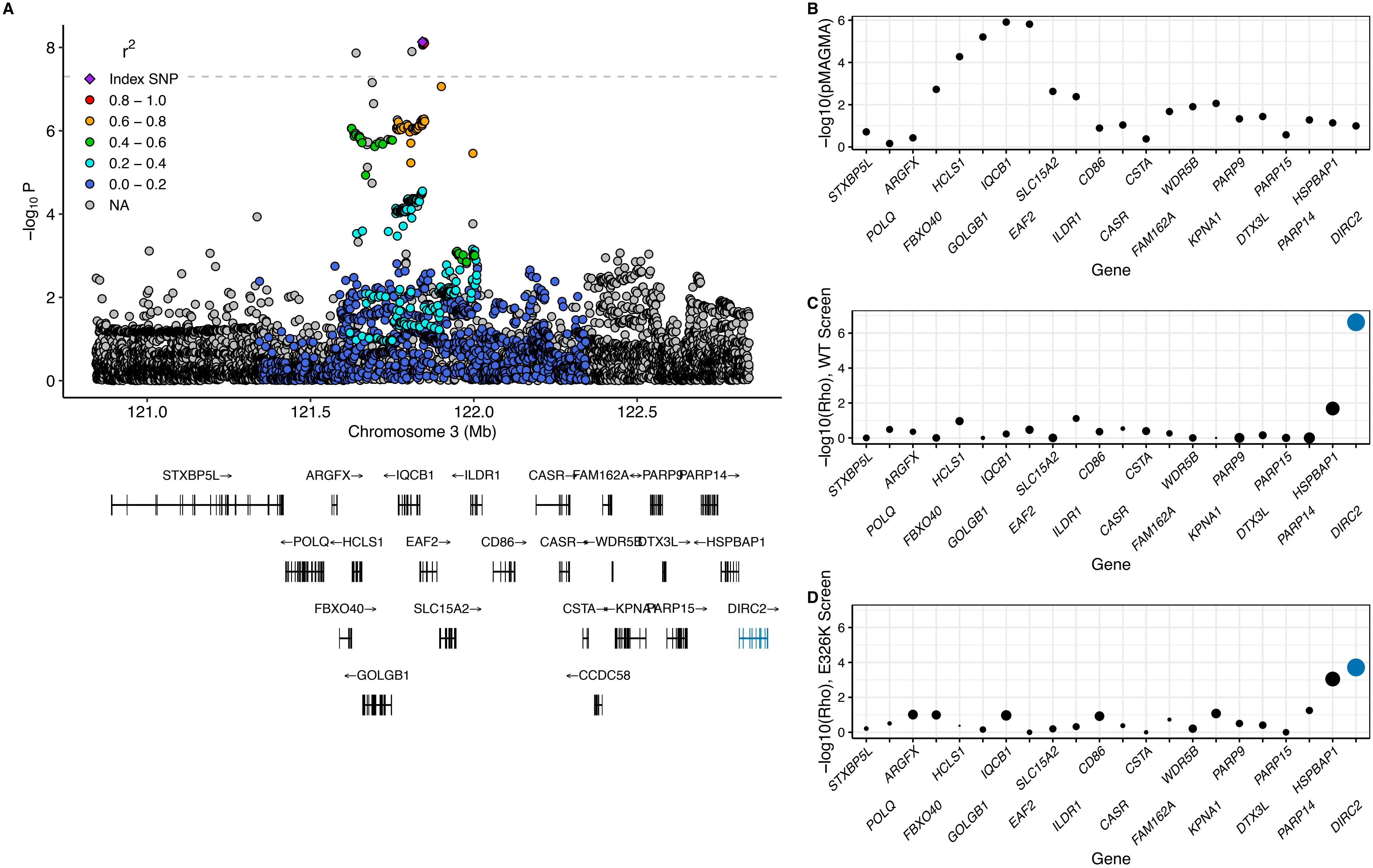

### Supplementary Figure 12: PD GWAS and GCase activity screen results for *MED12L* locus (locus #30)

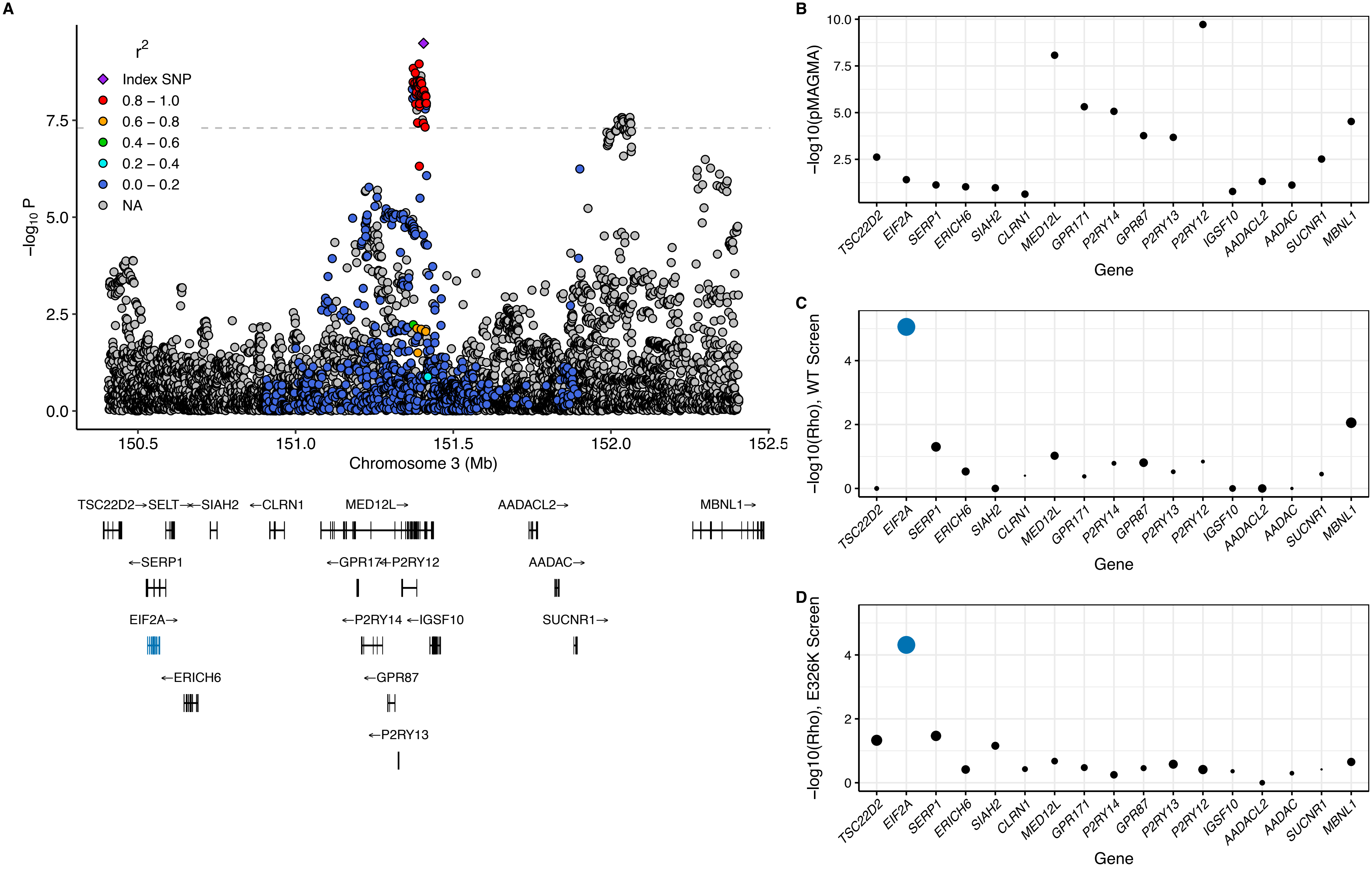

### Supplementary Figure 13: PD GWAS and GCase activity screen results for *PLCH1* locus (locus #32)

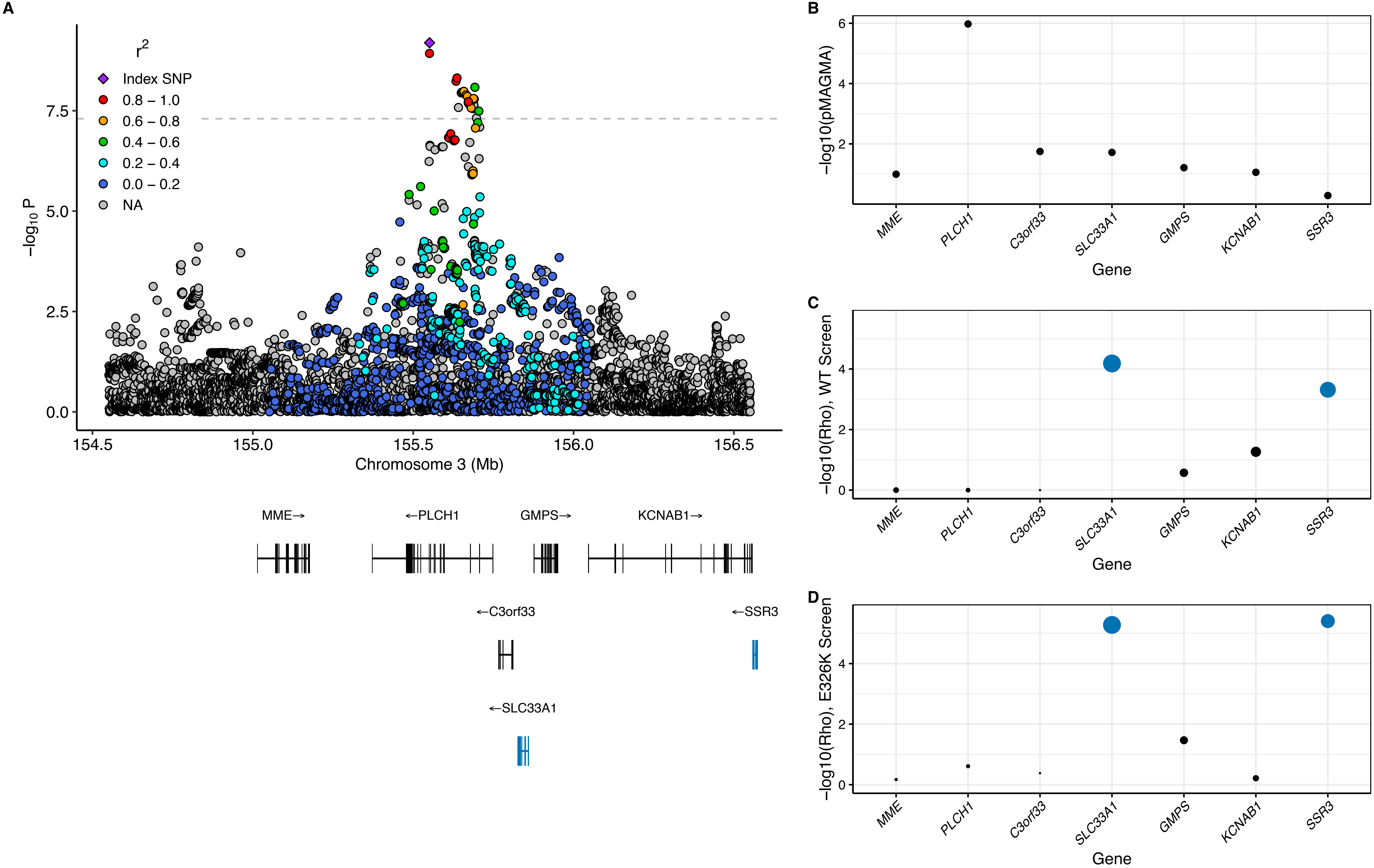

### Supplementary Figure 14: PD GWAS and GCase activity screen results for *PIK3CA* locus (locus #34)

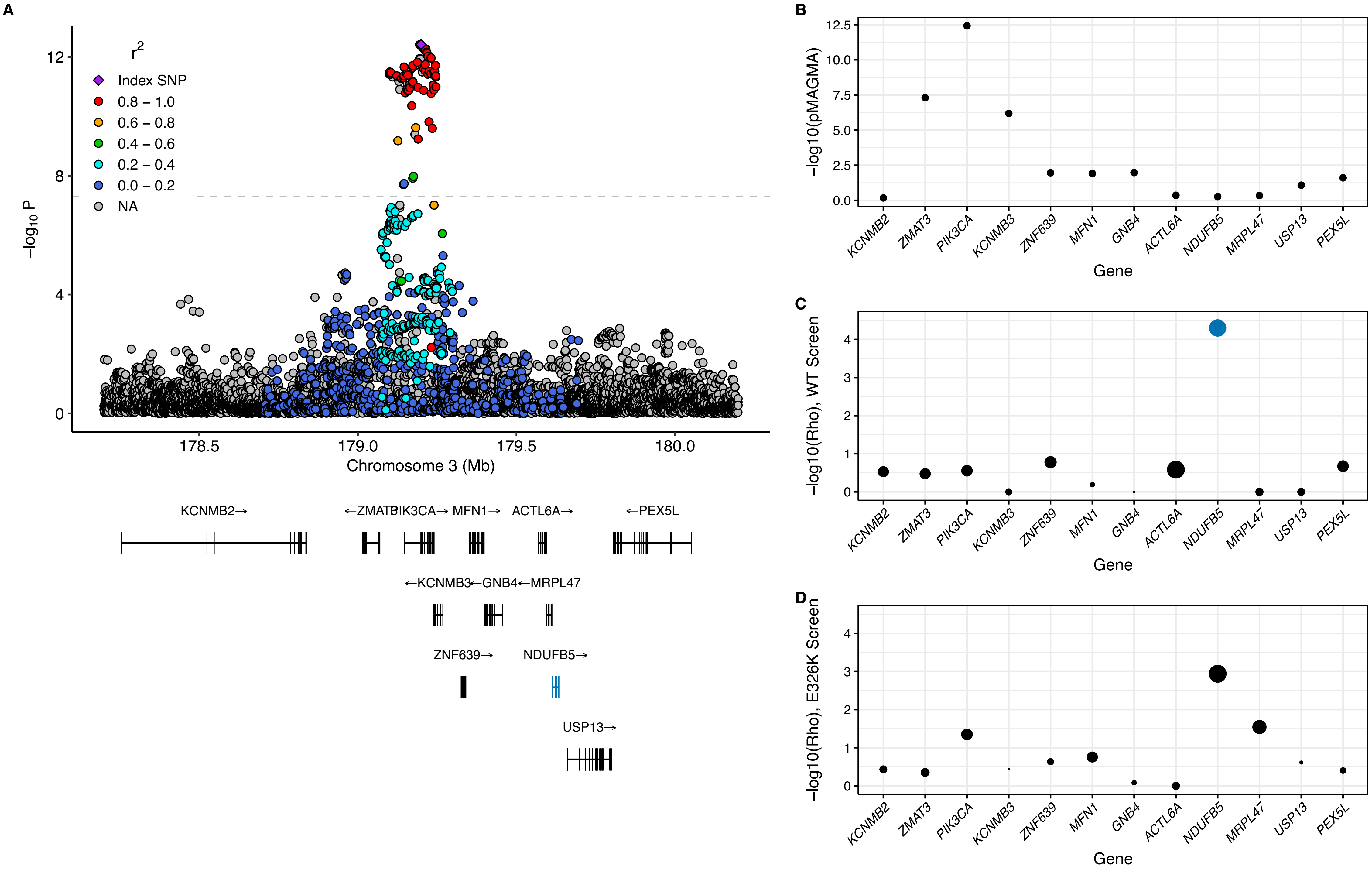

### Supplementary Figure 15: PD GWAS and GCase activity screen results for *TMEM175* locus (locus #36)

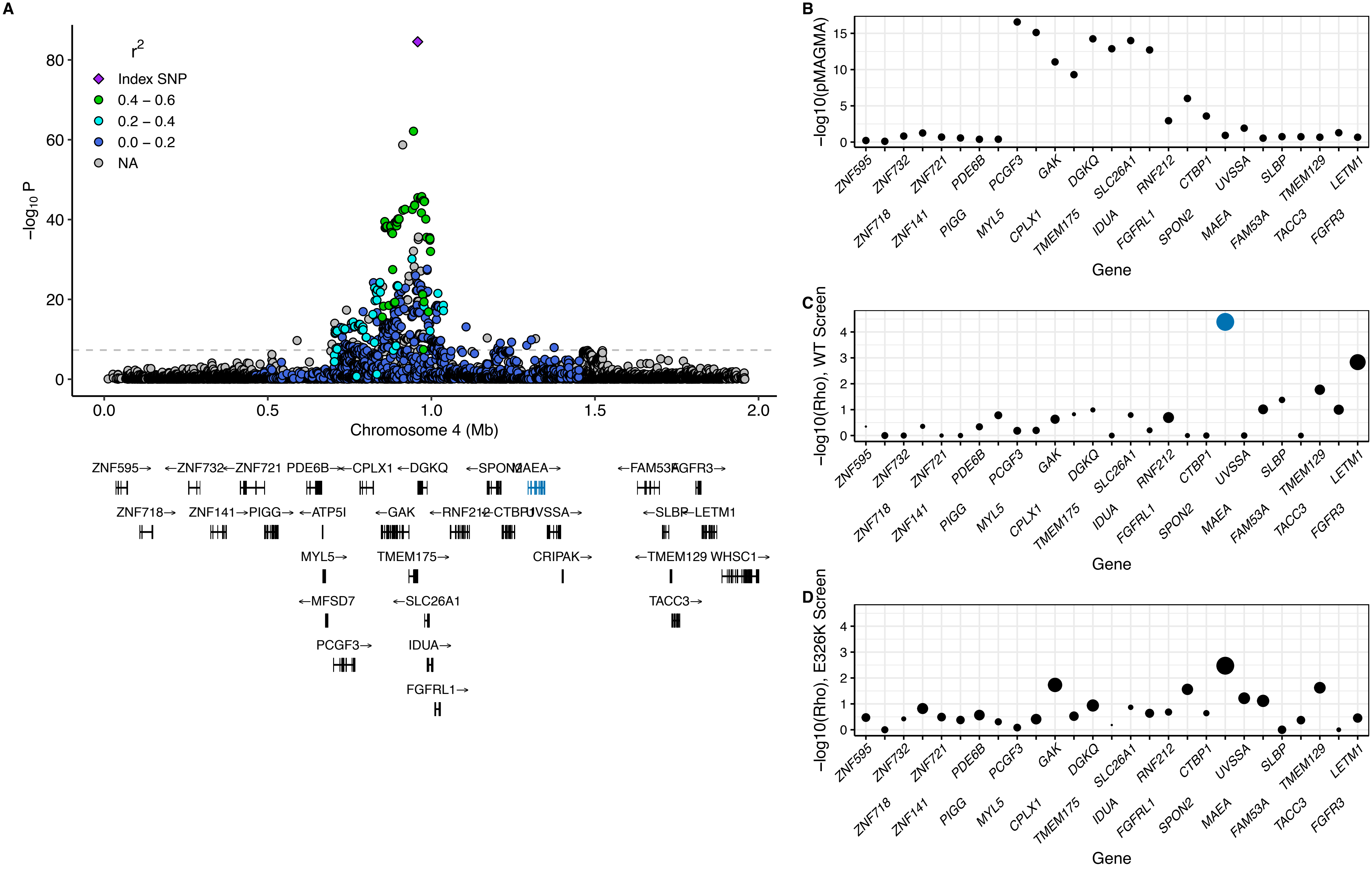

### Supplementary Figure 16: PD GWAS and GCase activity screen results for *MFSD10* locus (locus #37)

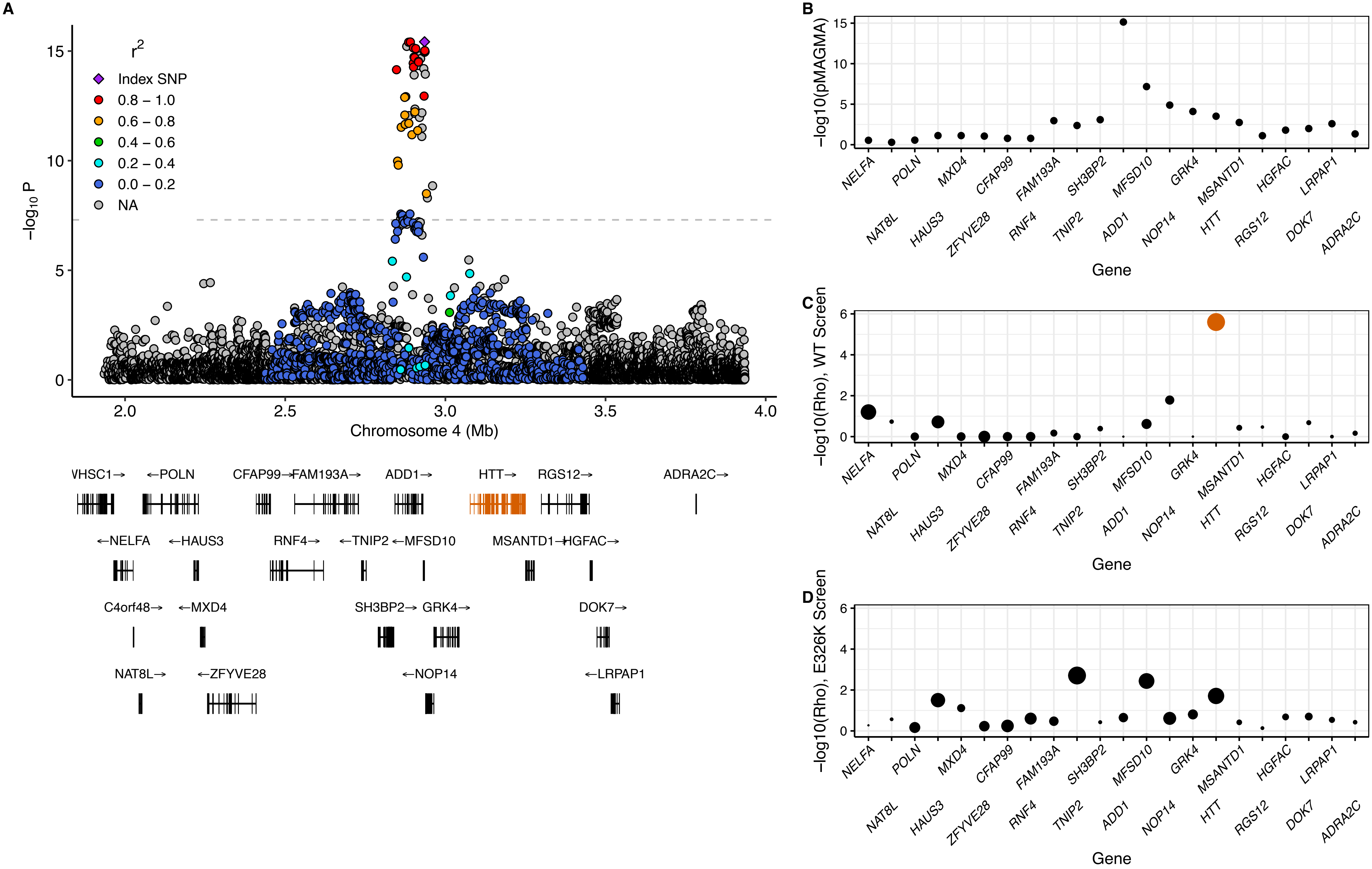

### Supplementary Figure 17: PD GWAS and GCase activity screen results for *FAM47E–STBD1* locus (locus #40)

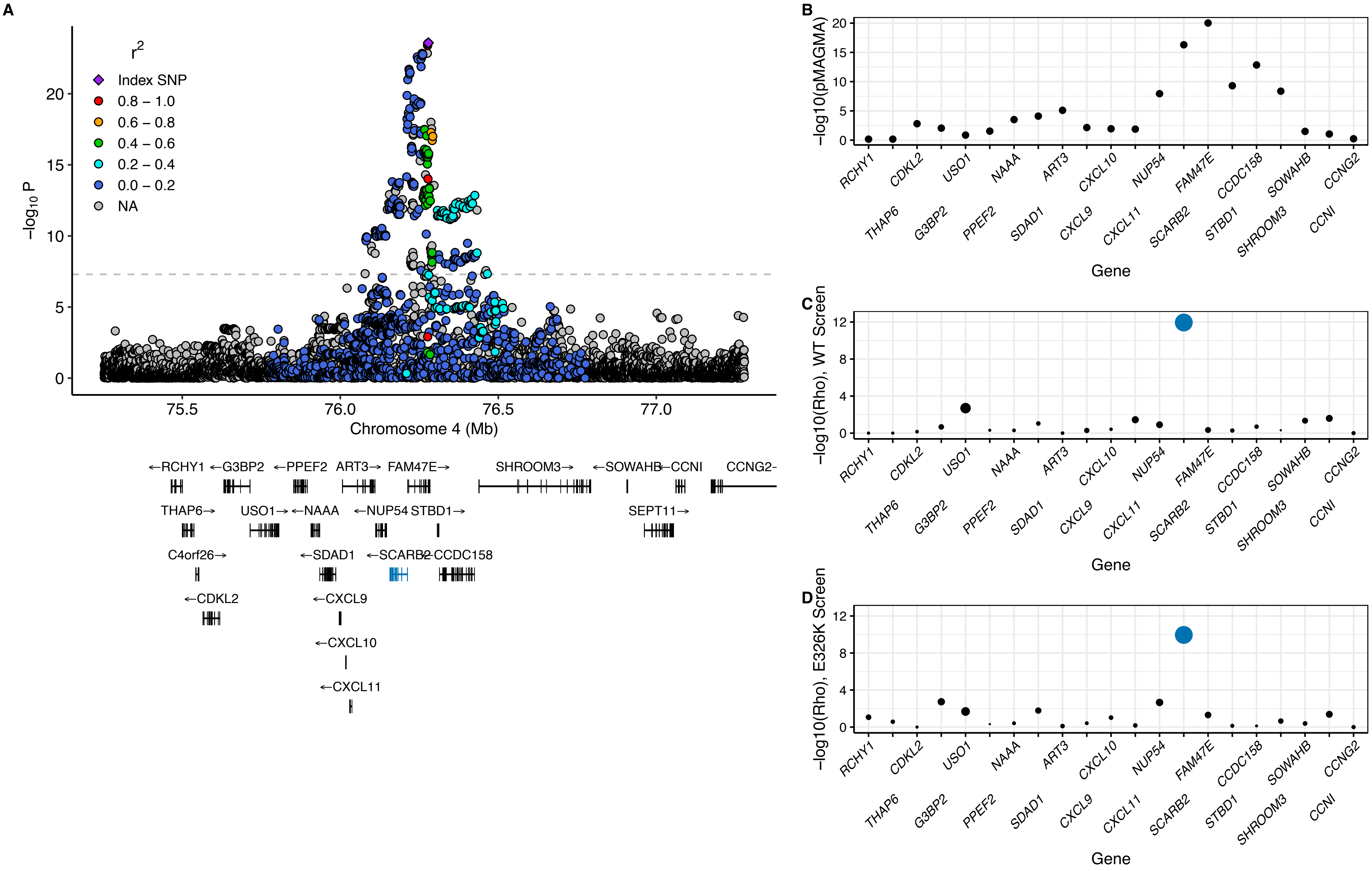

### Supplementary Figure 18: PD GWAS and GCase activity screen results for *SLC6A3* locus (locus #44)

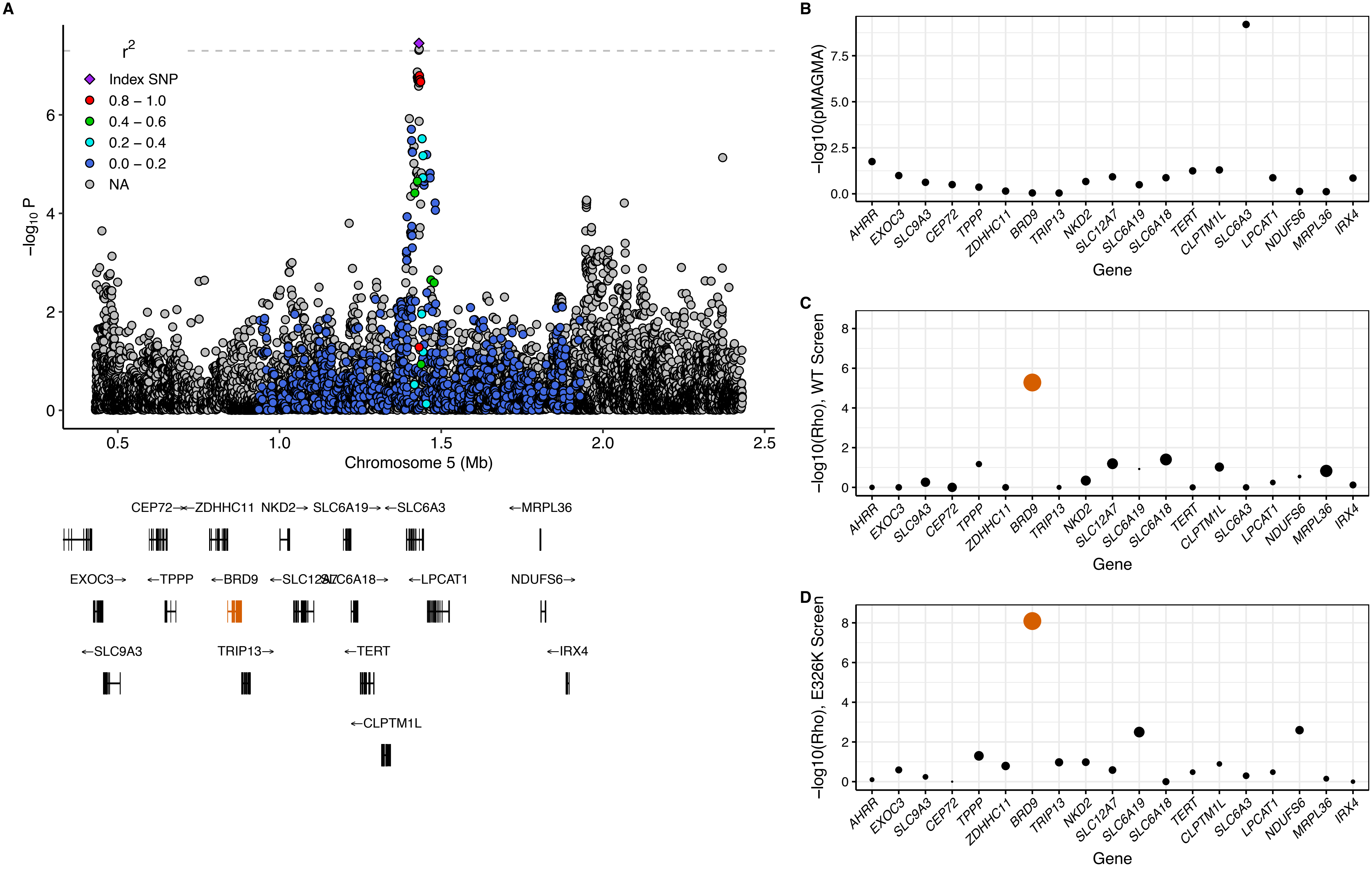

### Supplementary Figure 19: PD GWAS and GCase activity screen results for *REEP2* locus (locus #49)

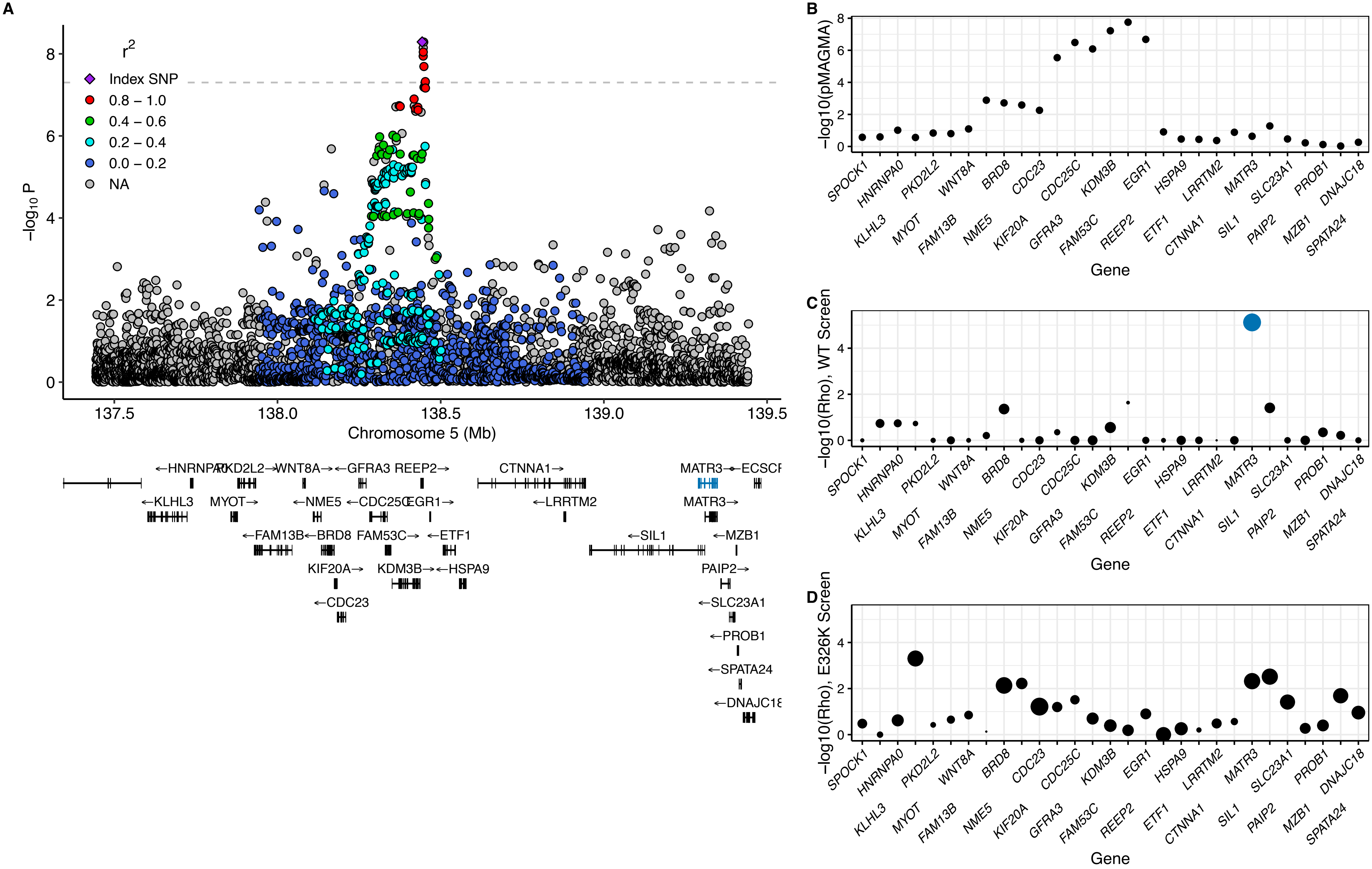

### Supplementary Figure 20: PD GWAS and GCase activity screen results for *MBOAT1* locus (locus #51)

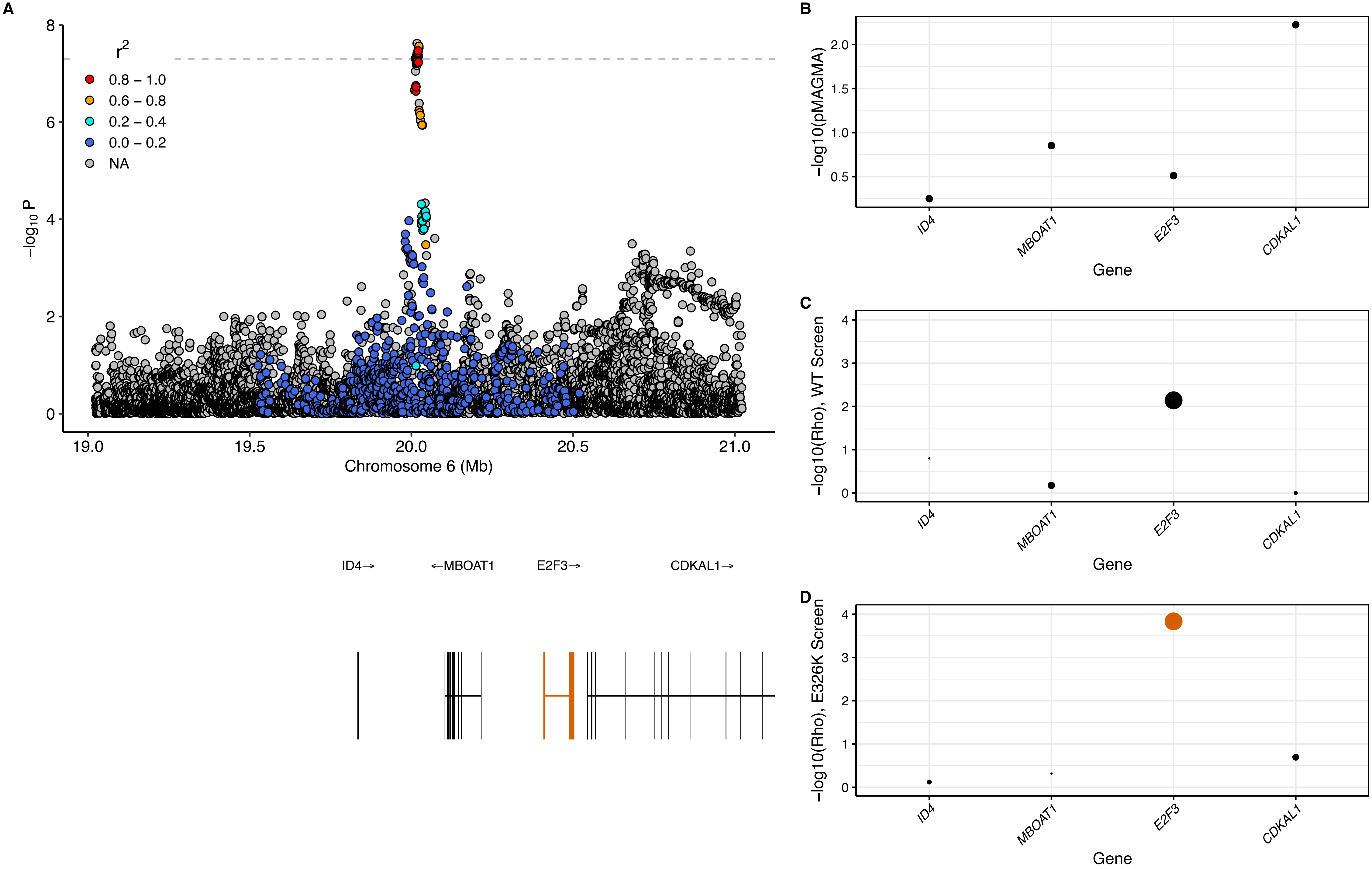

### Supplementary Figure 21: PD GWAS and GCase activity screen results for *DYNC1I1* locus (locus #60)

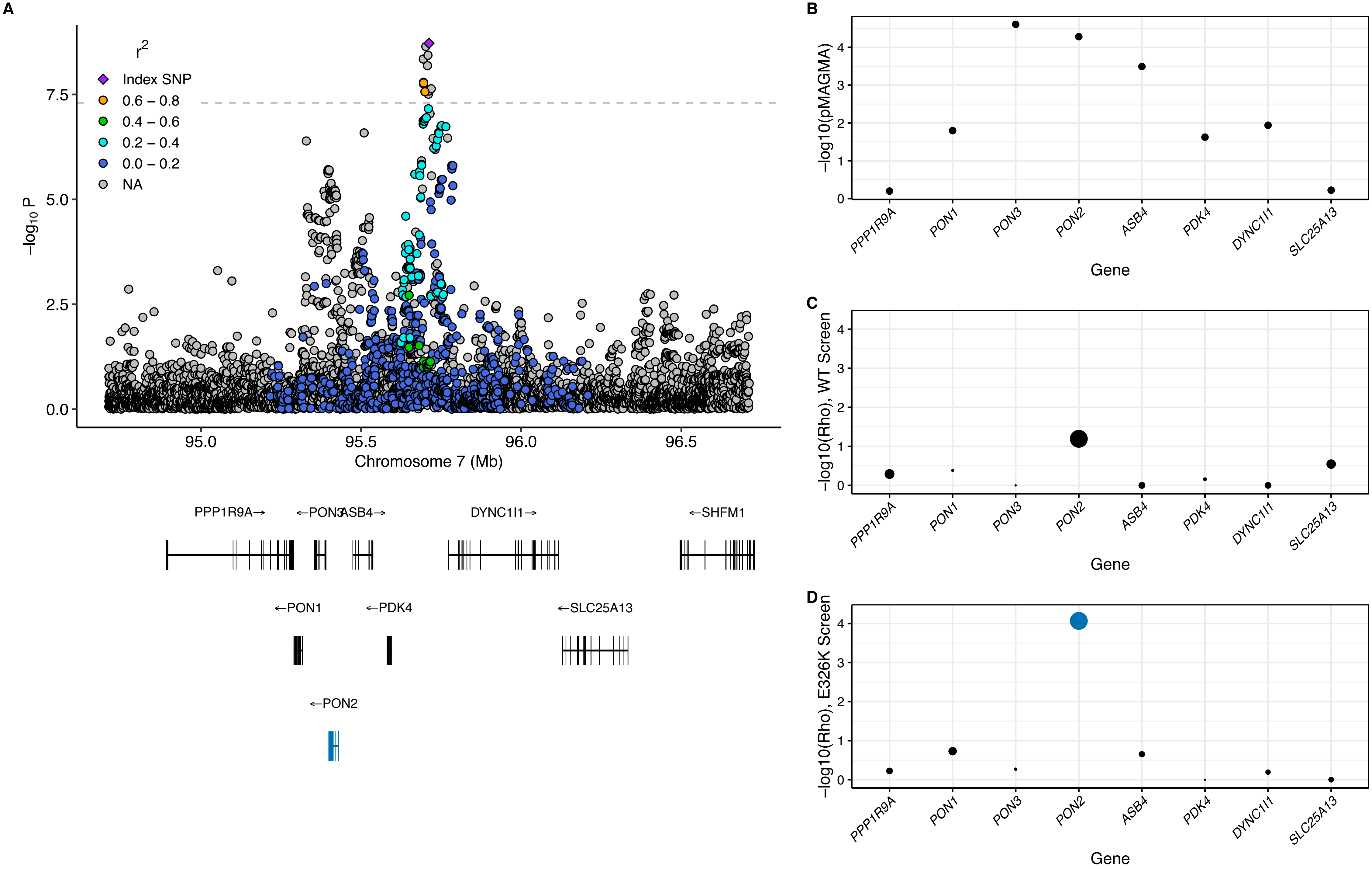

### Supplementary Figure 22: PD GWAS and GCase activity screen results for *NYAP1* locus (locus #61)

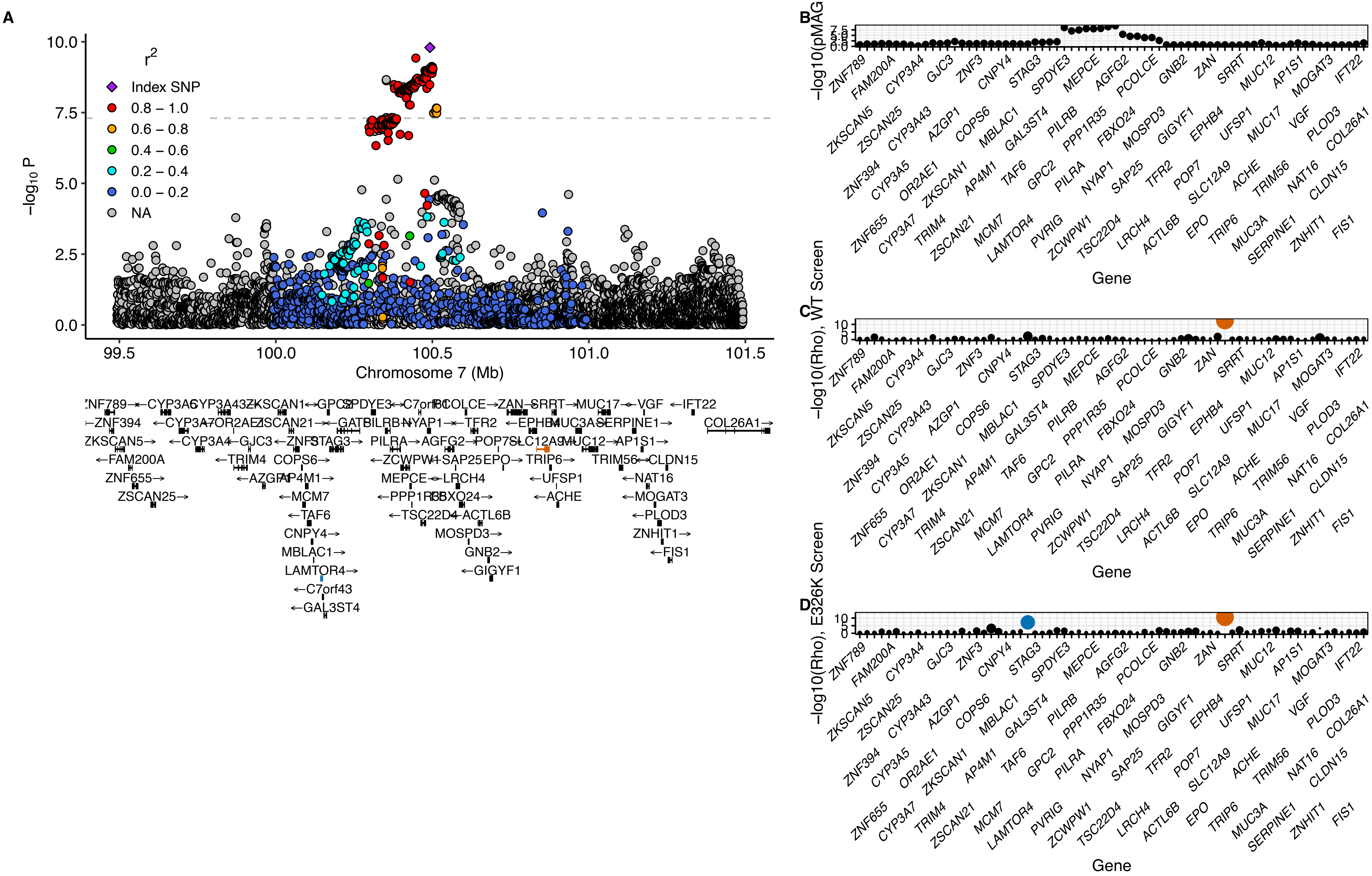

### Supplementary Figure 23: PD GWAS and GCase activity screen results for *PRAG1* locus (locus #64)

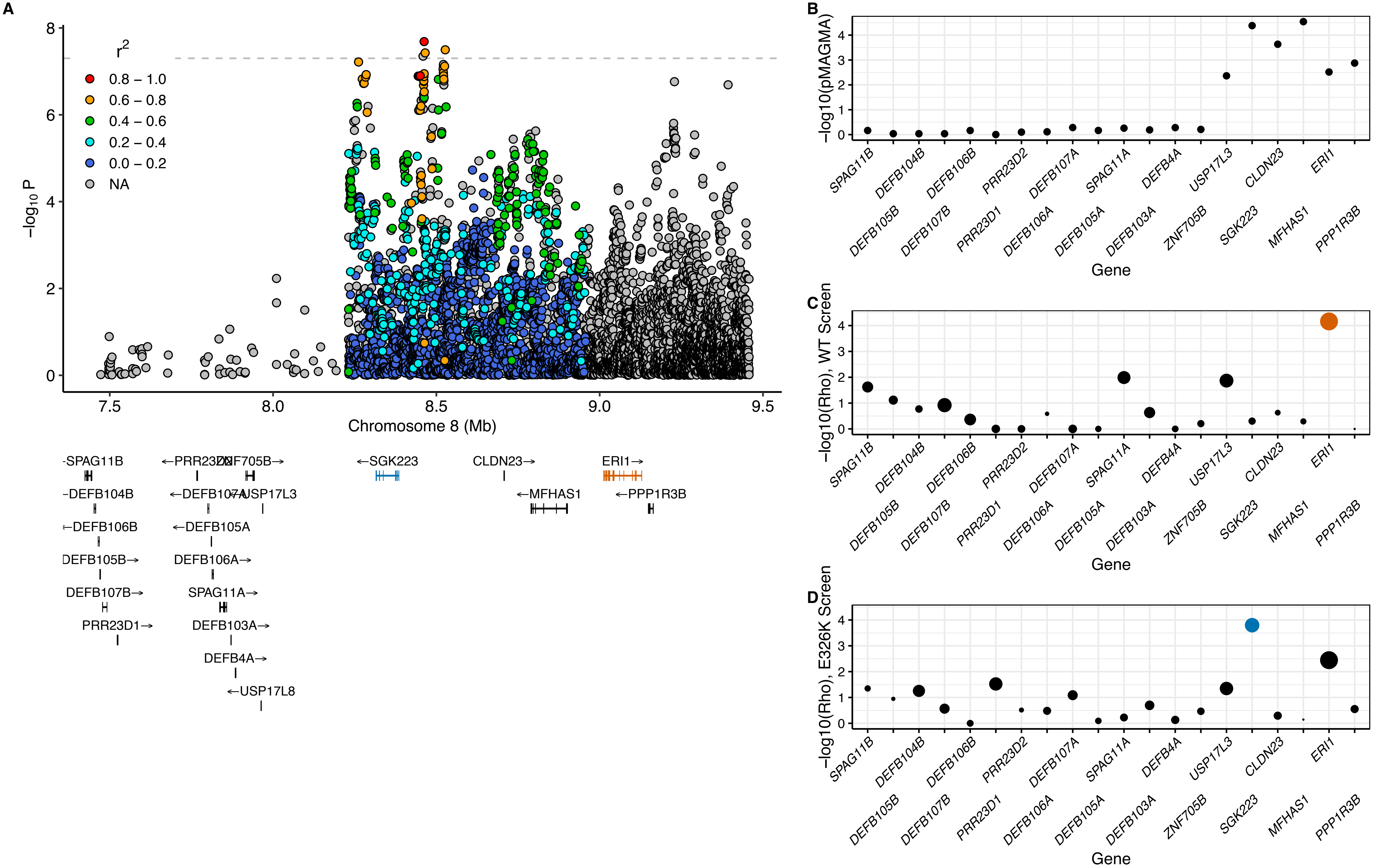

### Supplementary Figure 24: PD GWAS and GCase activity screen results for *CTSB* locus (locus #65)

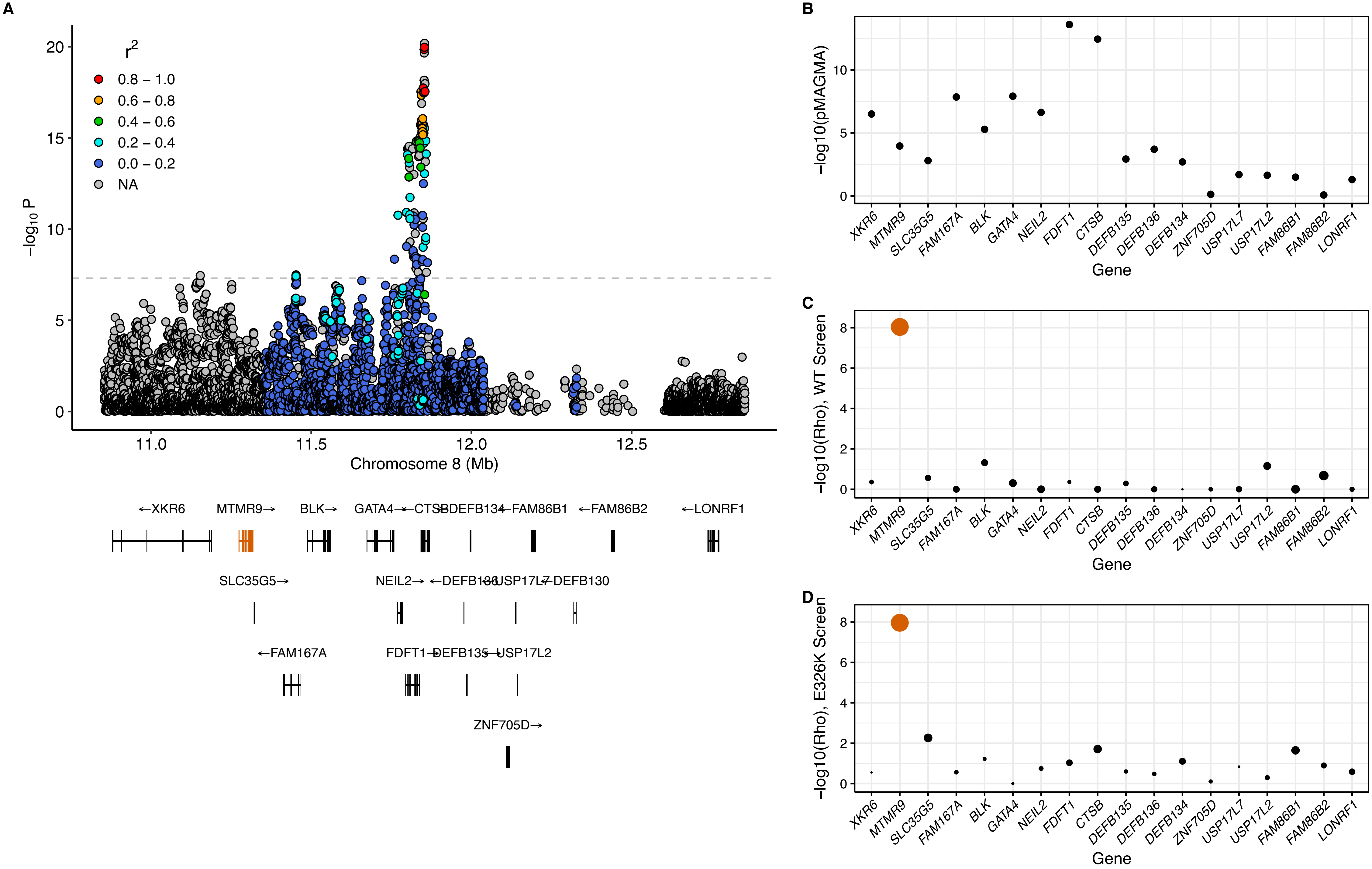

### Supplementary Figure 25: PD GWAS and GCase activity screen results for *FGF20* locus (locus #66)

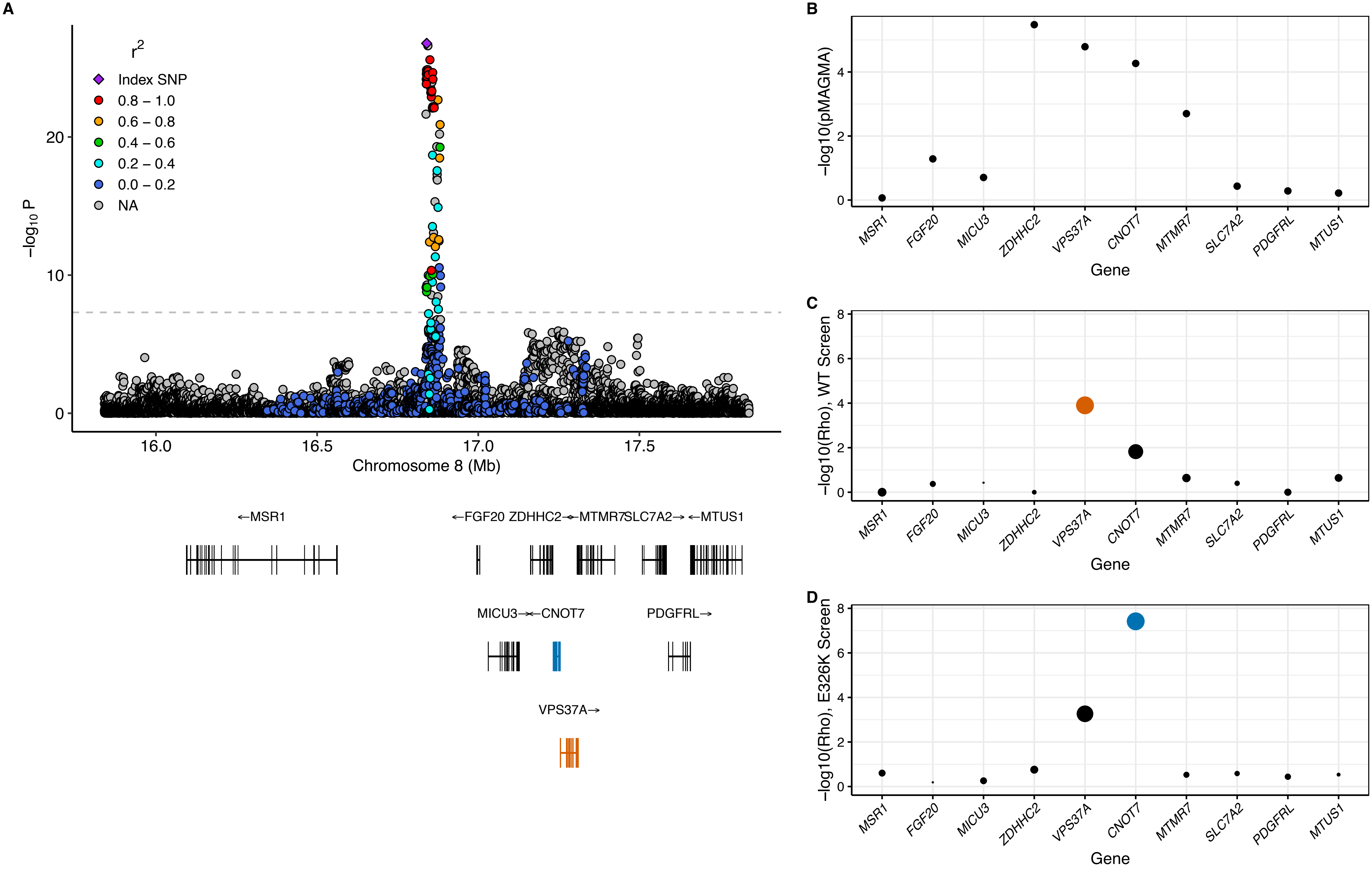

### Supplementary Figure 26: PD GWAS and GCase activity screen results for *SYBU* locus (locus #68)

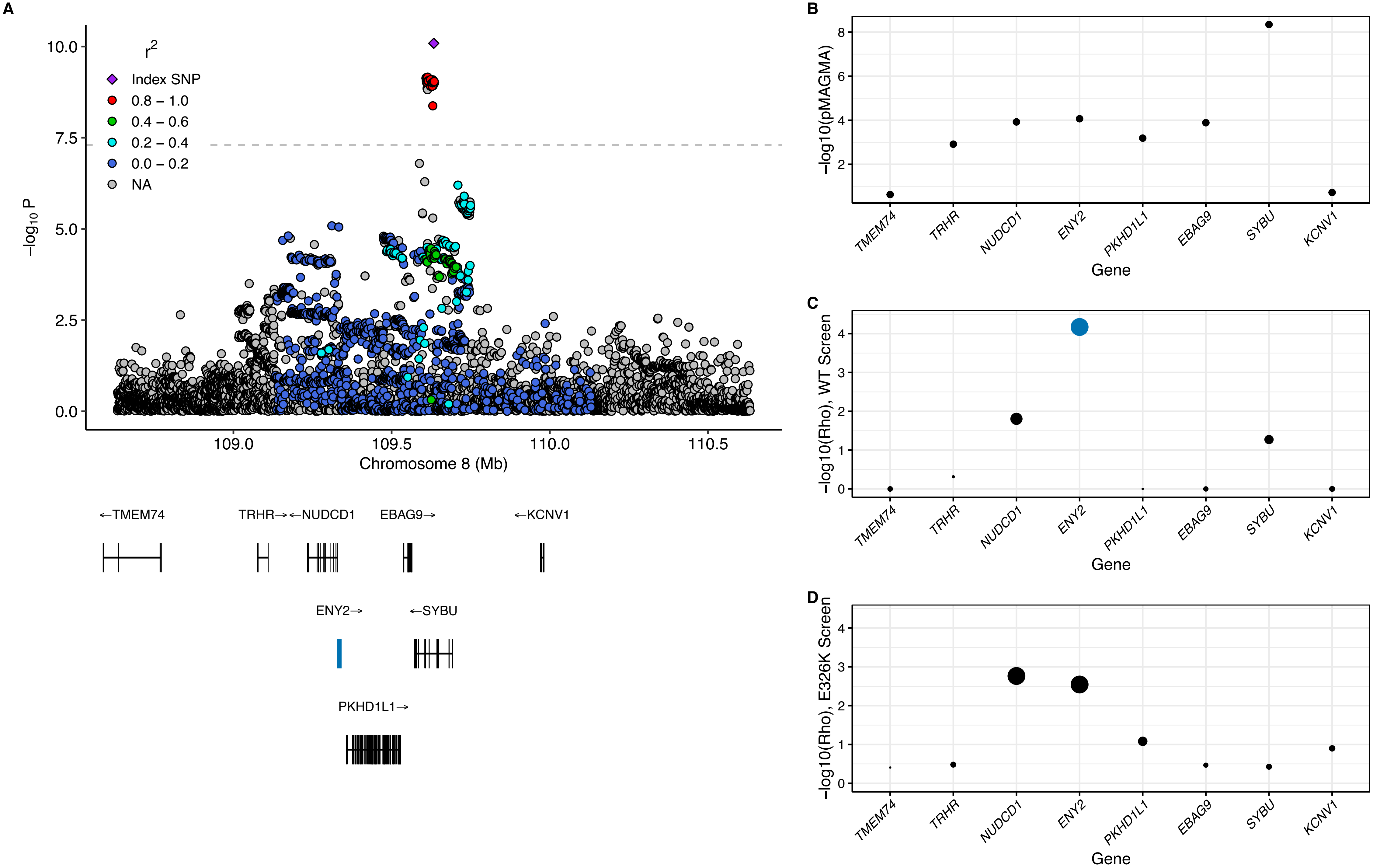

### Supplementary Figure 27: PD GWAS and GCase activity screen results for *PSD* locus (locus #73)

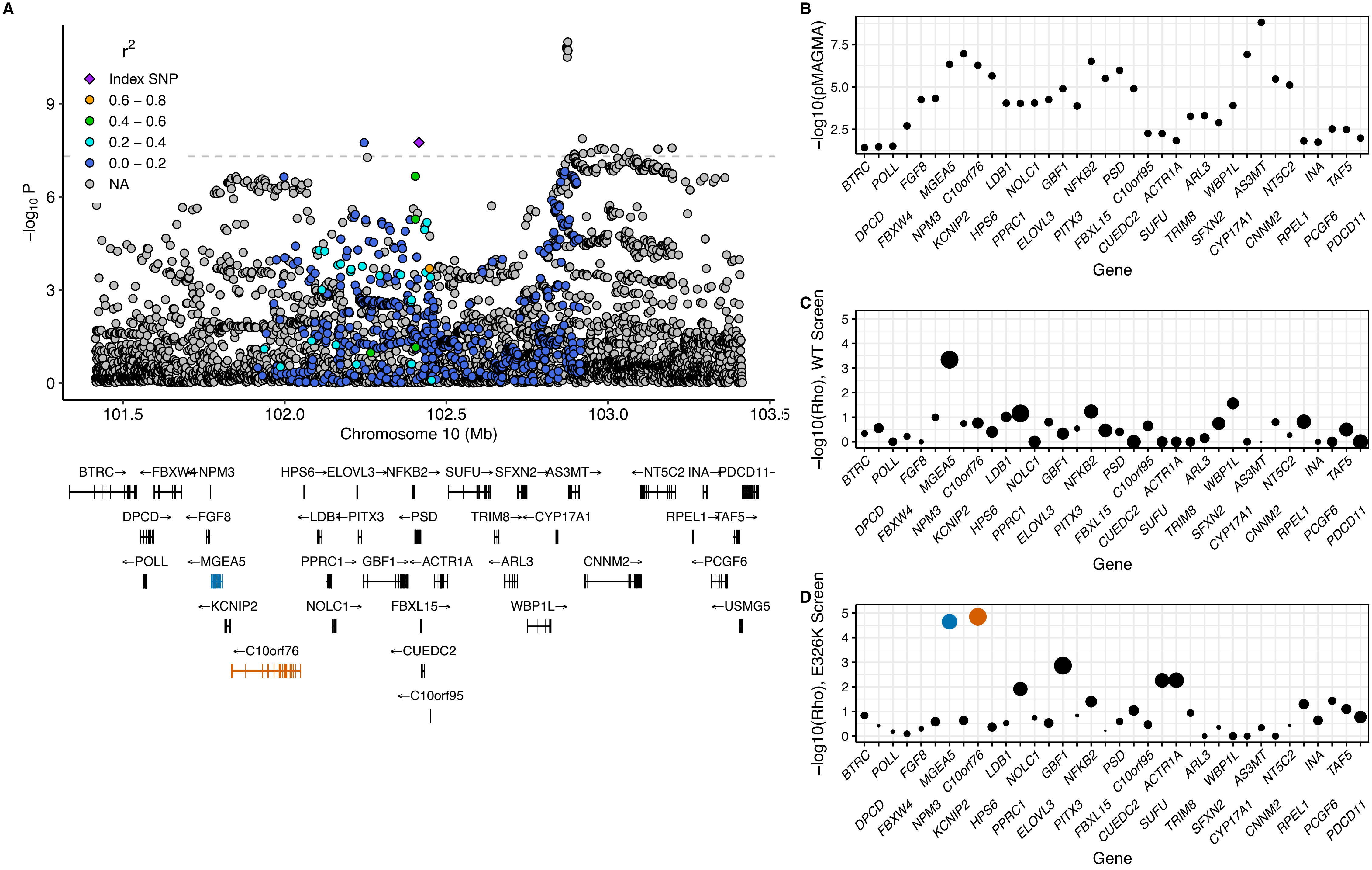

### Supplementary Figure 28: PD GWAS and GCase activity screen results for *AS3MT* locus (locus #74)

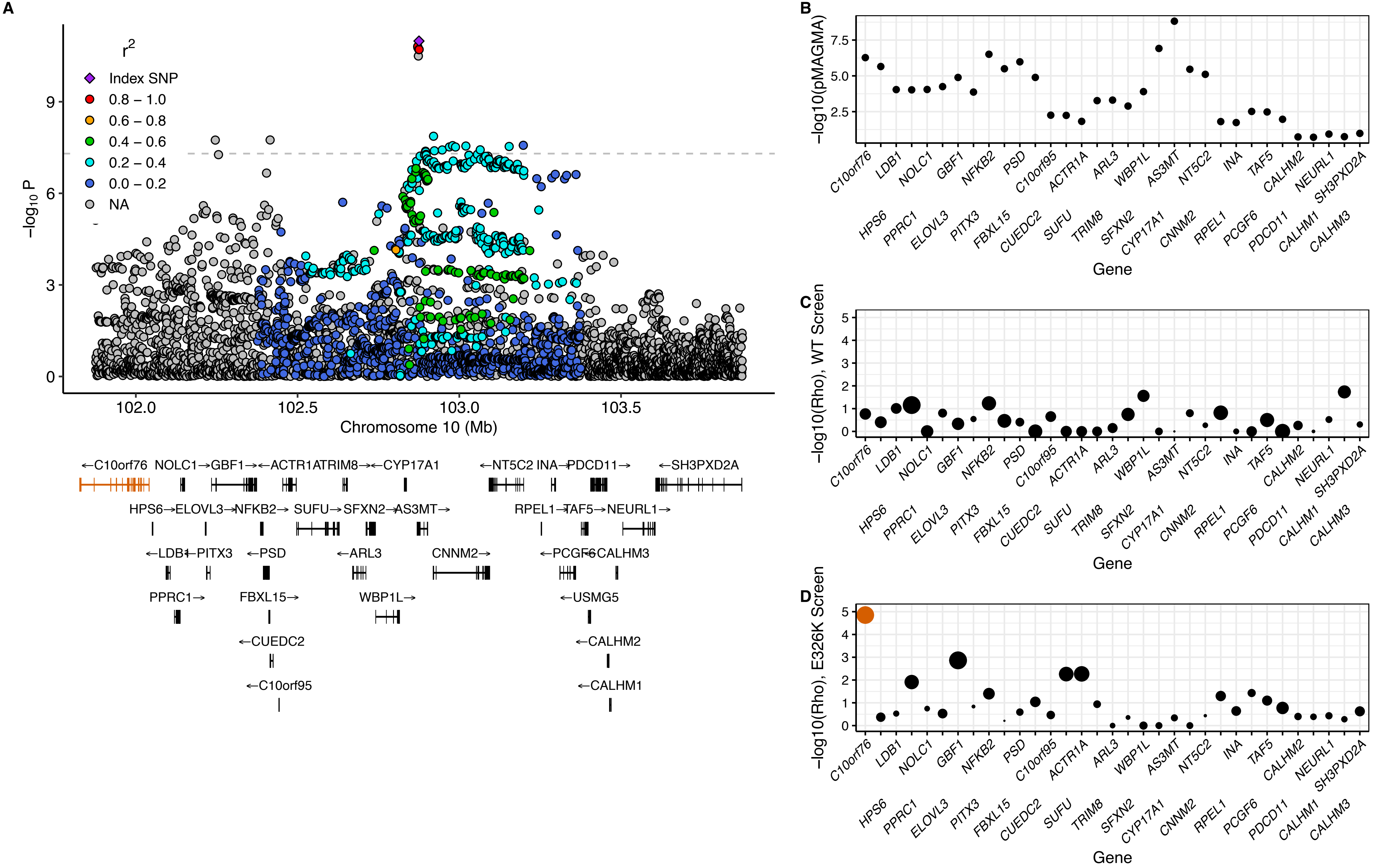

### Supplementary Figure 29: PD GWAS and GCase activity screen results for *BAG3, CASC2* locus (locus #75)

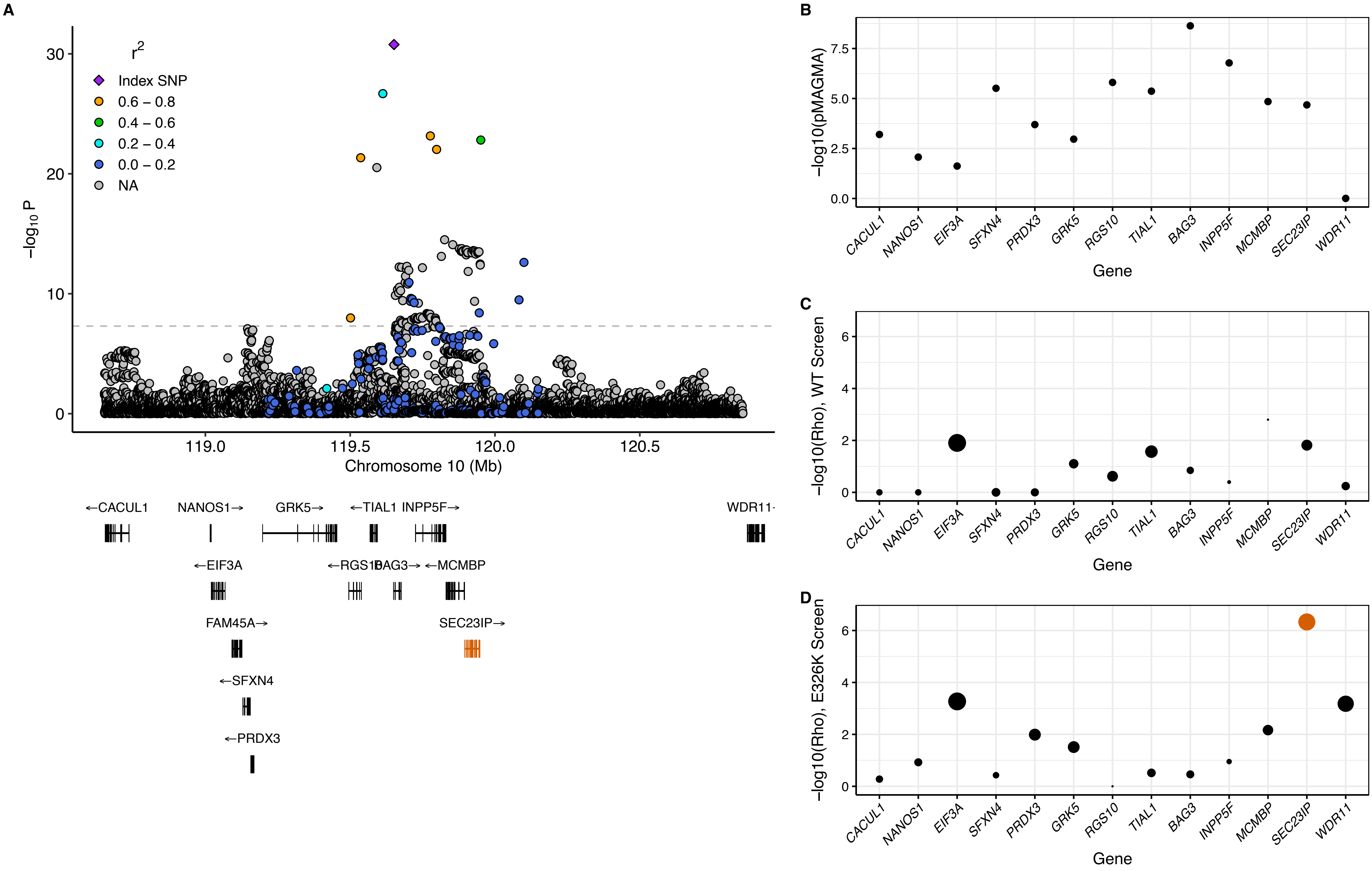

### Supplementary Figure 30: PD GWAS and GCase activity screen results for *ZW10* locus (locus #77)

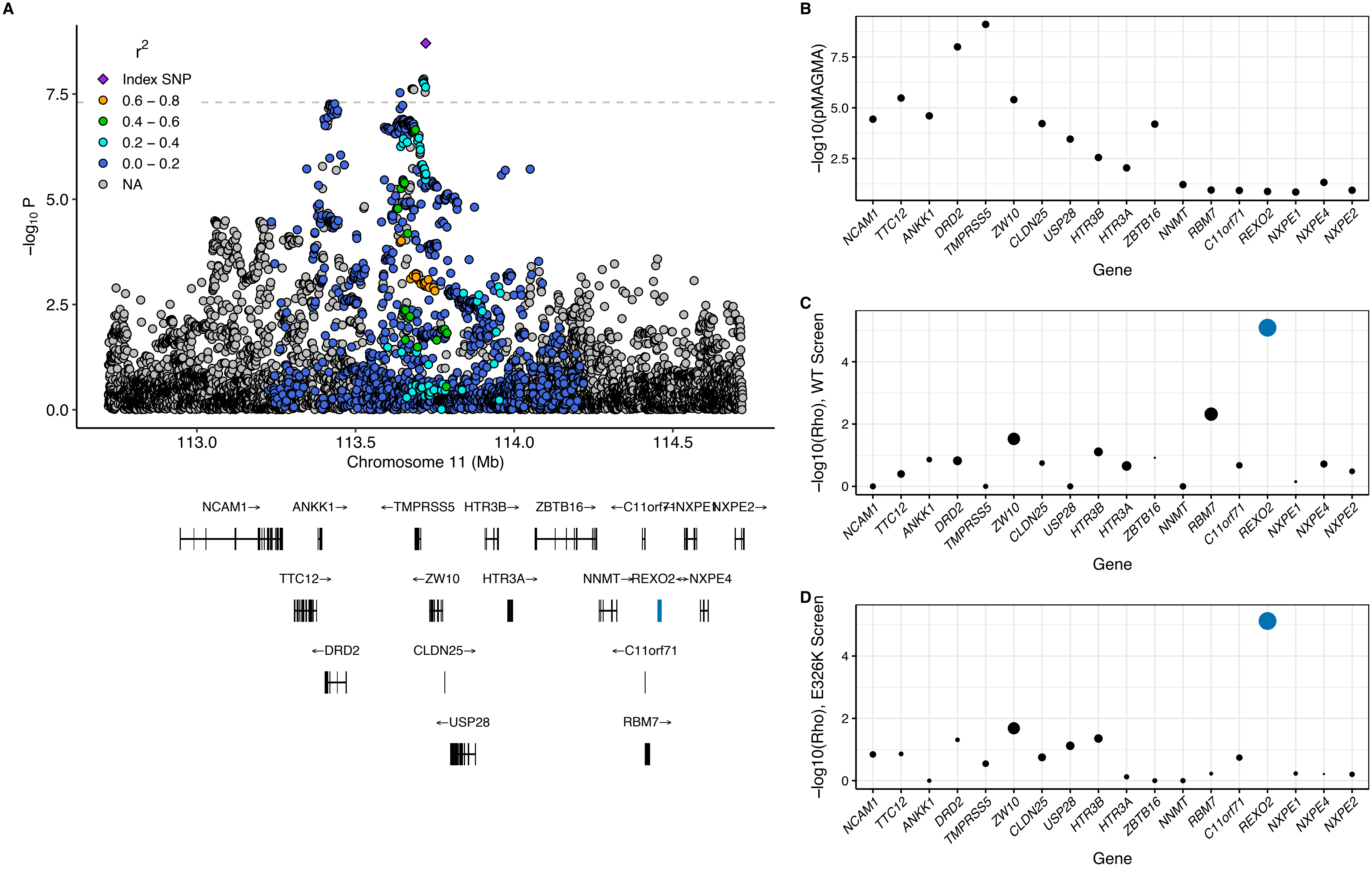

### Supplementary Figure 31: PD GWAS and GCase activity screen results for *WNK1* locus (locus #79)

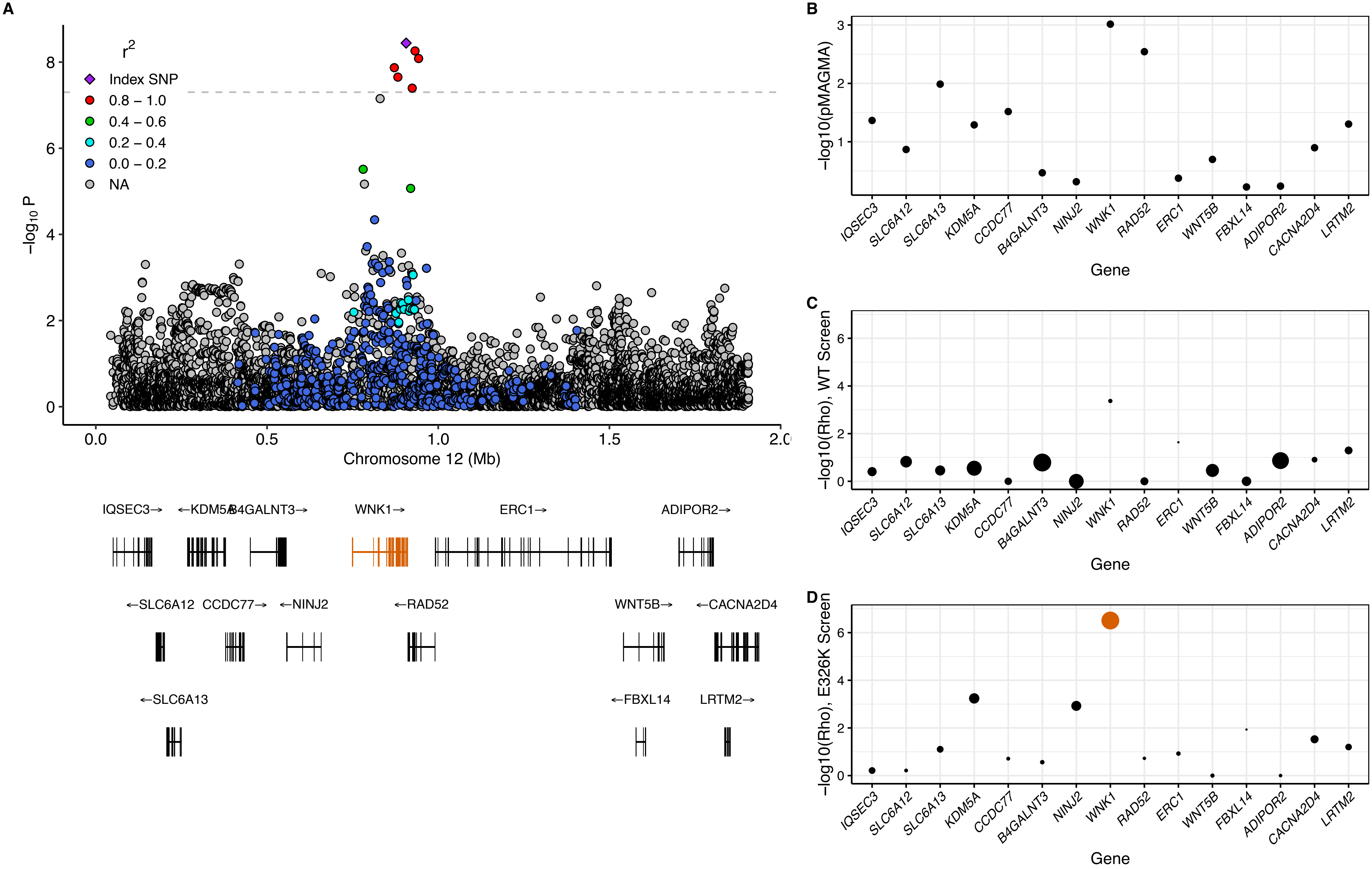

### Supplementary Figure 32: PD GWAS and GCase activity screen results for *KCNH3* locus (locus #82)

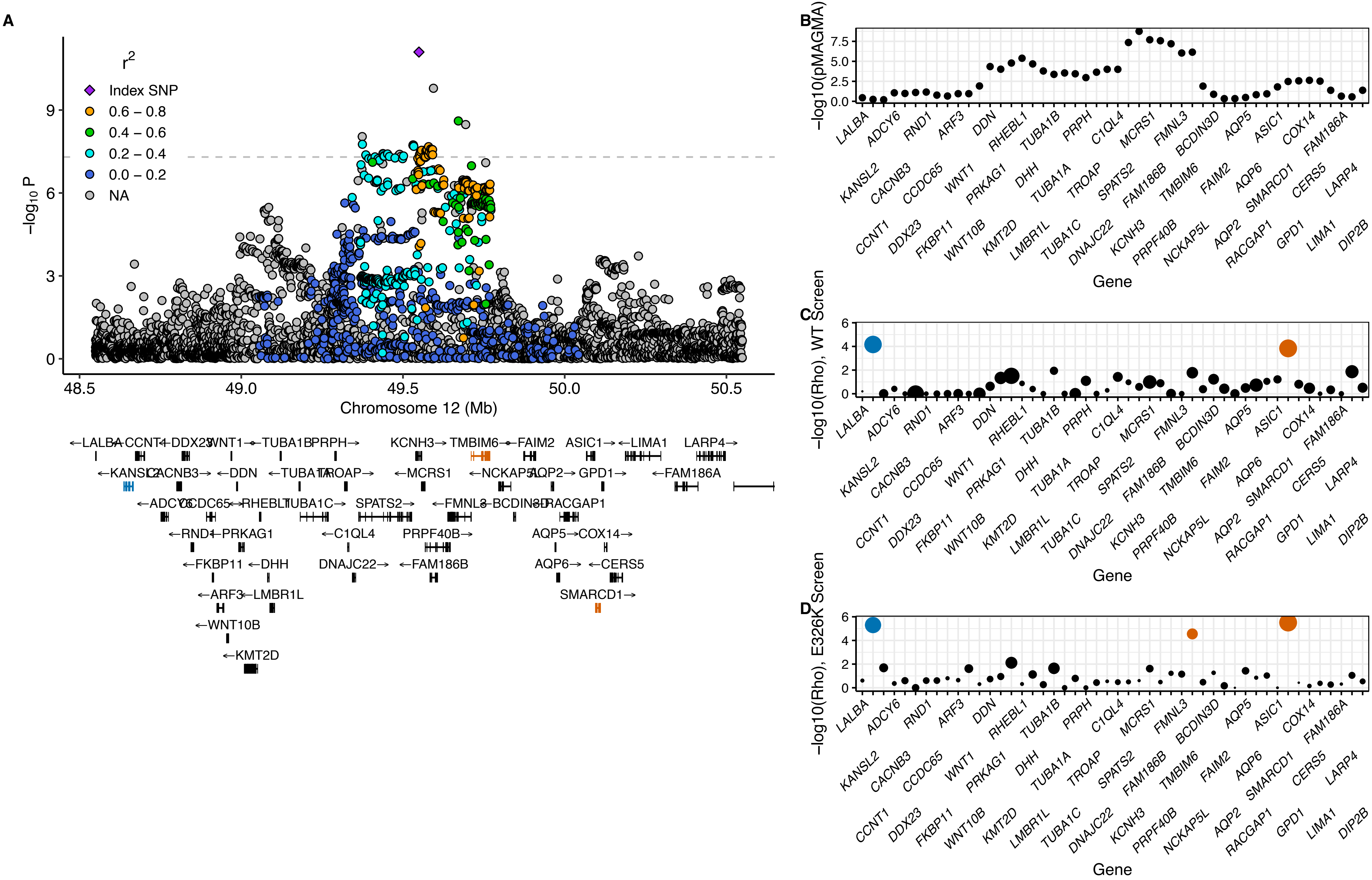

### Supplementary Figure 33: PD GWAS and GCase activity screen results for *RAB21* locus (locus #83)

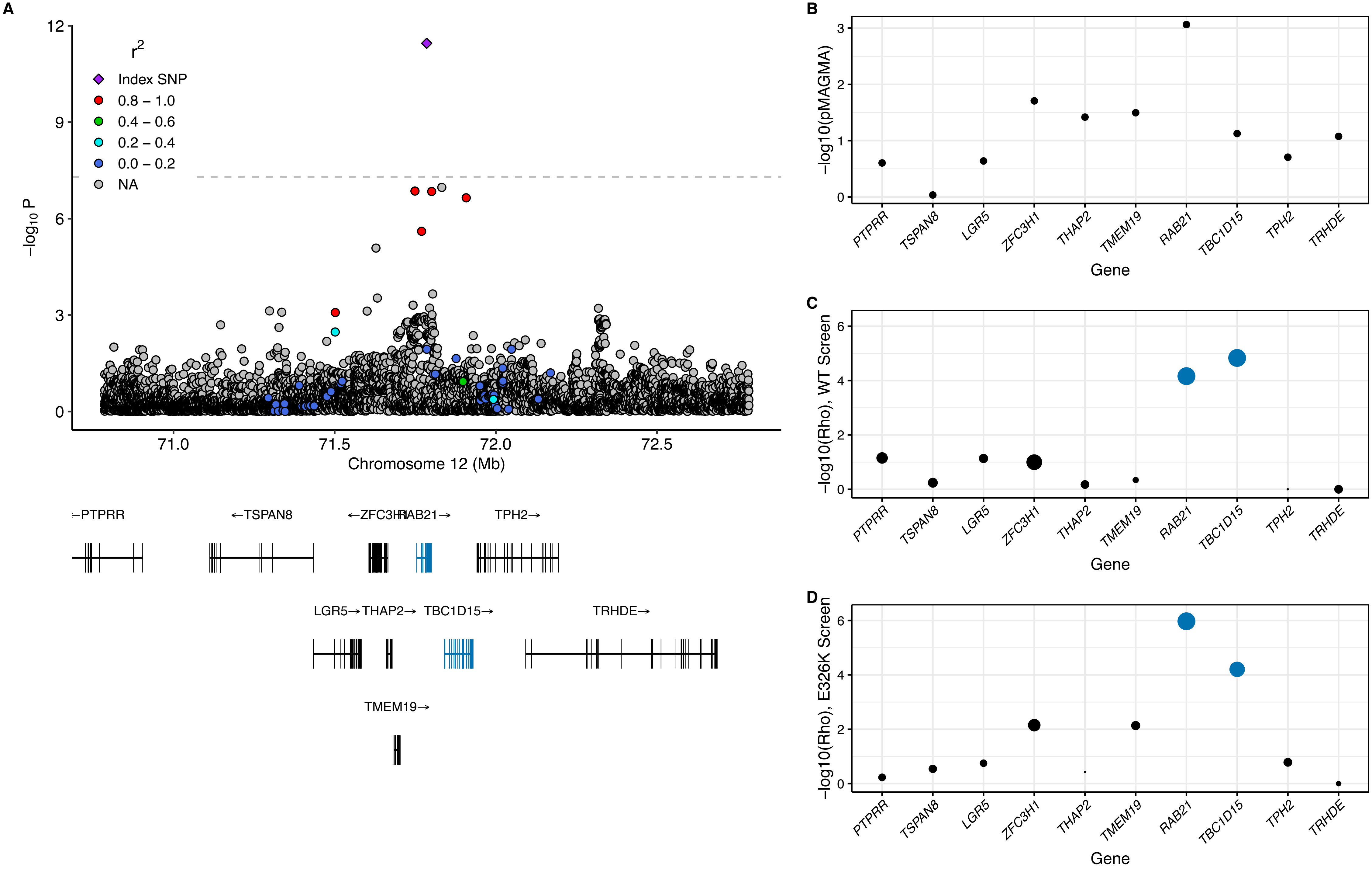

### Supplementary Figure 34: PD GWAS and GCase activity screen results for *ANO4* locus (locus #84)

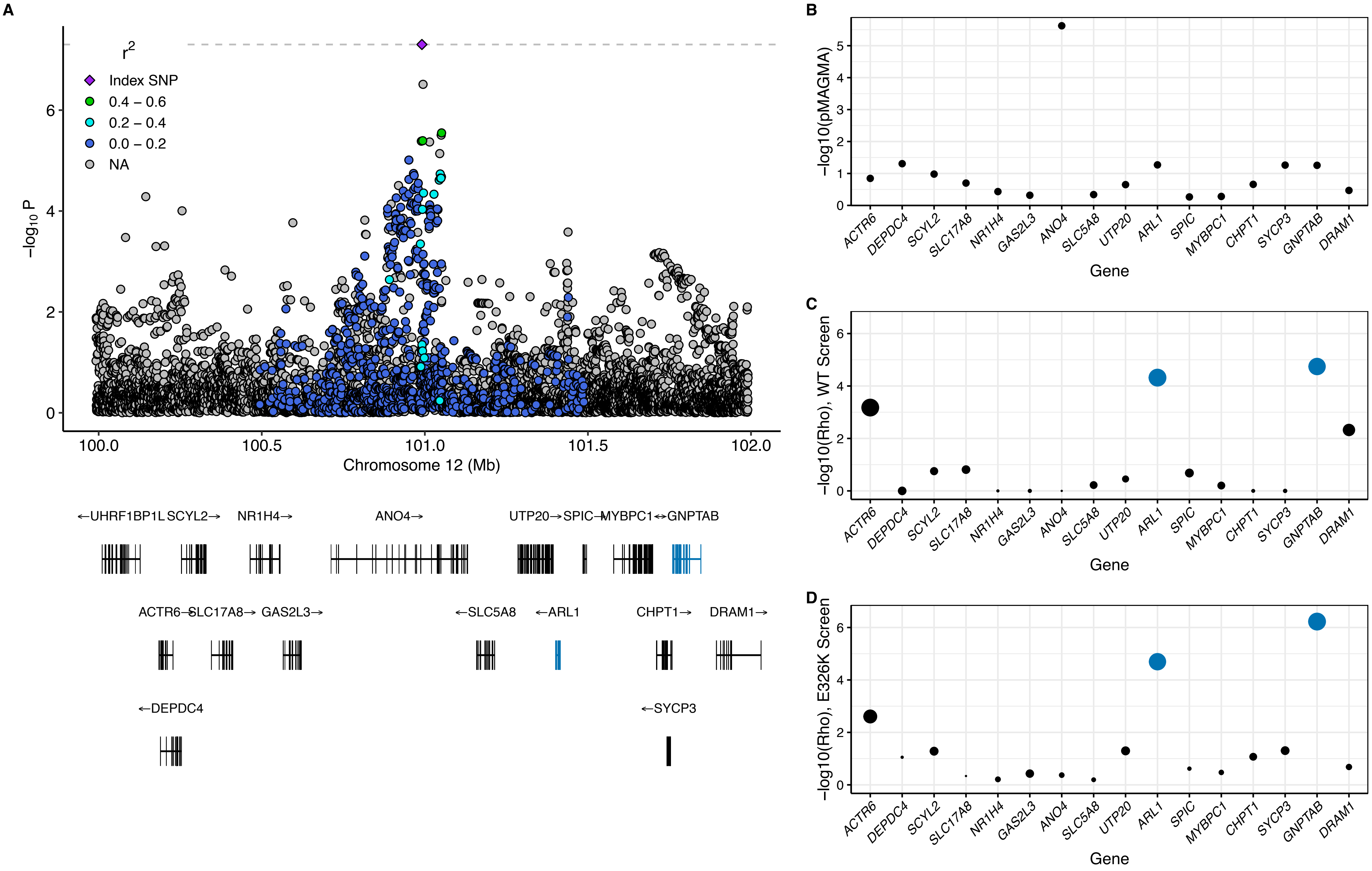

### Supplementary Figure 35: PD GWAS and GCase activity screen results for *MVK* locus (locus #86)

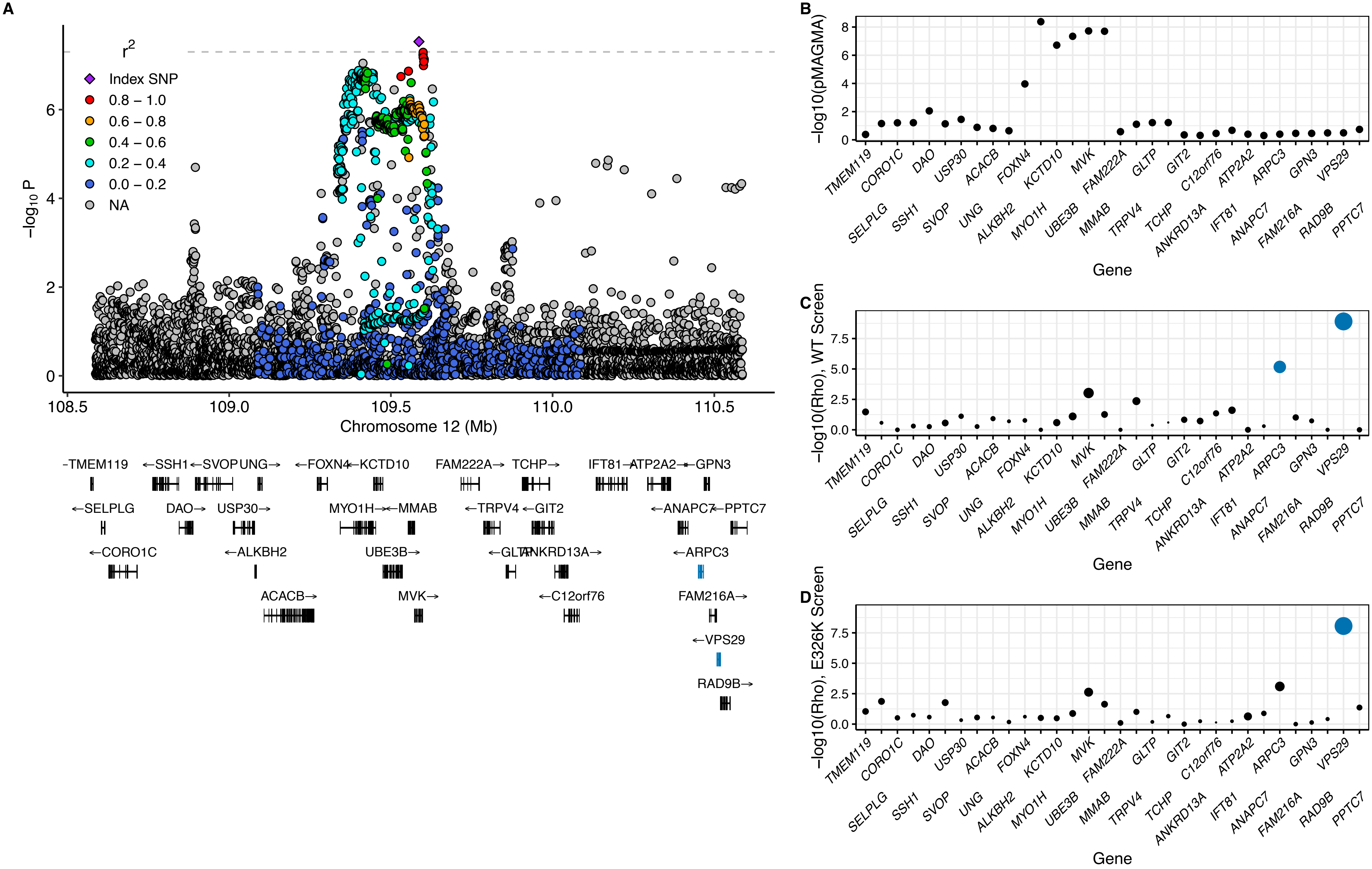

### Supplementary Figure 36: PD GWAS and GCase activity screen results for *HIP1R* locus (locus #87)

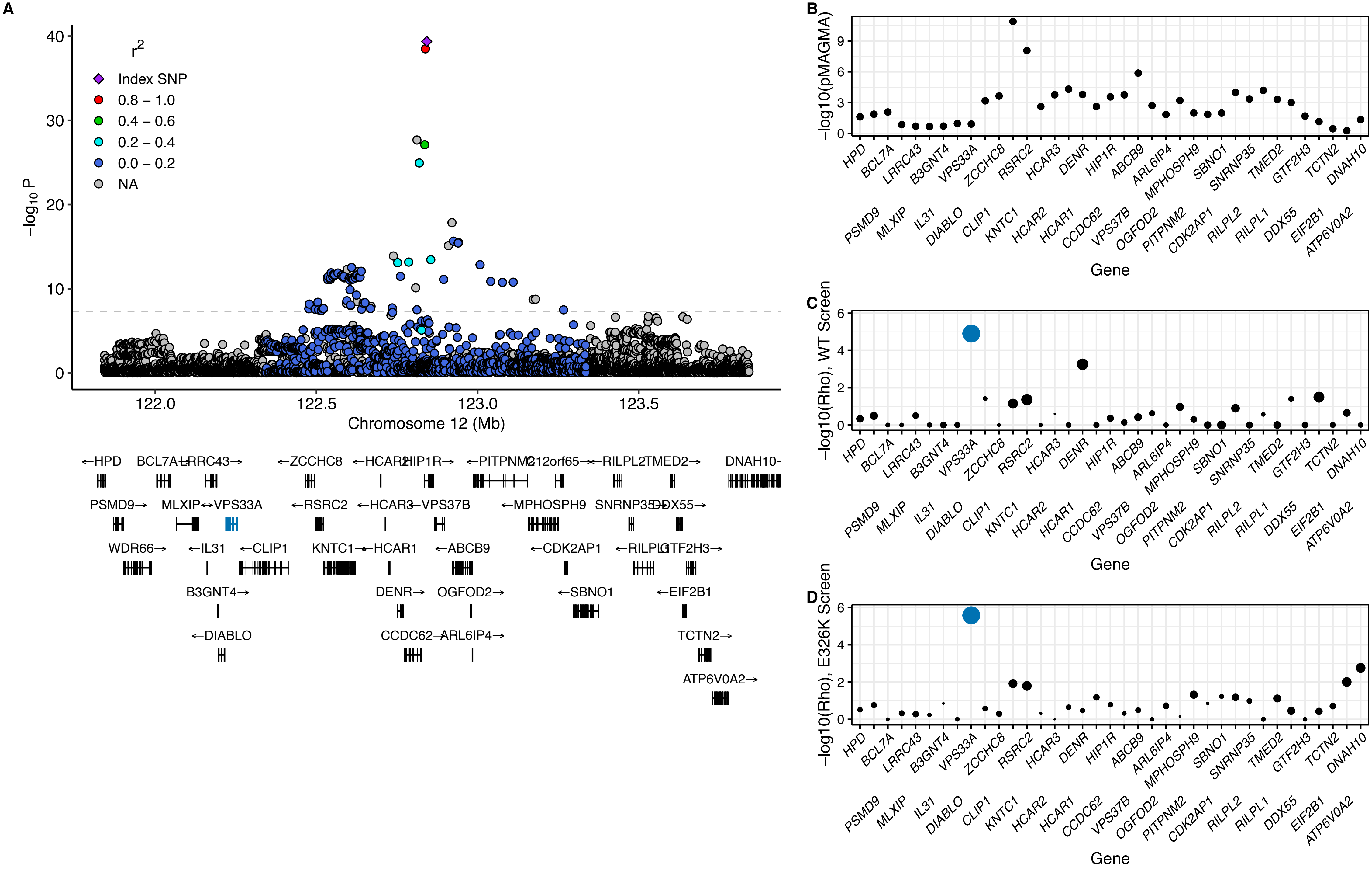

### Supplementary Figure 37: PD GWAS and GCase activity screen results for *GCH1* locus (locus #92)

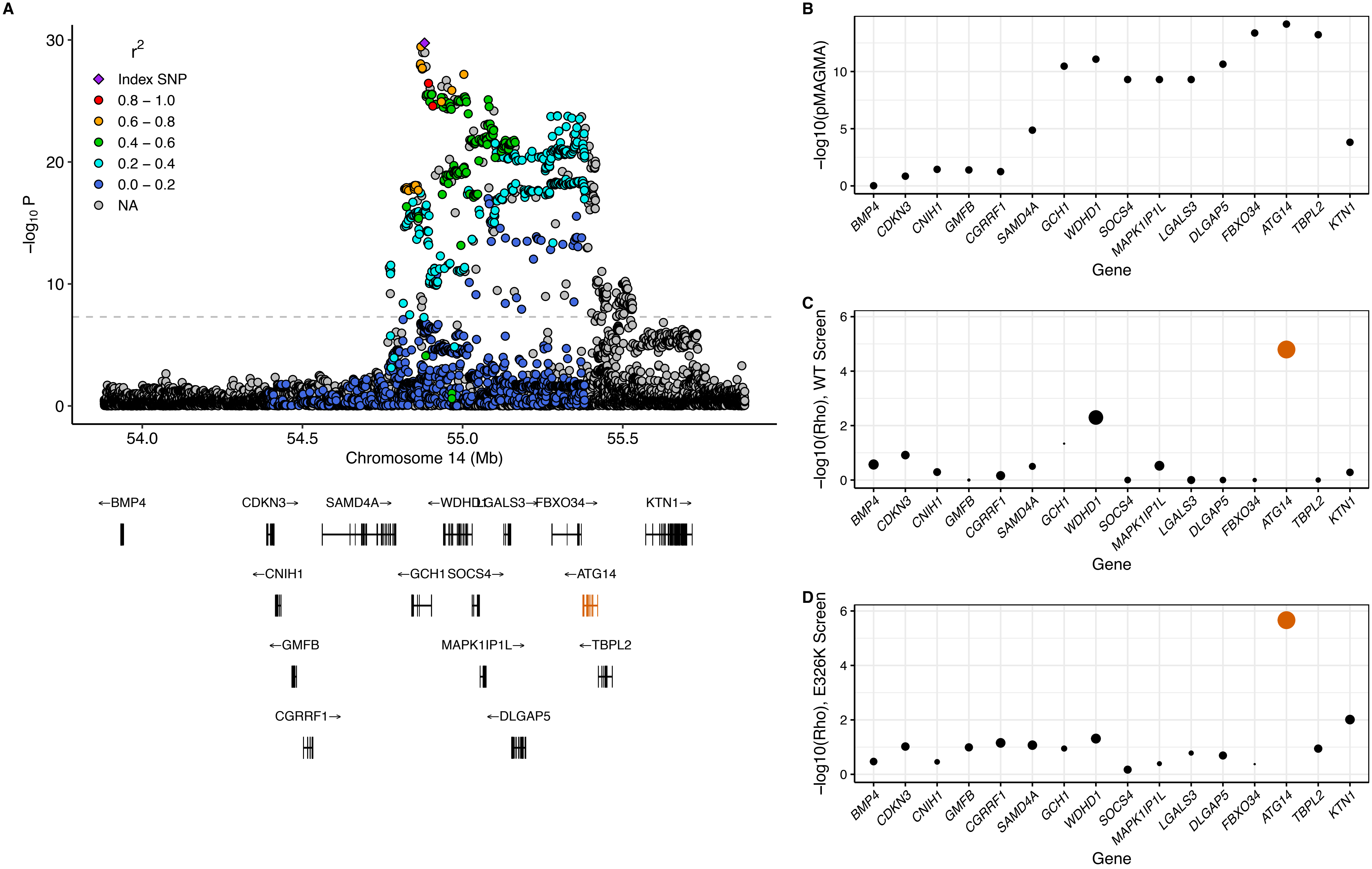

### Supplementary Figure 38: PD GWAS and GCase activity screen results for *ZNF609* locus (locus #97)

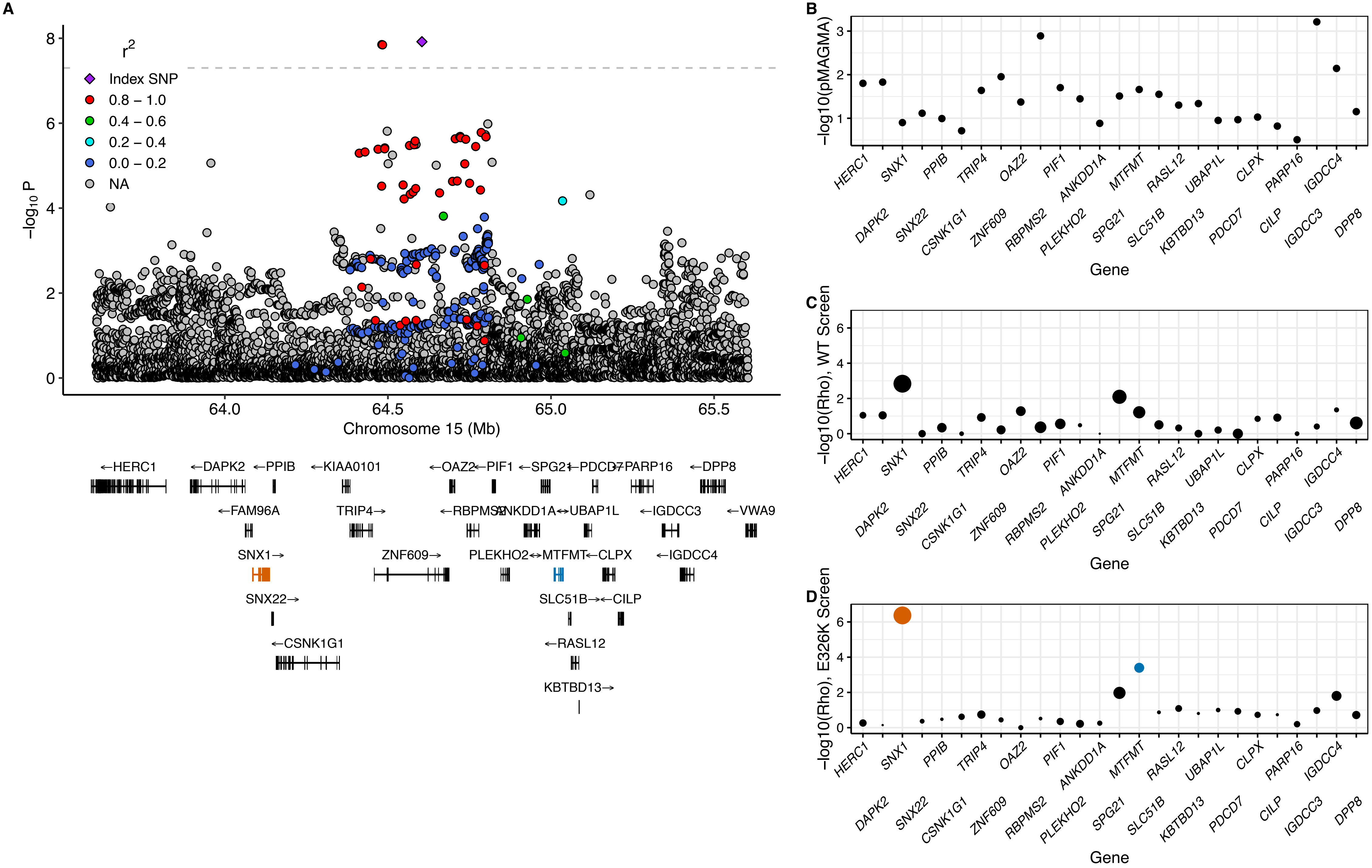

### Supplementary Figure 39: PD GWAS and GCase activity screen results for *CRAMP1* locus (locus #99)

**A**

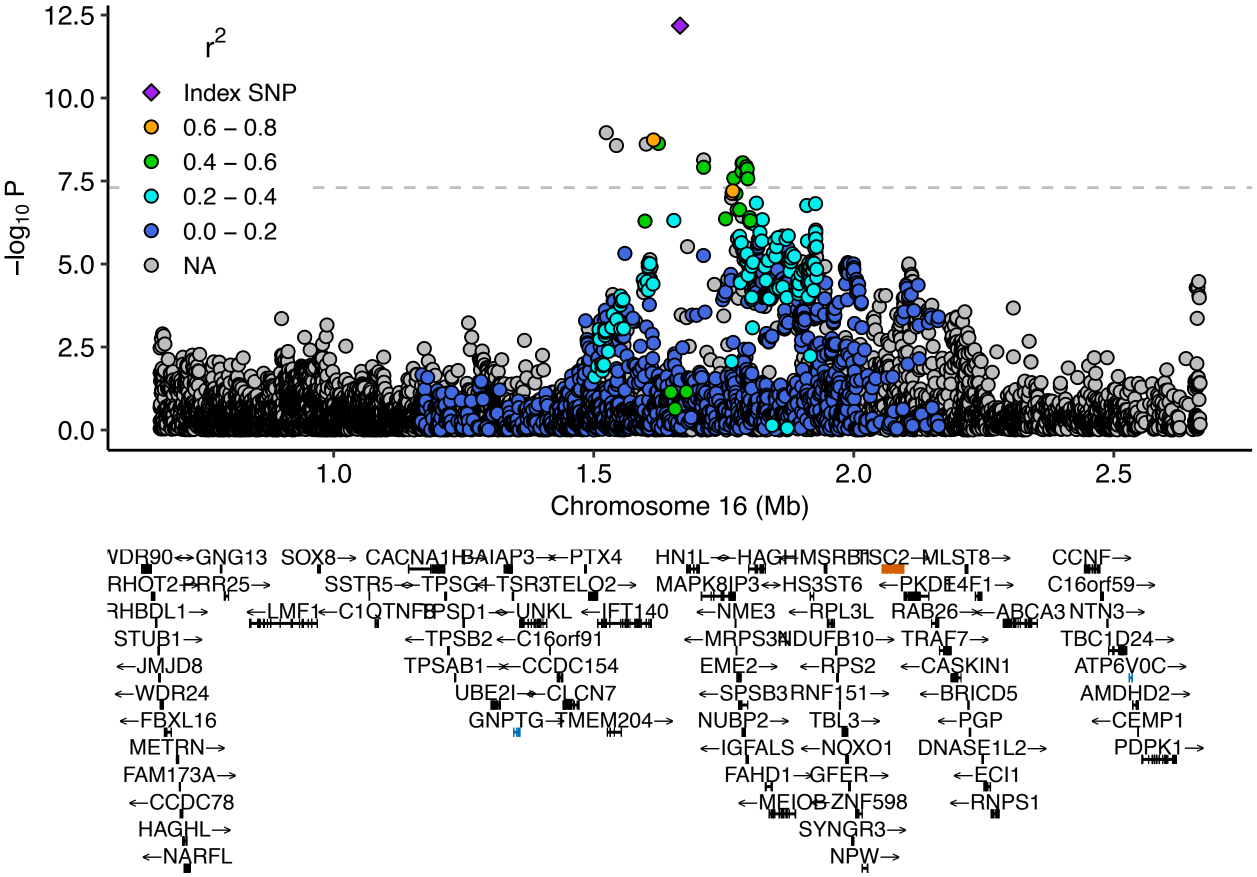


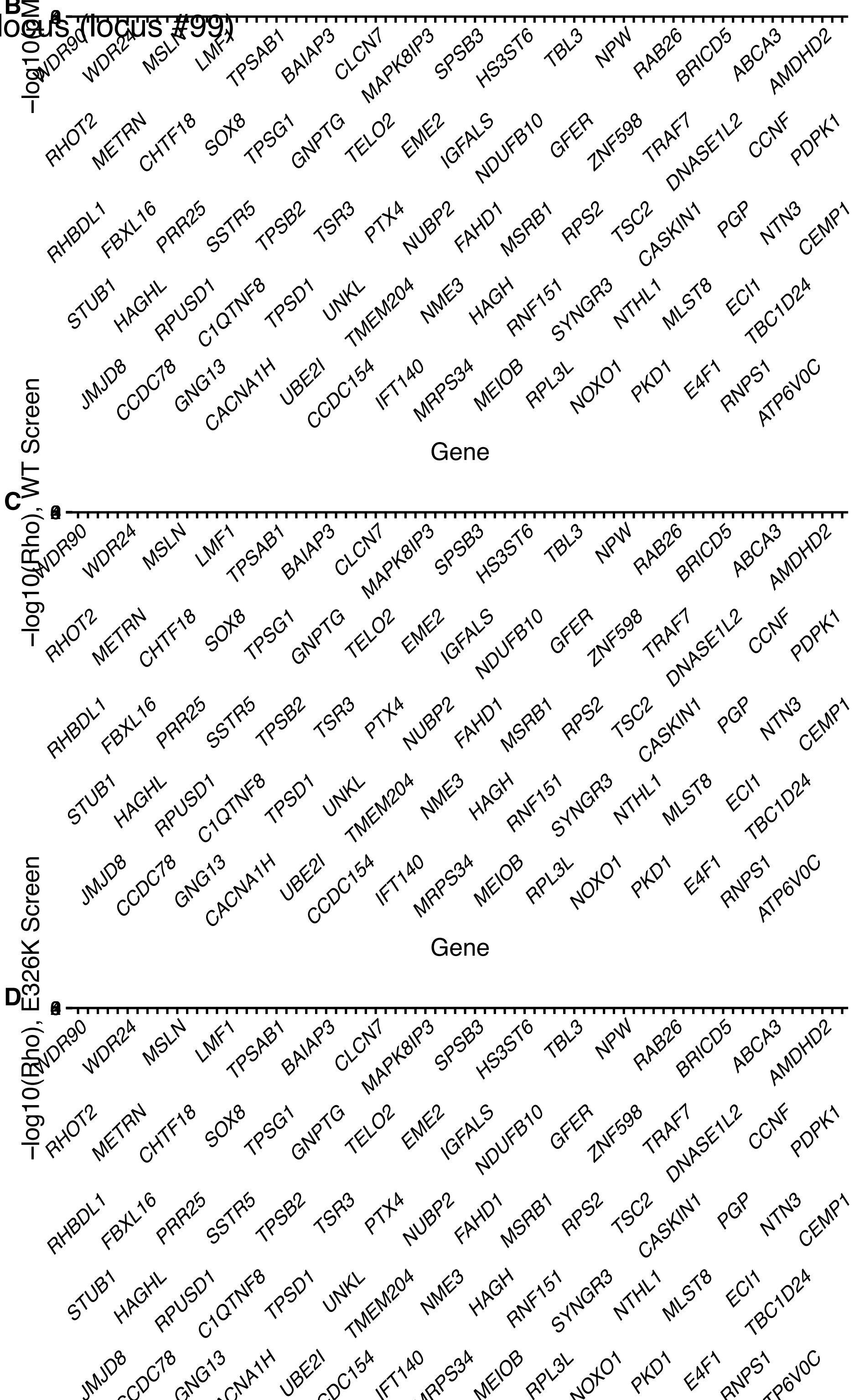

### Supplementary Figure 40: PD GWAS and GCase activity screen results for *SYT17* locus (locus #100)

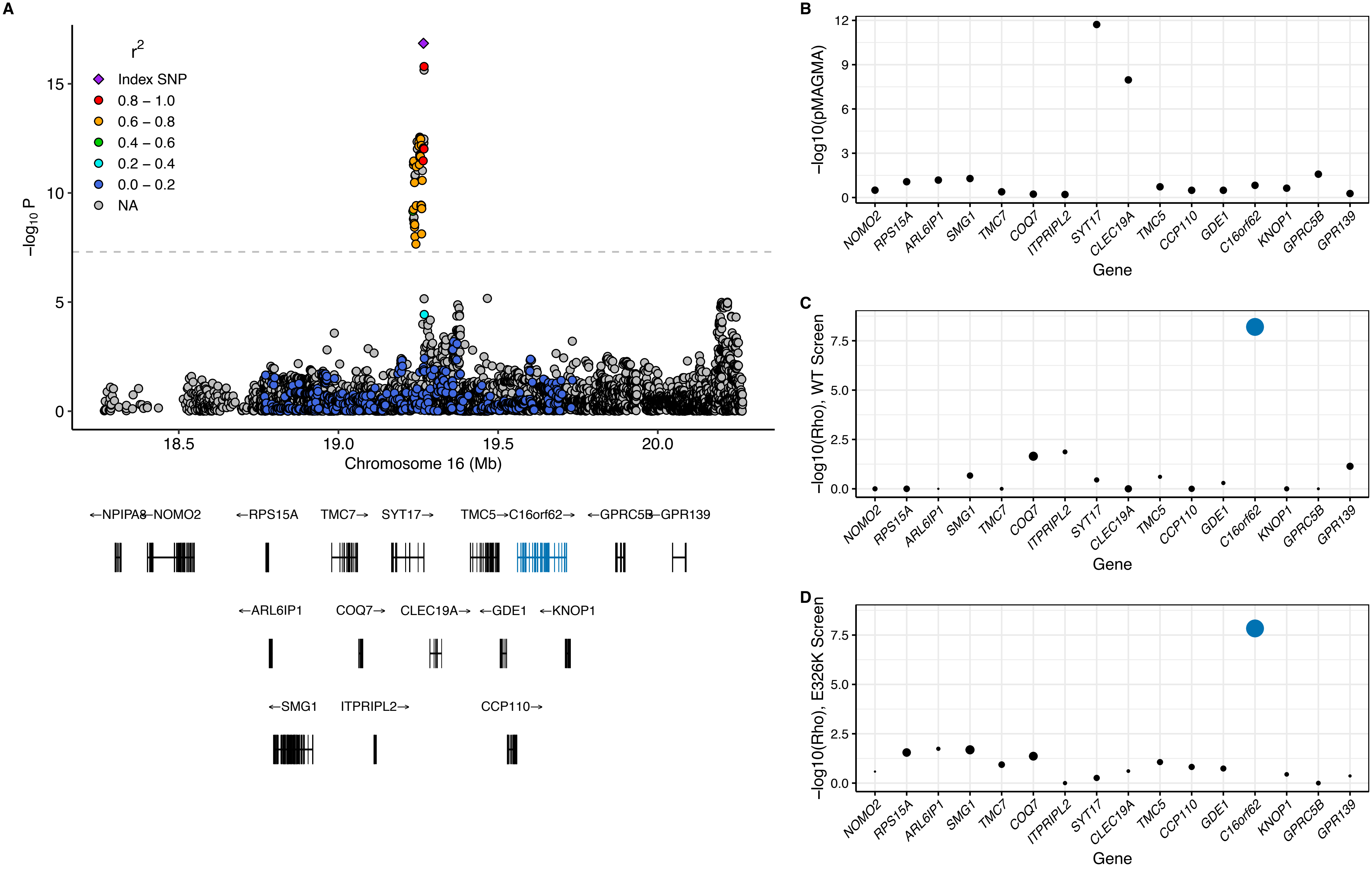

### Supplementary Figure 41: PD GWAS and GCase activity screen results for *ATP2A1* locus (locus #101)

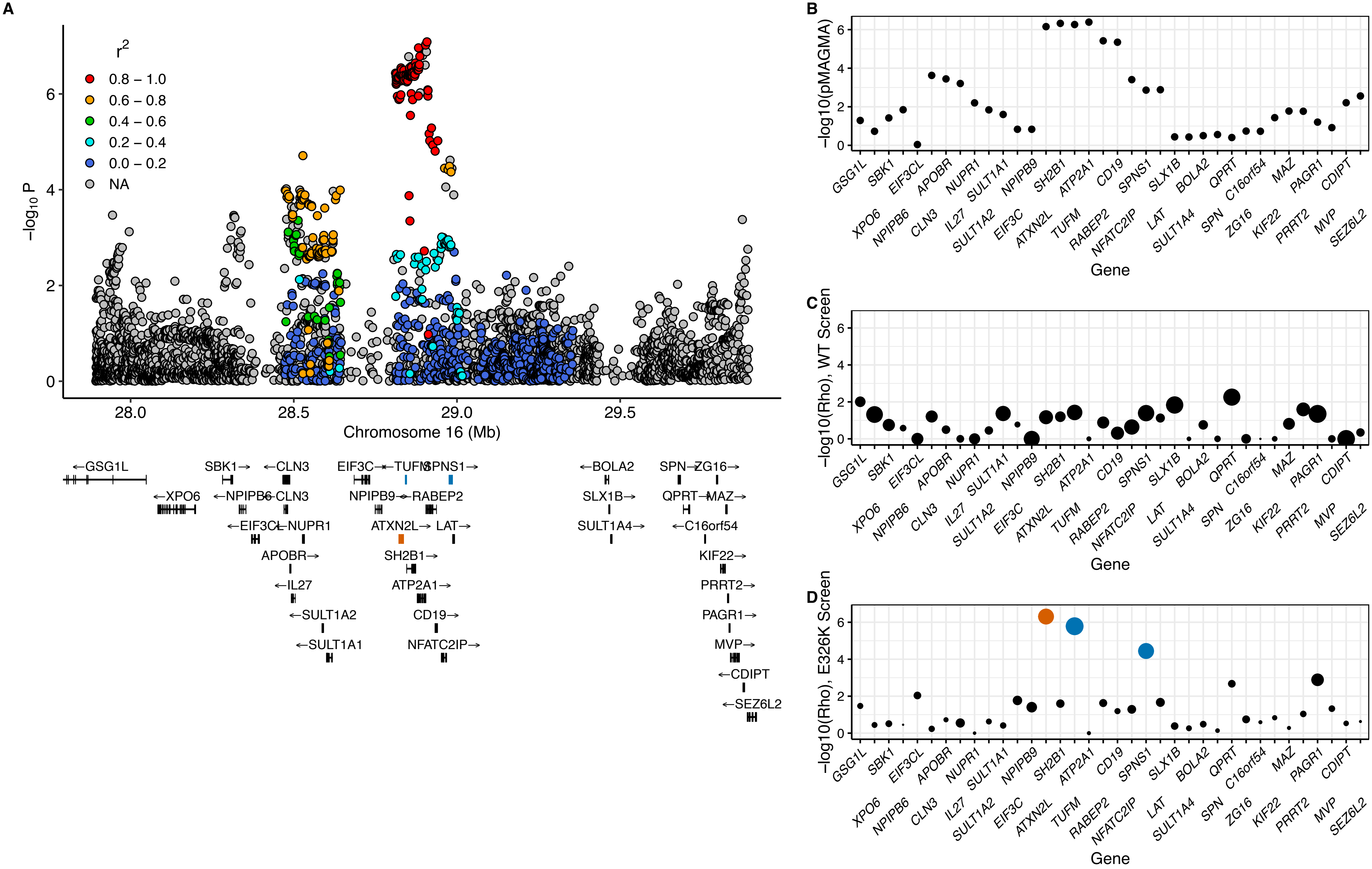

### Supplementary Figure 42: PD GWAS and GCase activity screen results for *CYLD* locus (locus #103)

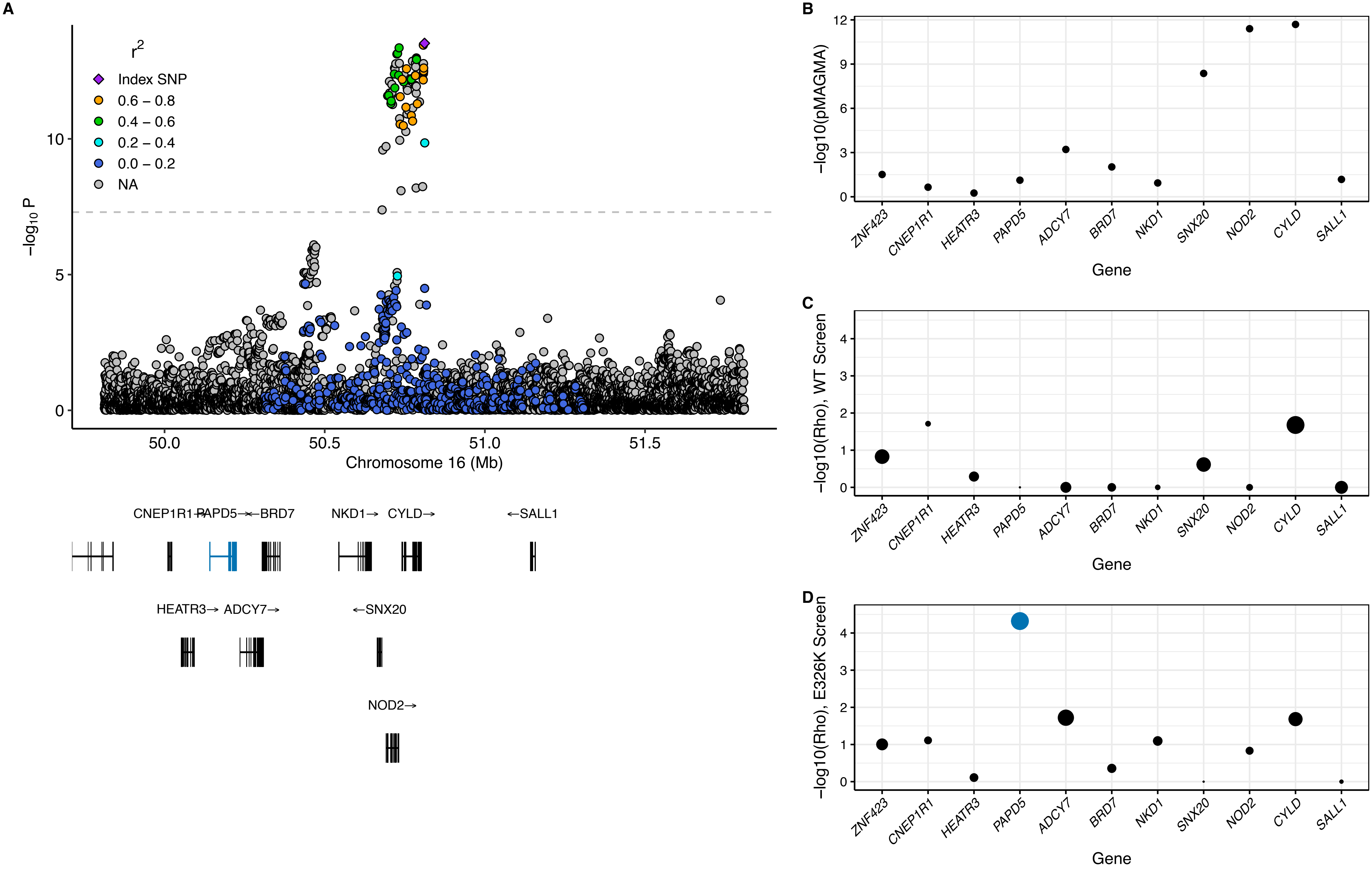

### Supplementary Figure 43: PD GWAS and GCase activity screen results for *TOX3* locus (locus #104)

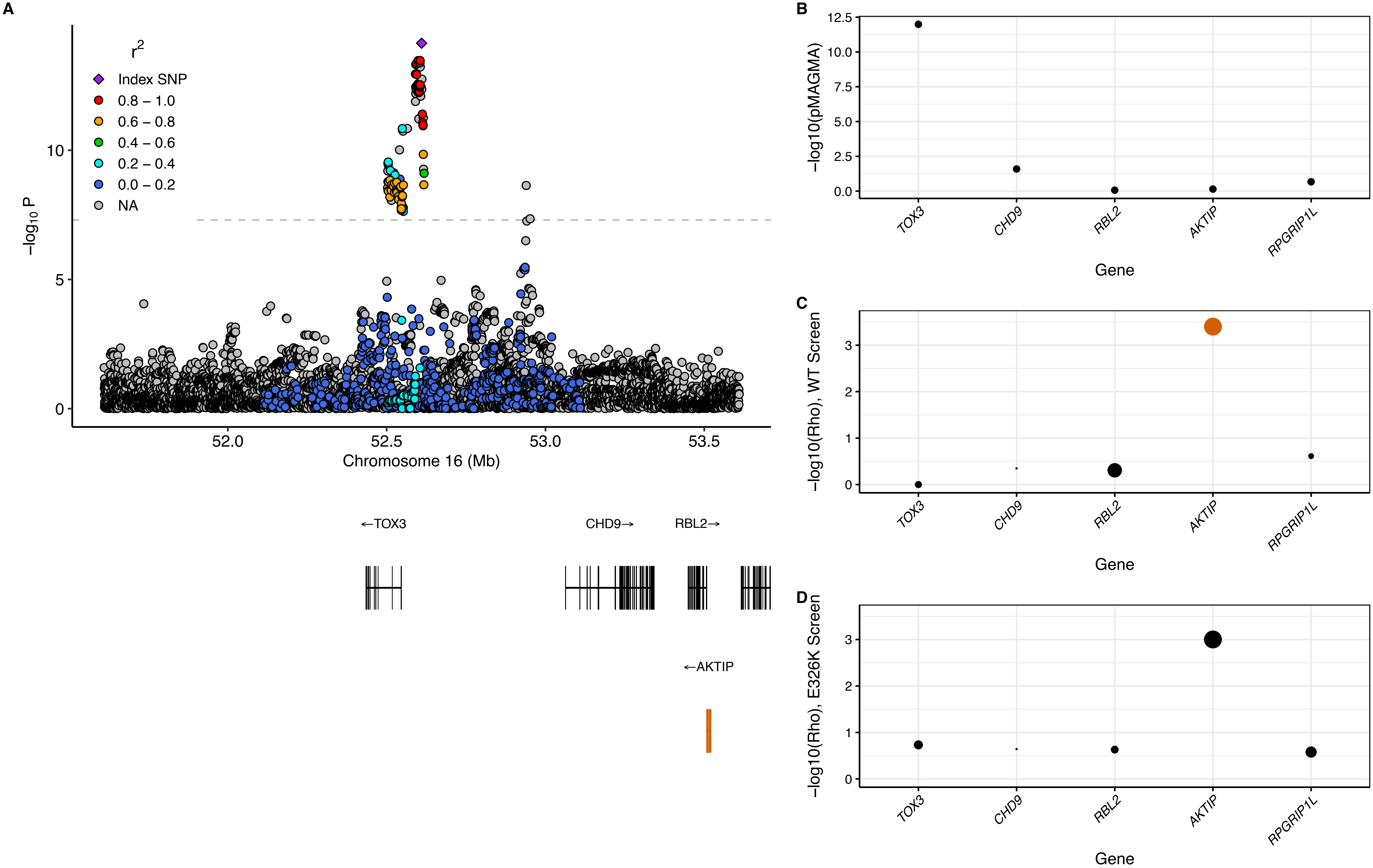

### Supplementary Figure 44: PD GWAS and GCase activity screen results for *CHD9* locus (locus #105)

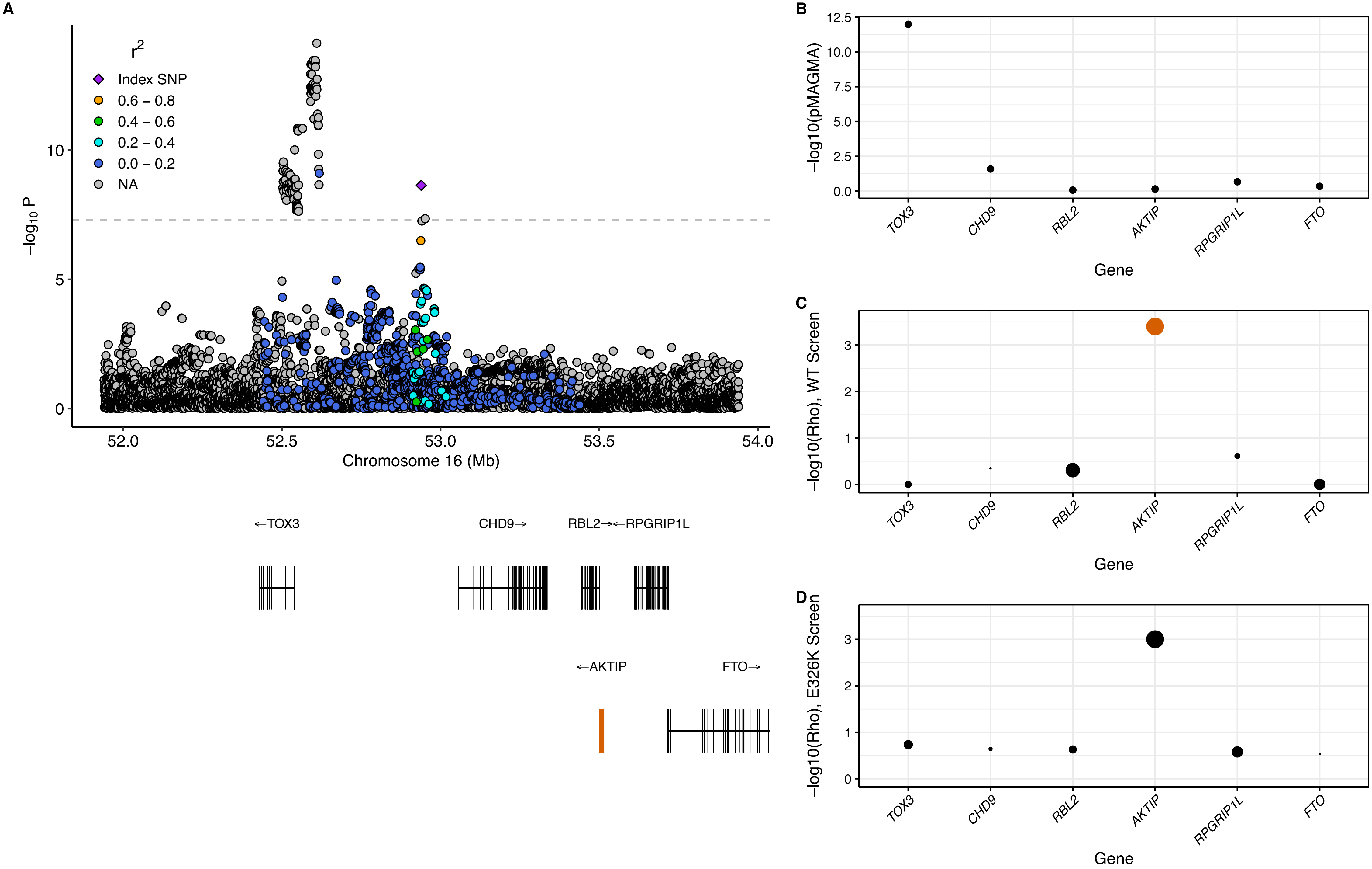

### Supplementary Figure 45: PD GWAS and GCase activity screen results for *GP1BA* locus (locus #106)

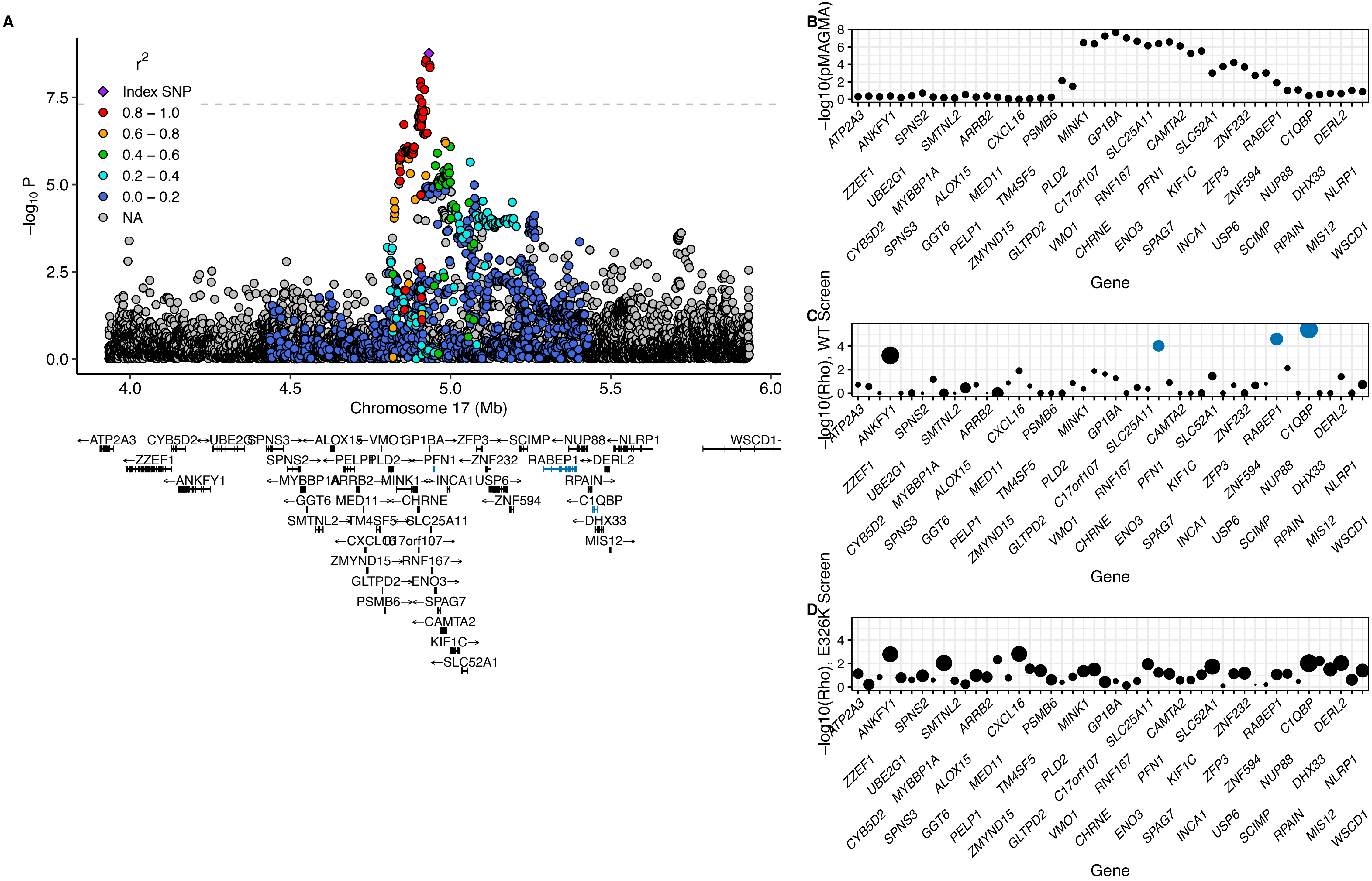

### Supplementary Figure 46: PD GWAS and GCase activity screen results for *PHF23, FXR2* locus (locus #107)

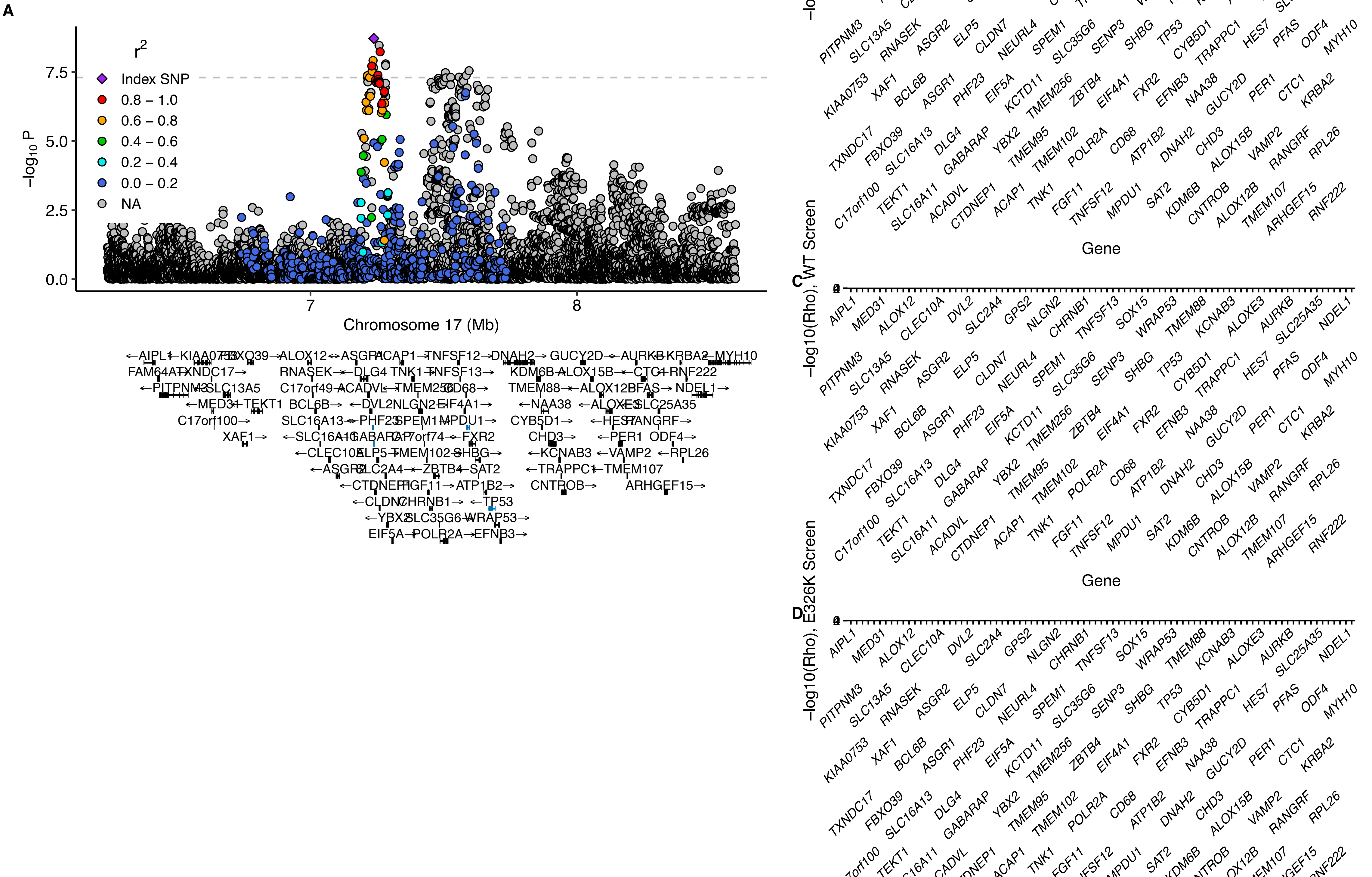

### Supplementary Figure 47: PD GWAS and GCase activity screen results for *NCOR1* locus (locus #108)

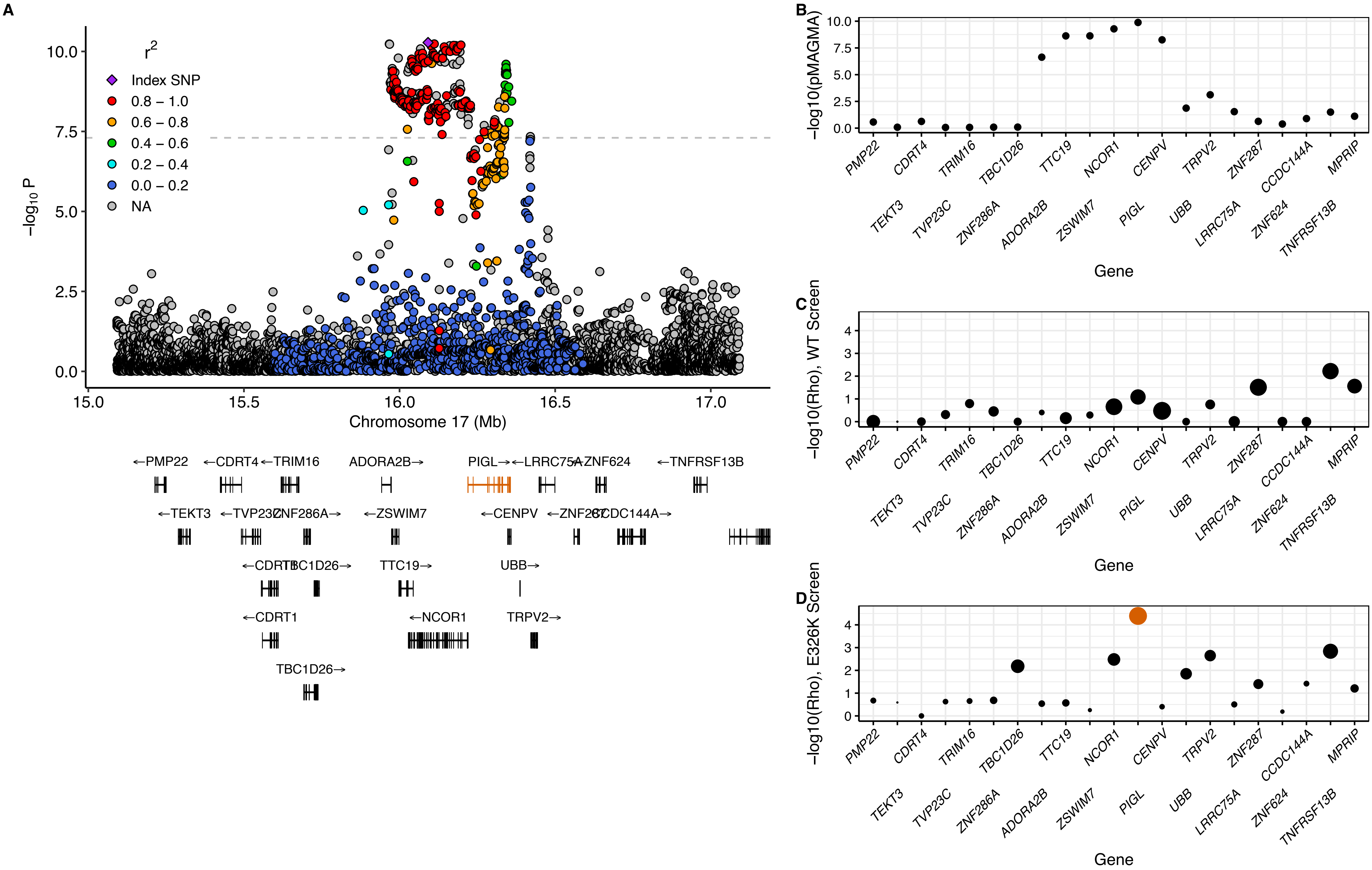

### Supplementary Figure 48: PD GWAS and GCase activity screen results for *SREBF1* locus (locus #109)

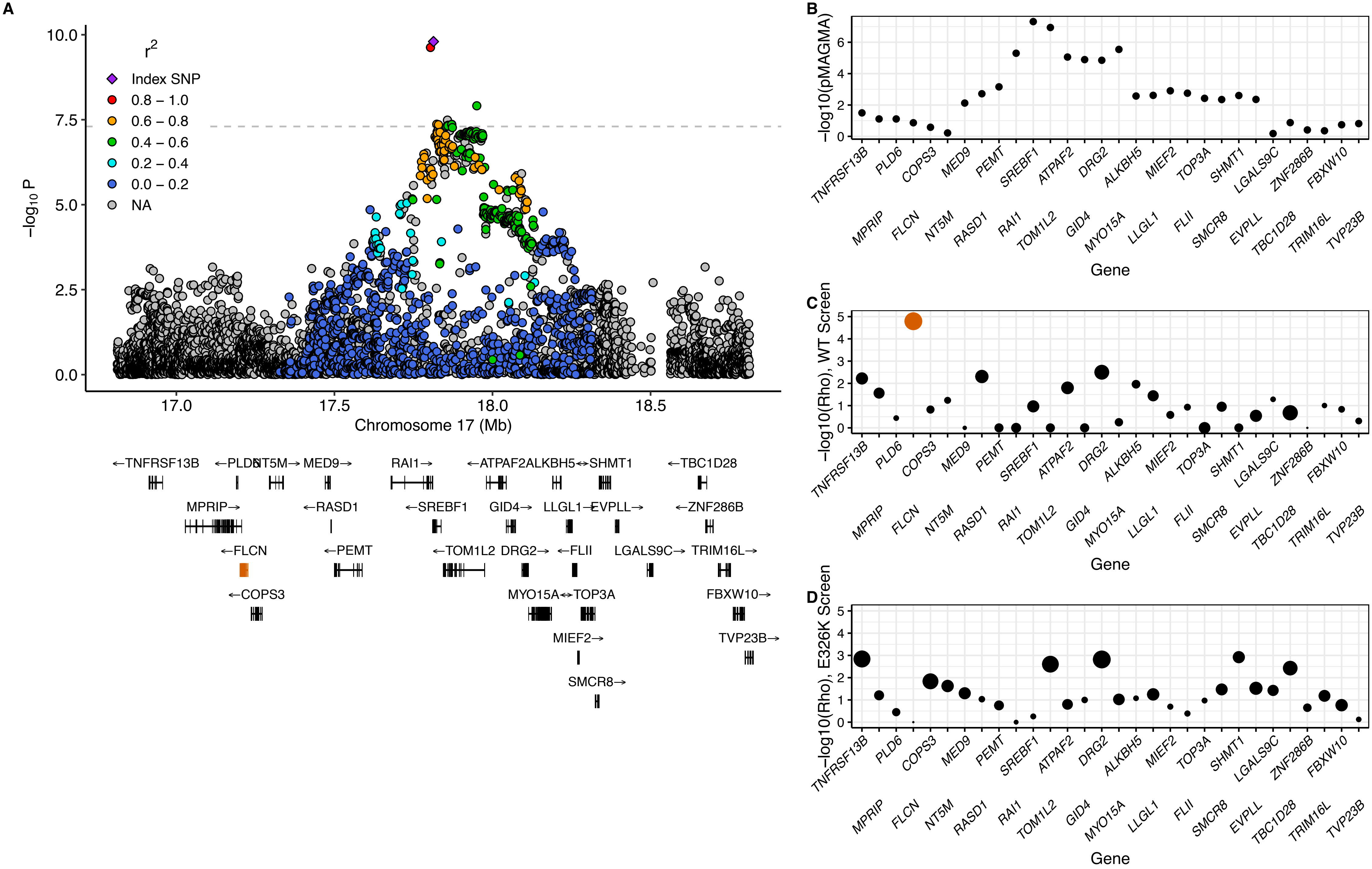

### Supplementary Figure 49: PD GWAS and GCase activity screen results for *OMG* locus (locus #110)

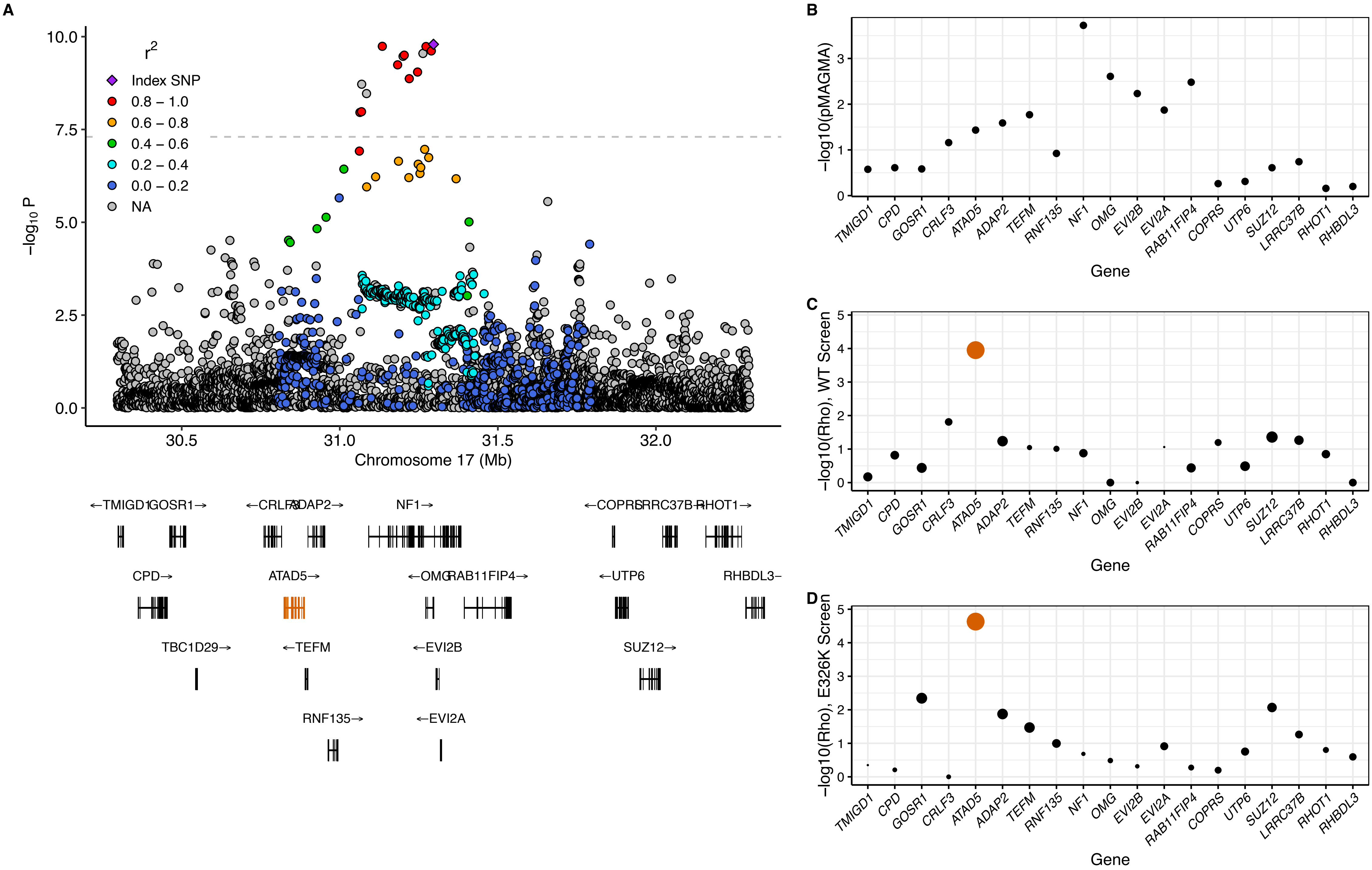

### Supplementary Figure 50: PD GWAS and GCase activity screen results for *TUBG1* locus (locus #111)

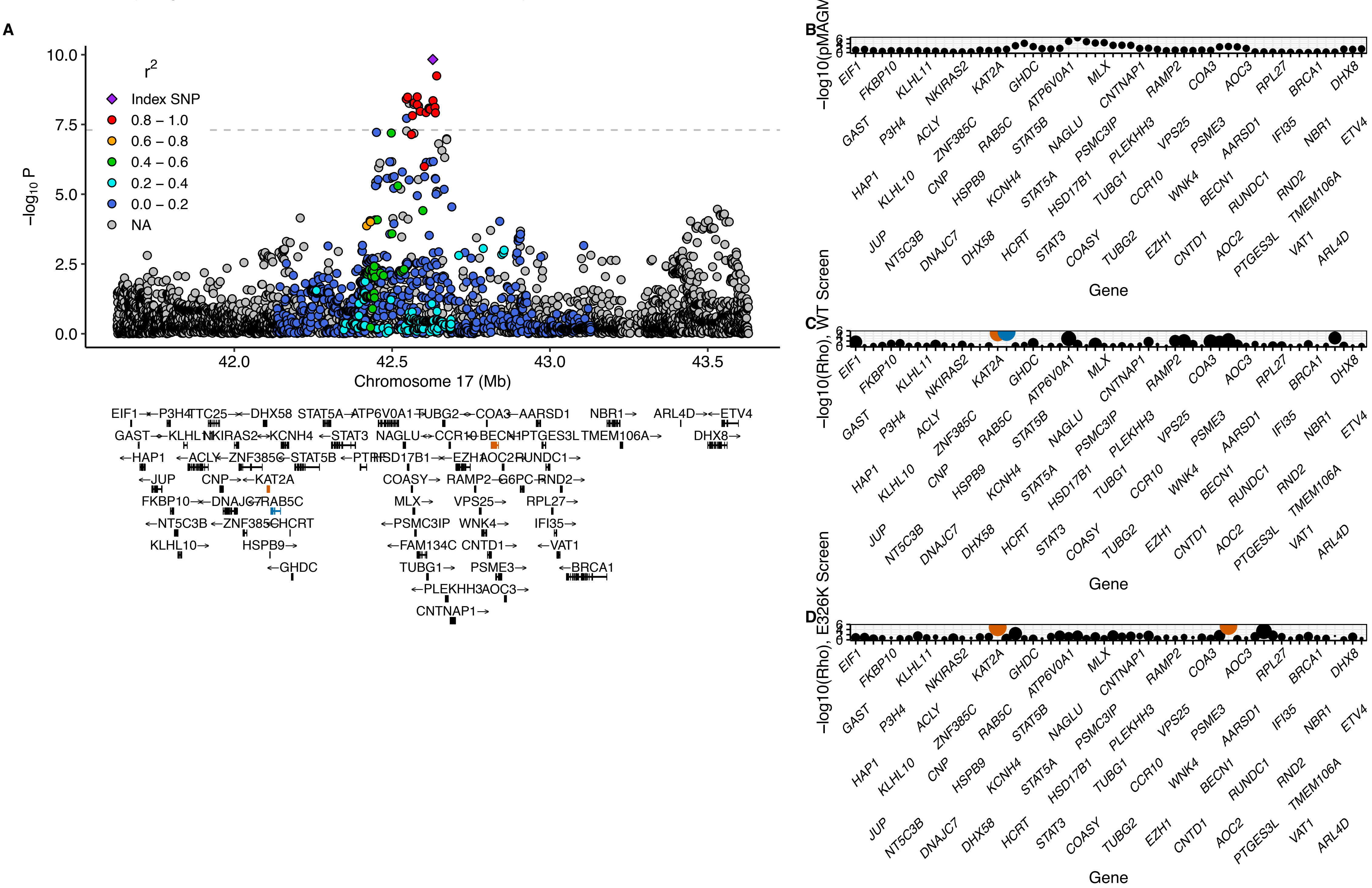

### Supplementary Figure 51: PD GWAS and GCase activity screen results for *GRN, GPATCH8/GRN* locus (locus #112)

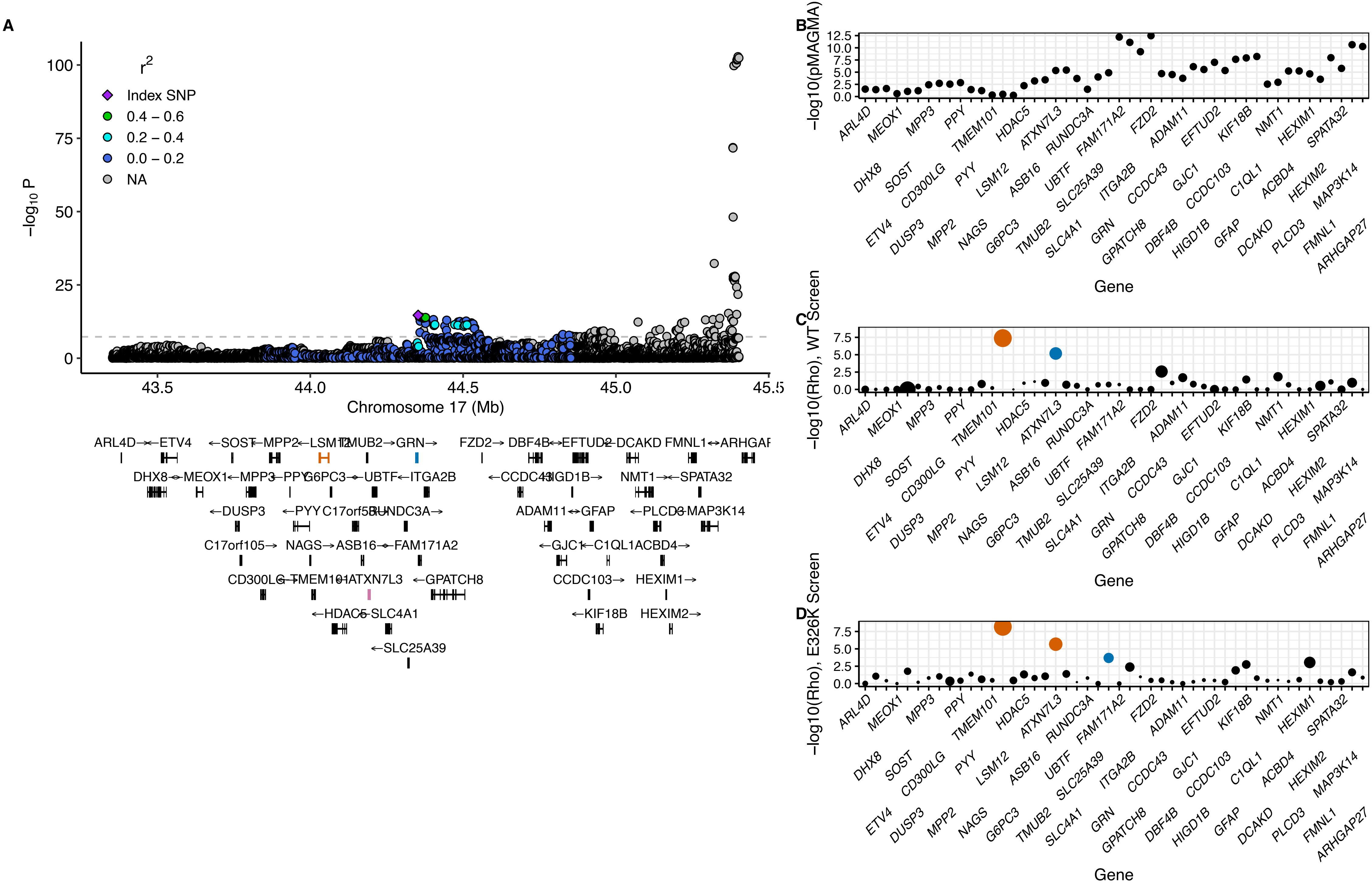

### Supplementary Figure 52: PD GWAS and GCase activity screen results for *KANSL1* locus (locus #113)

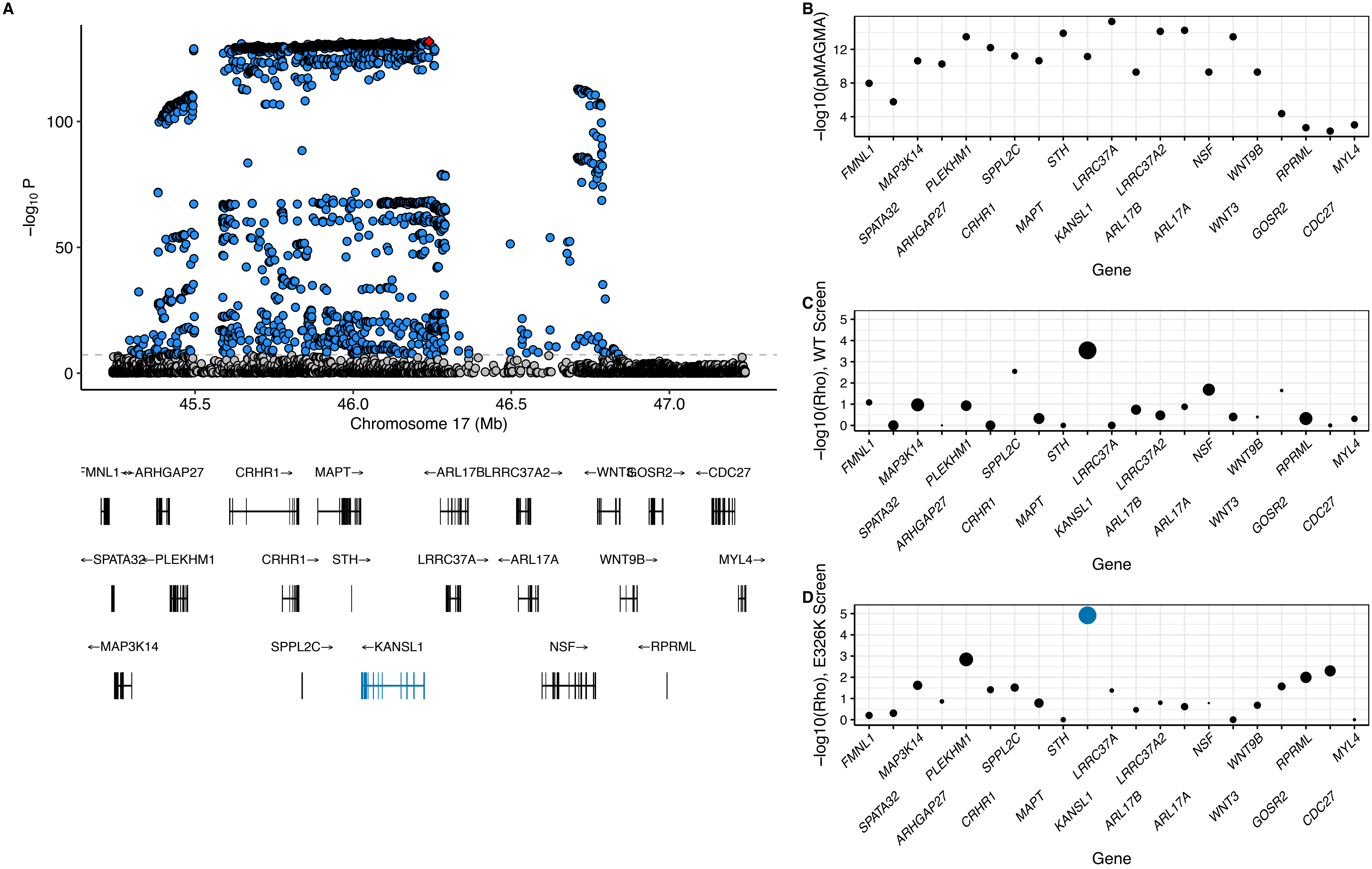

### Supplementary Figure 53: PD GWAS and GCase activity screen results for *BRIP1, MED13* locus (locus #116)

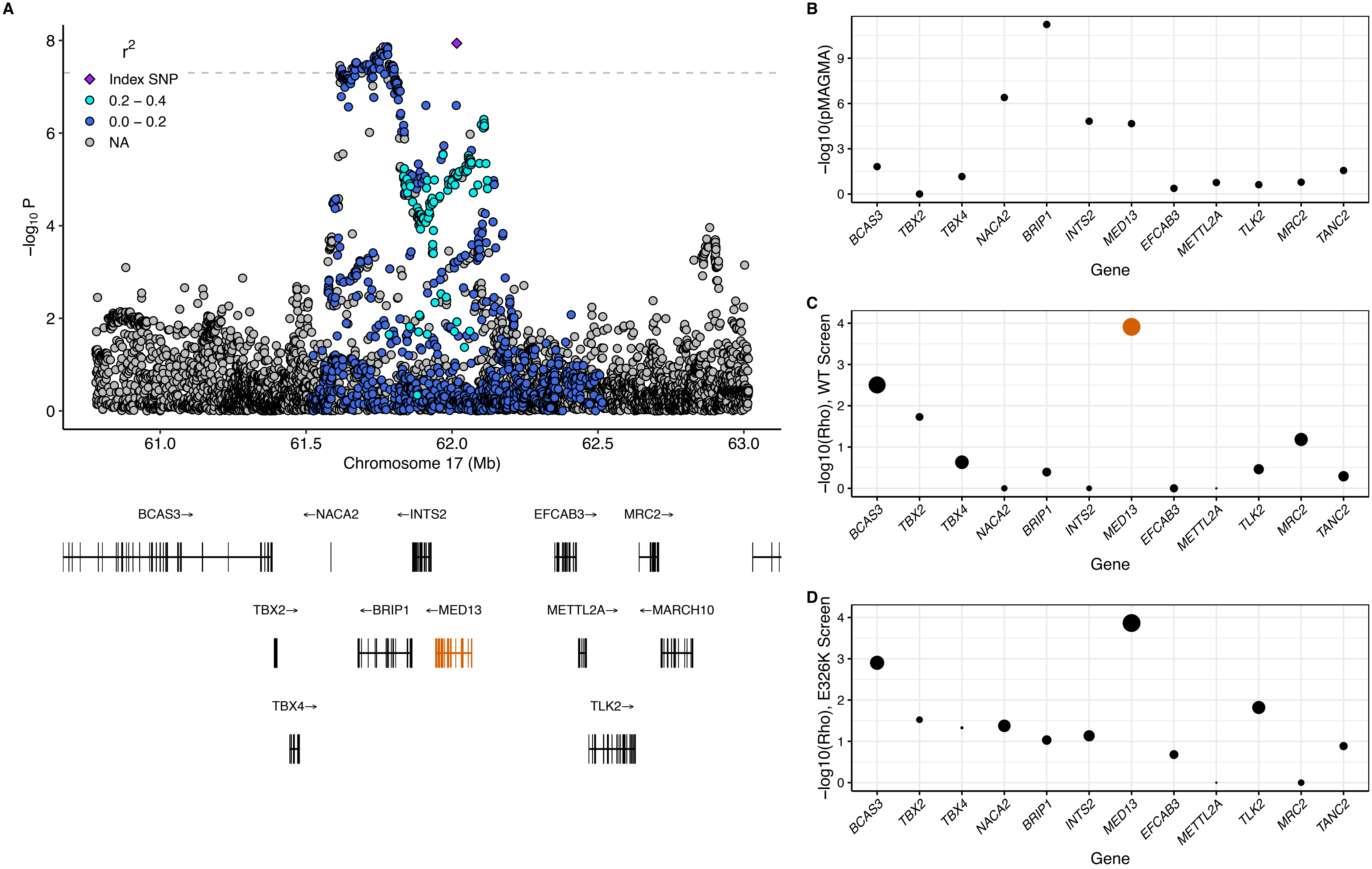

### Supplementary Figure 54: PD GWAS and GCase activity screen results for *SLC16A6* locus (locus #117)

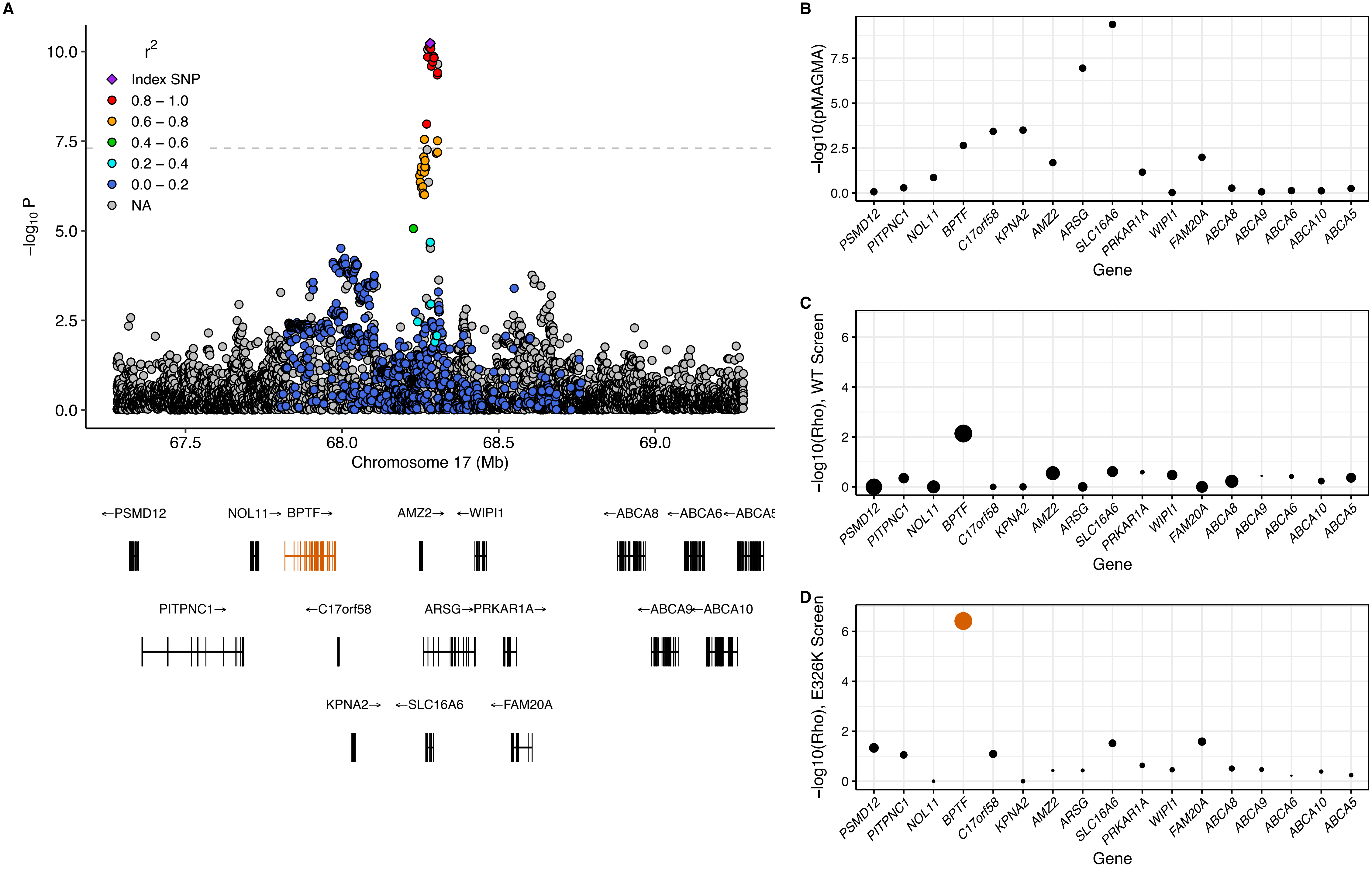

### Supplementary Figure 55: PD GWAS and GCase activity screen results for *DNAH17* locus (locus #118)

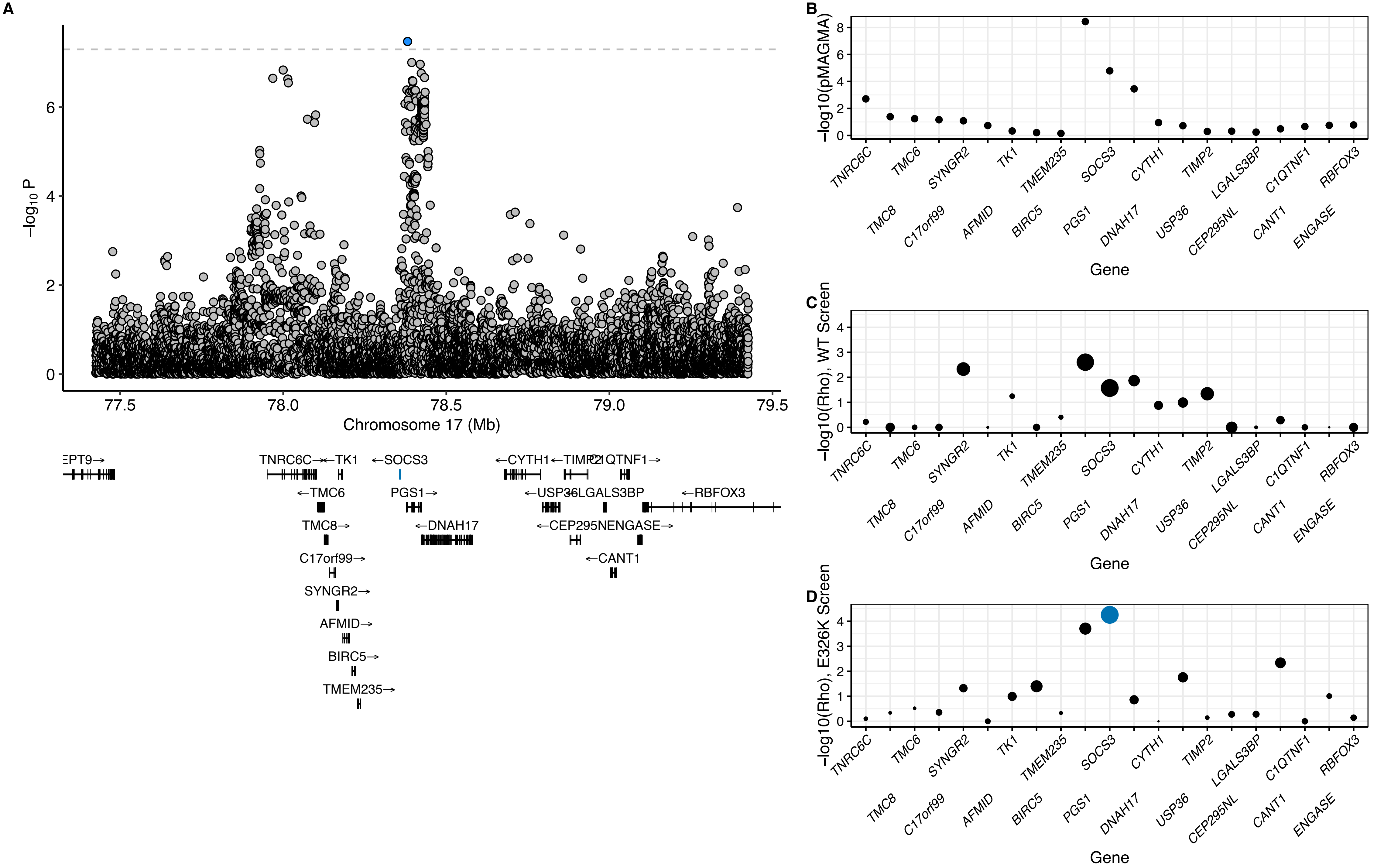

### Supplementary Figure 56: PD GWAS and GCase activity screen results for *ASPSCR1* locus (locus #119)

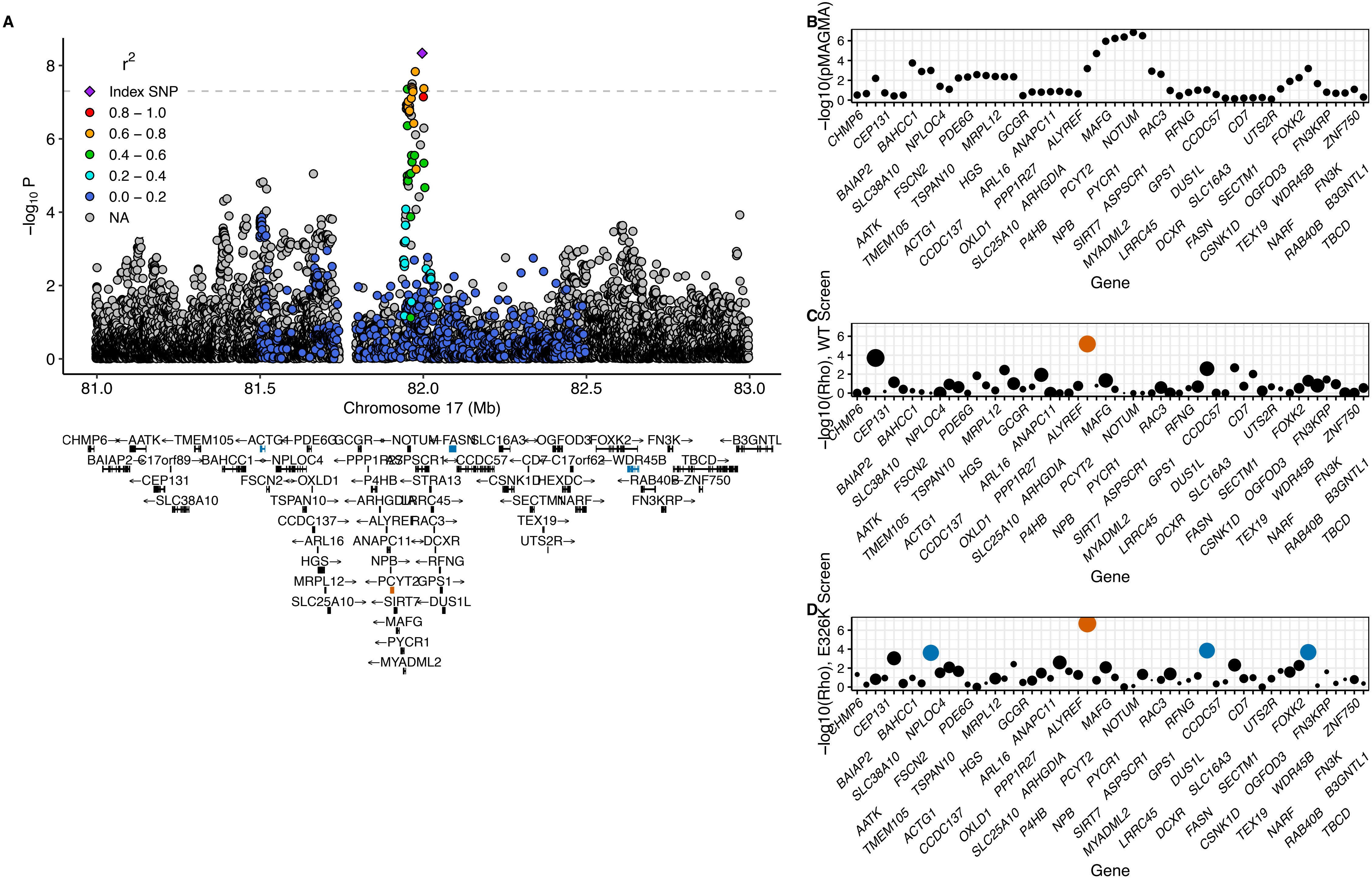

### Supplementary Figure 57: PD GWAS and GCase activity screen results for *SPPL2B* locus (locus #122)

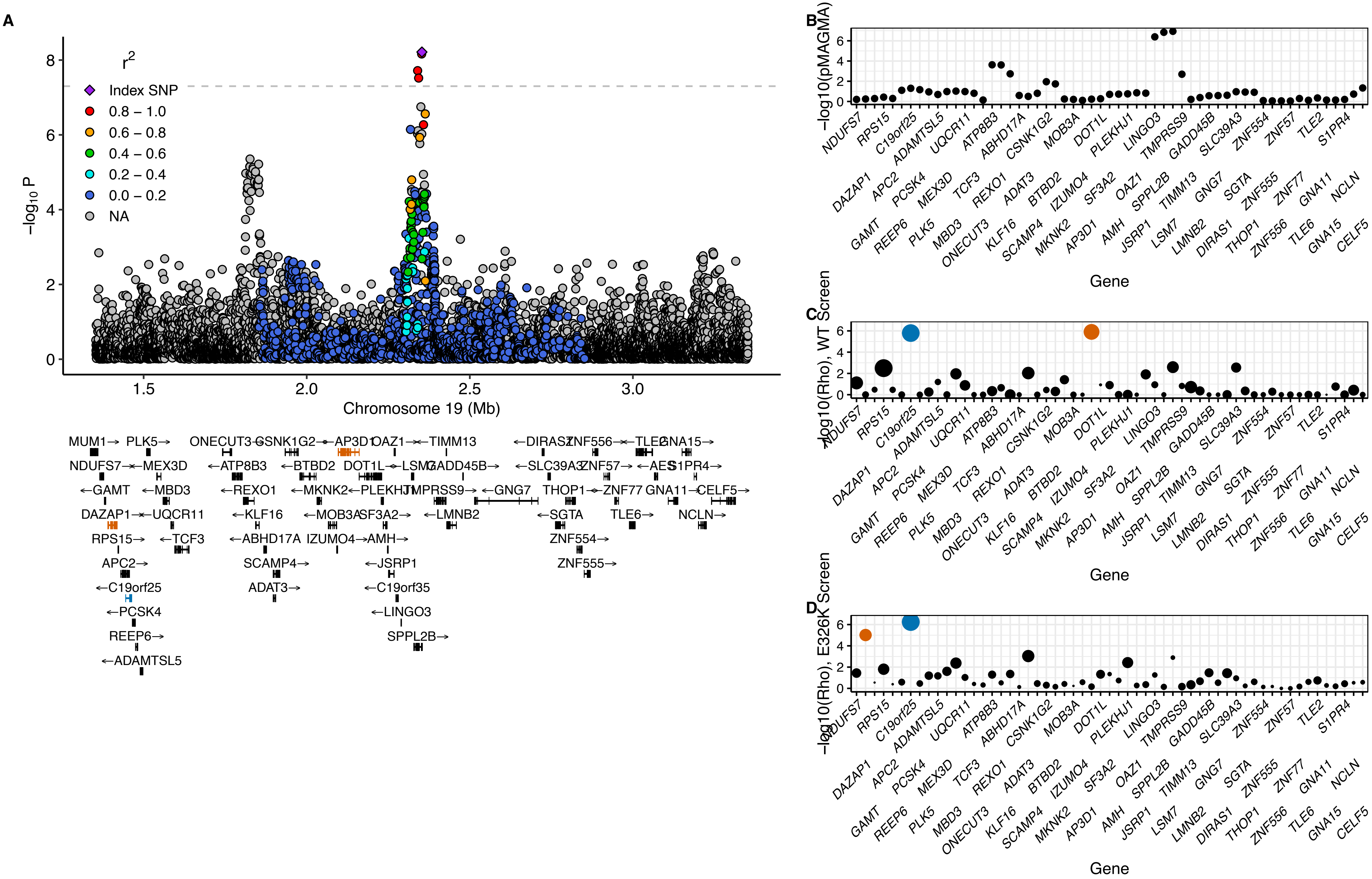

### Supplementary Figure 58: PD GWAS and GCase activity screen results for *ELL* locus (locus #123)

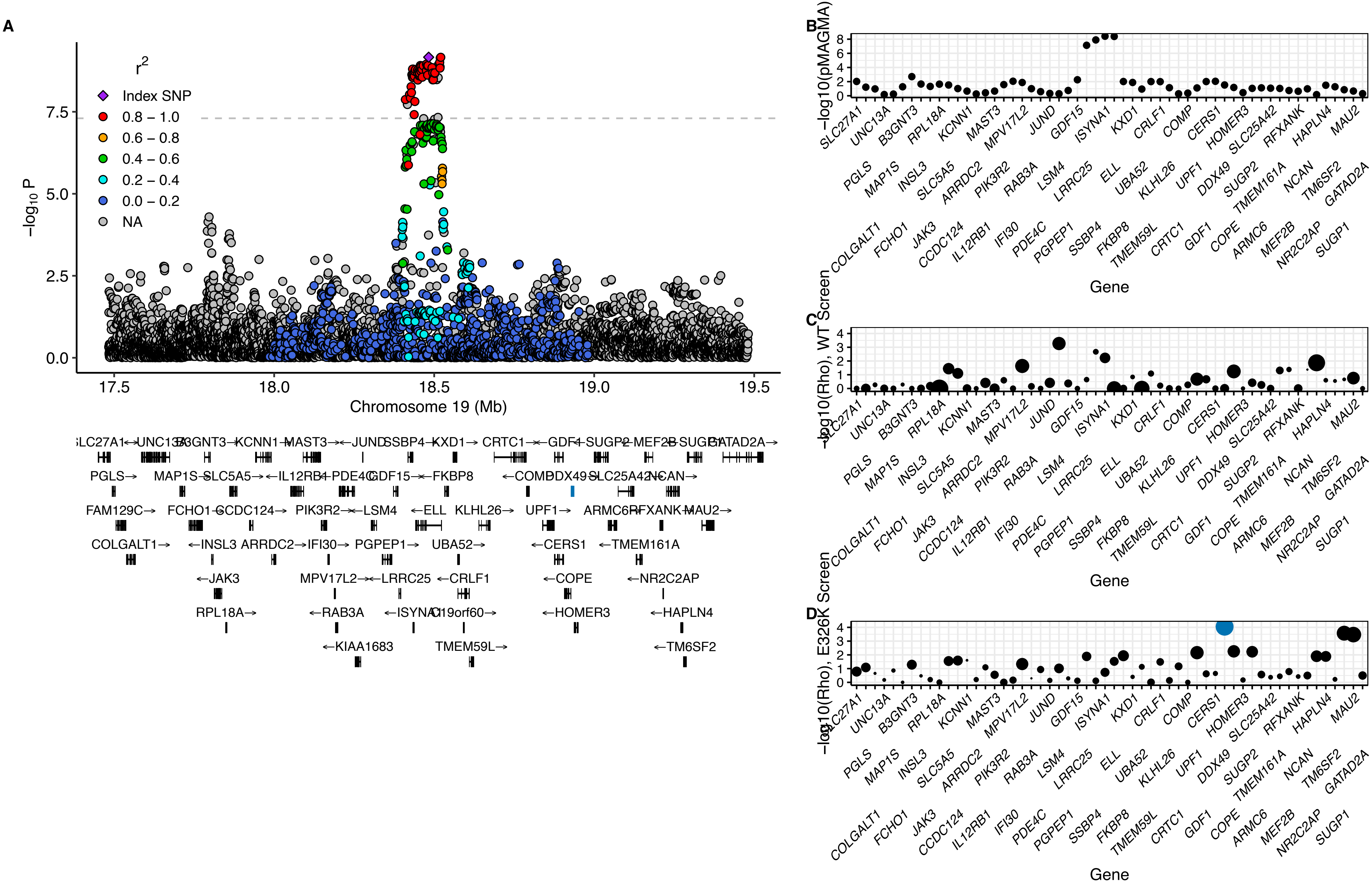

### Supplementary Figure 59: PD GWAS and GCase activity screen results for *PDCD5* locus (locus #124)

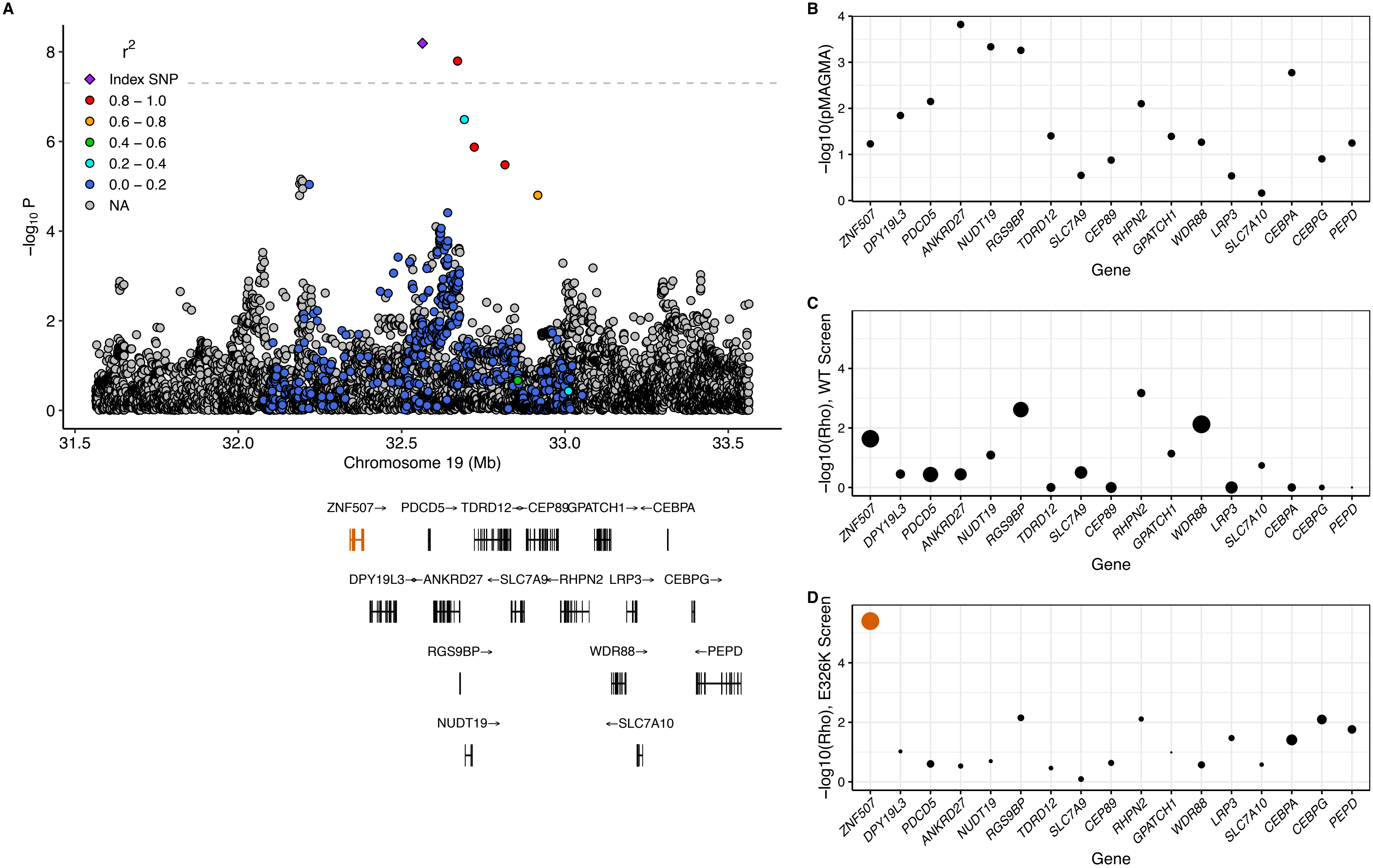

### Supplementary Figure 60: PD GWAS and GCase activity screen results for *LZTS3* locus (locus #126)

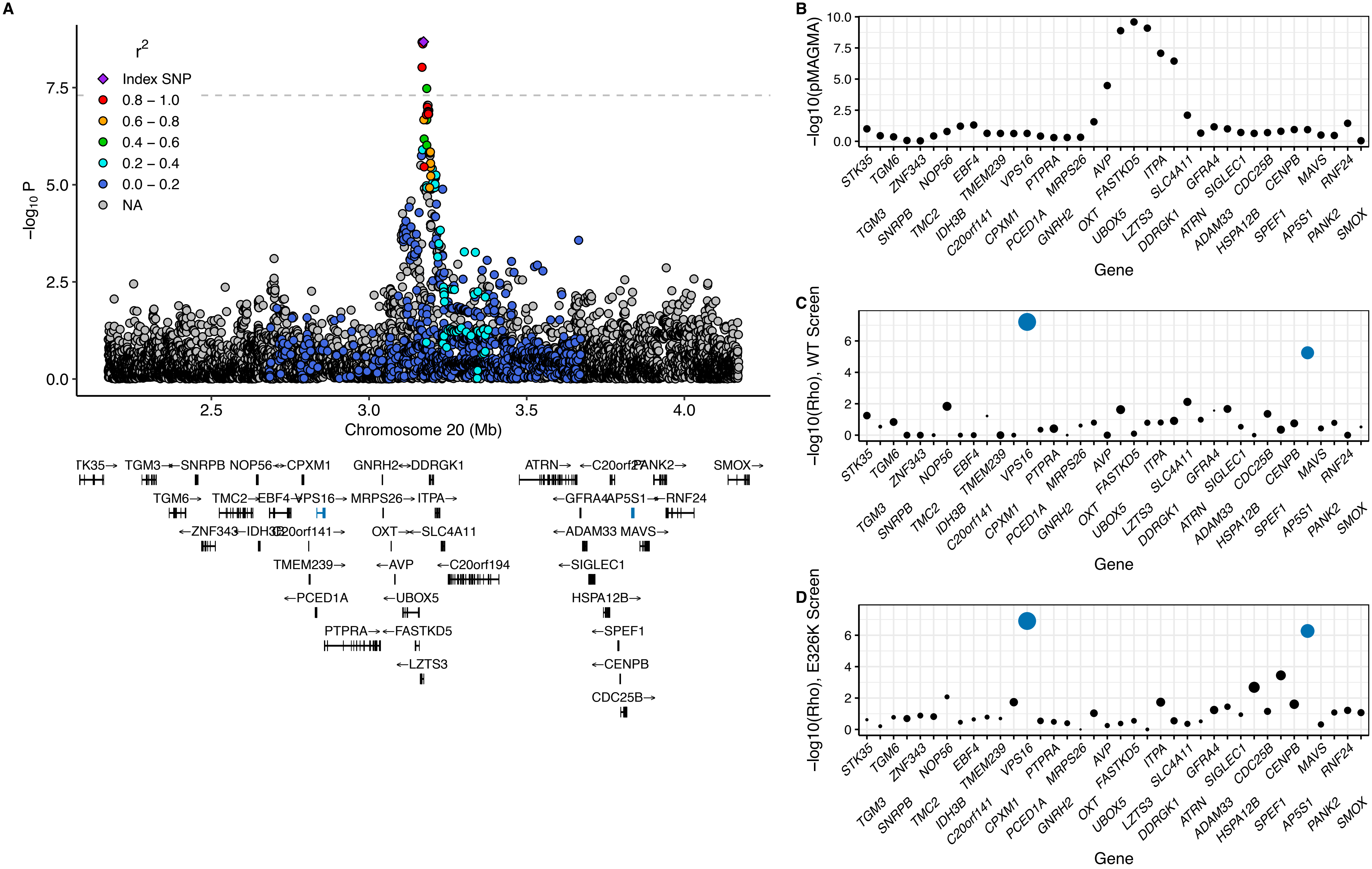

### Supplementary Figure 61: PD GWAS and GCase activity screen results for *CRLS1* locus (locus #127)

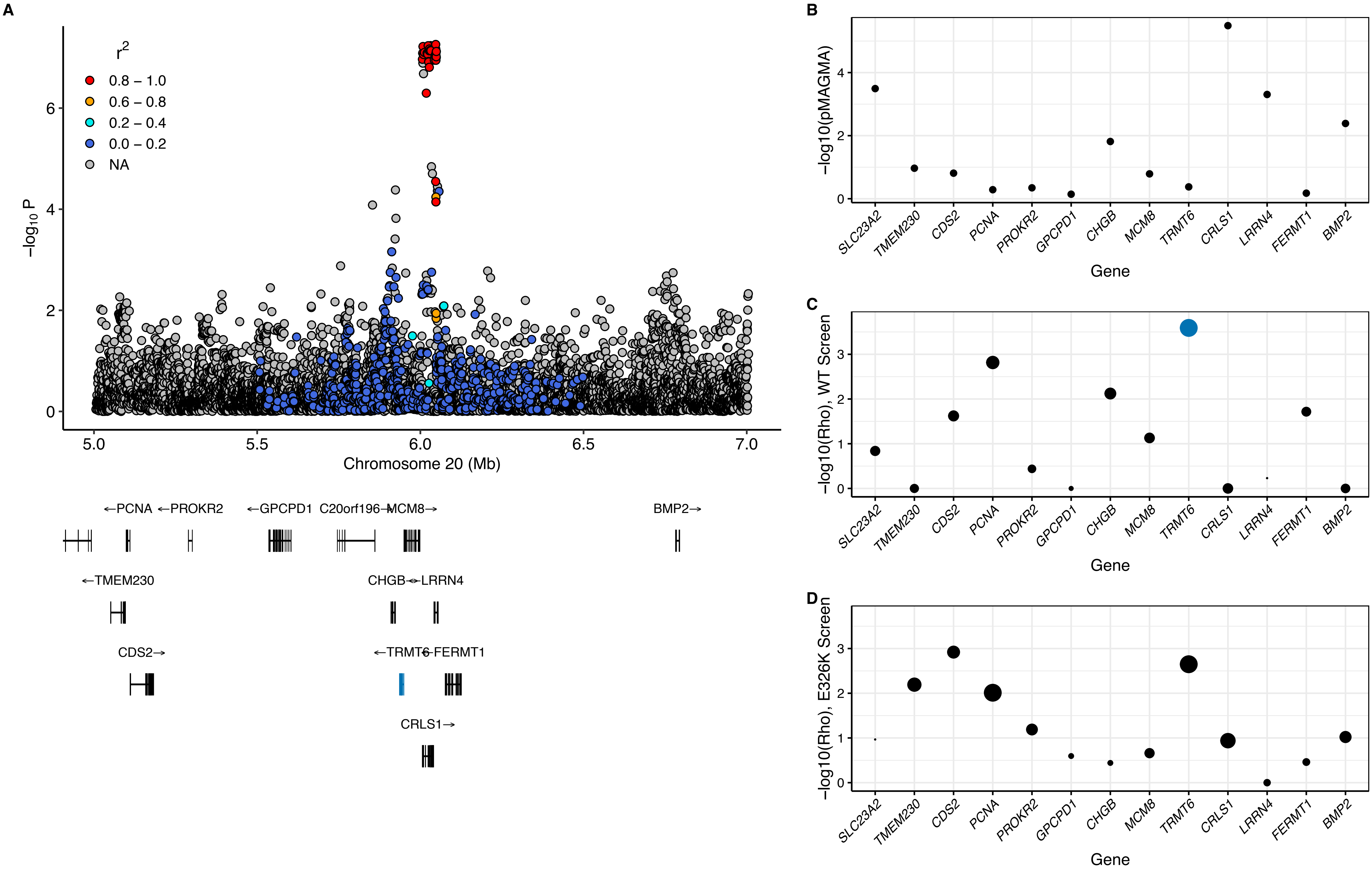

### Supplementary Figure 62: PD GWAS and GCase activity screen results for *TPX2* locus (locus #128)

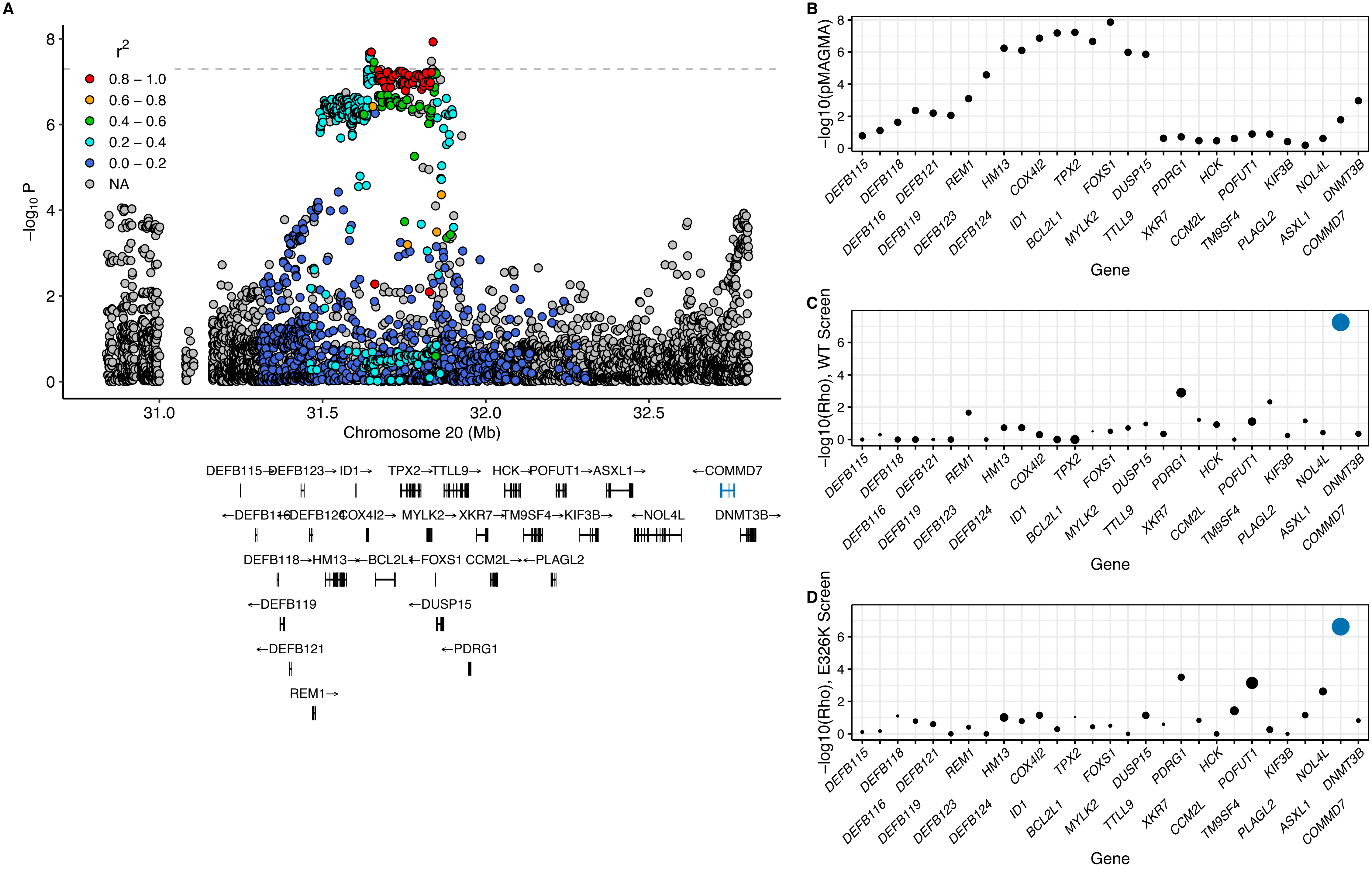

### Supplementary Figure 63: PD GWAS and GCase activity screen results for *PTPN1* locus (locus #129)

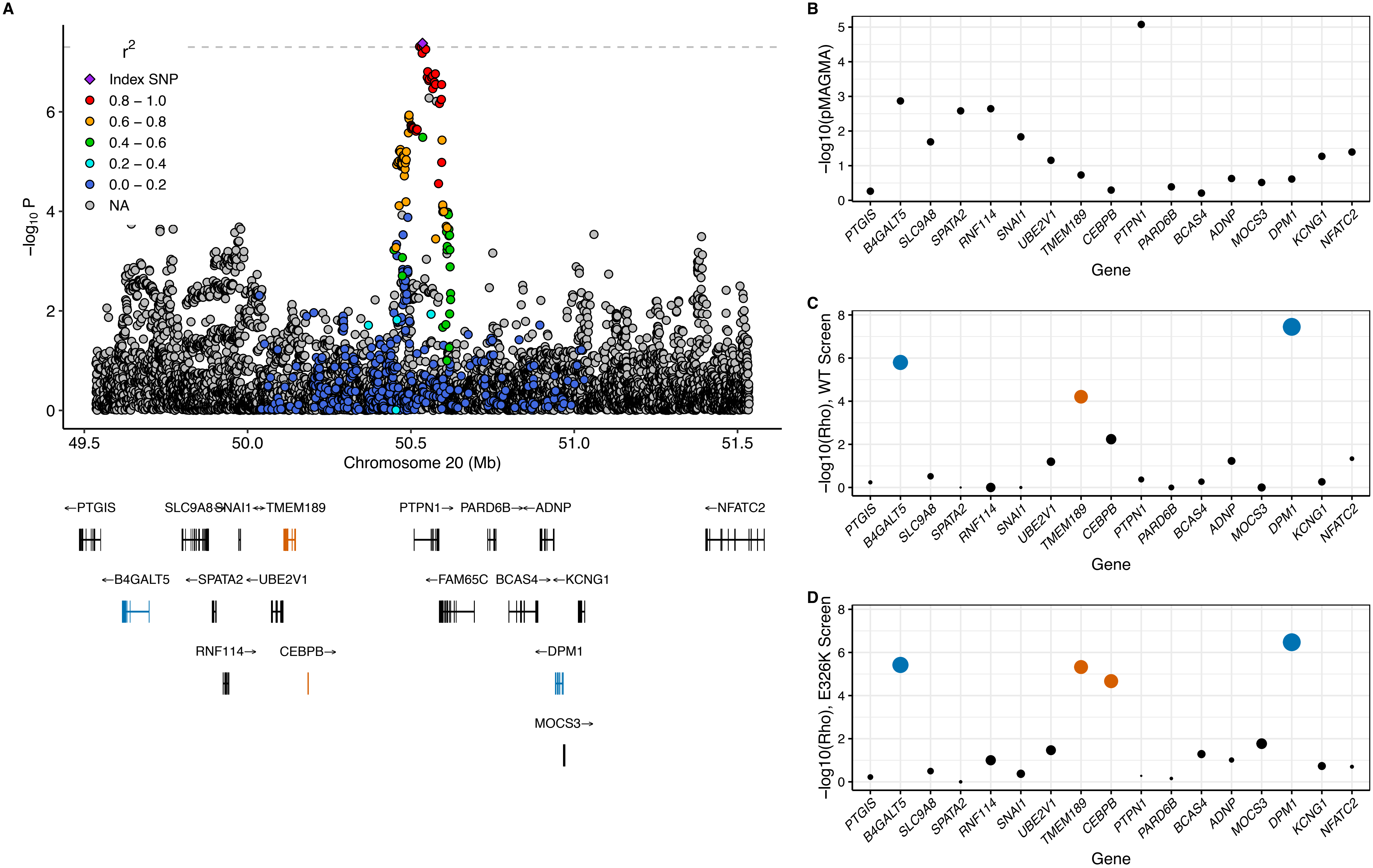

### Supplementary Figure 64: PD GWAS and GCase activity screen results for *DYRK1A* locus (locus #130)

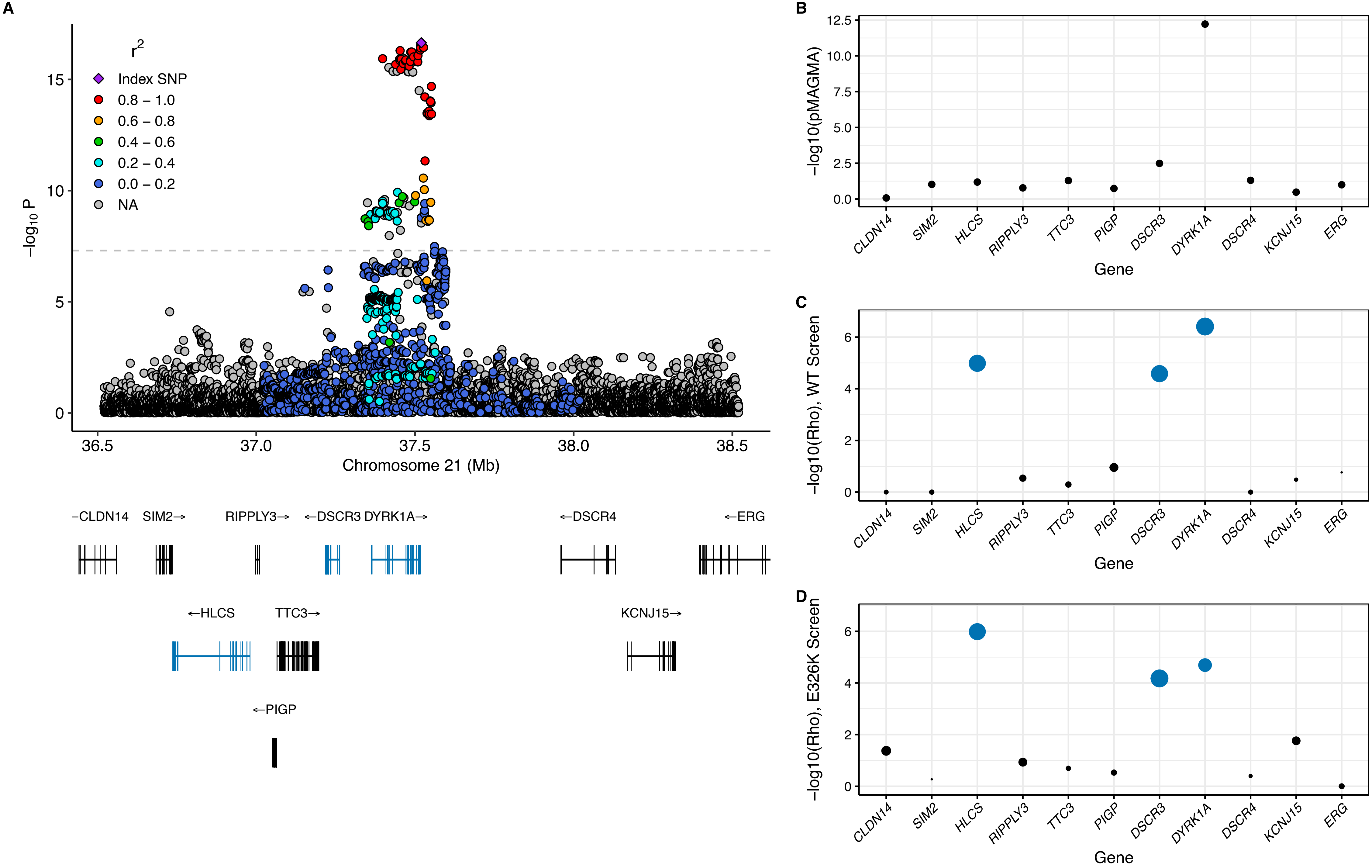

### Supplementary Figure 65: PD GWAS and GCase activity screen results for *TRPM2* locus (locus #133)

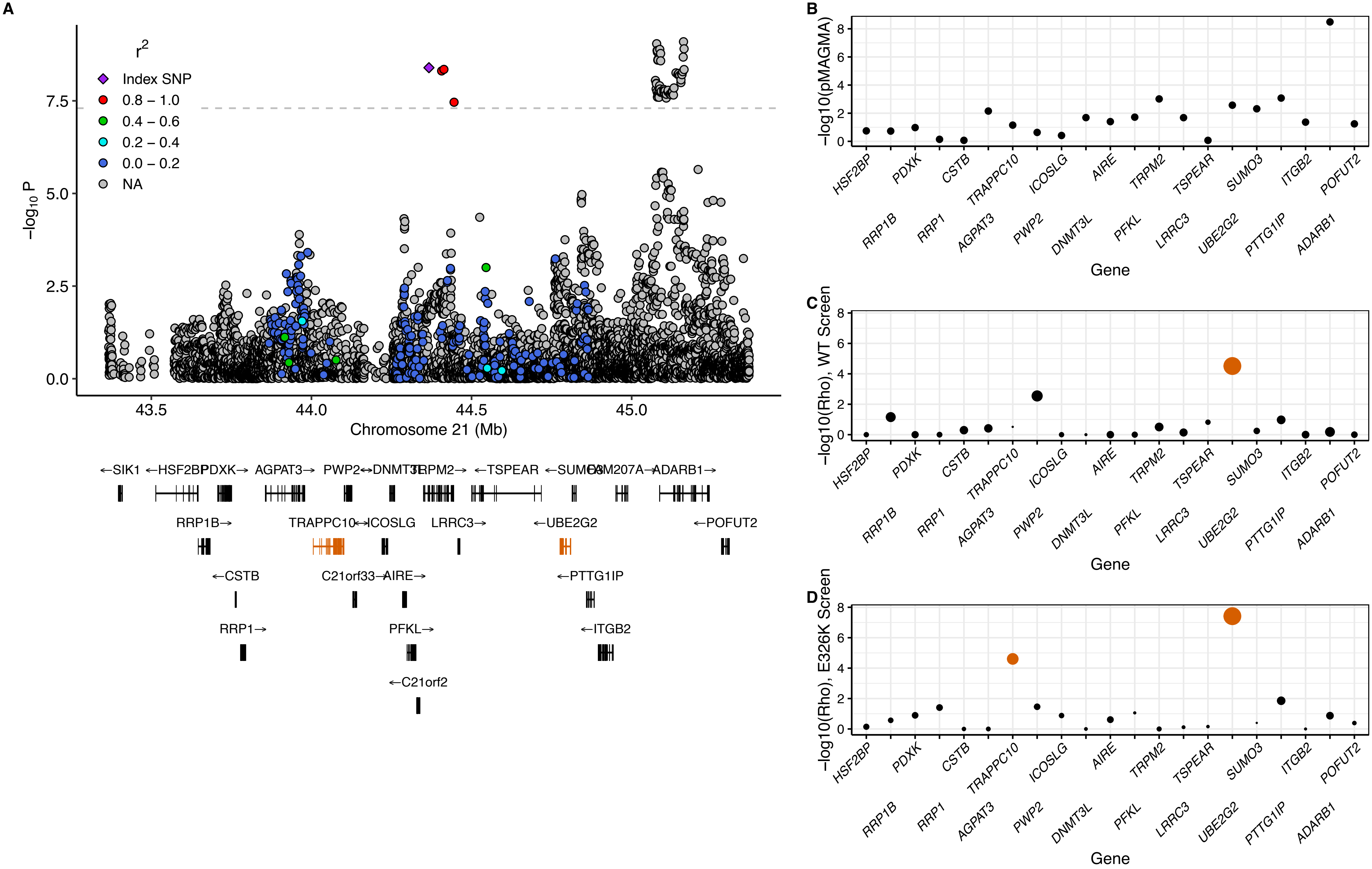

### Supplementary Figure 66: PD GWAS and GCase activity screen results for *ADARB1* locus (locus #134)

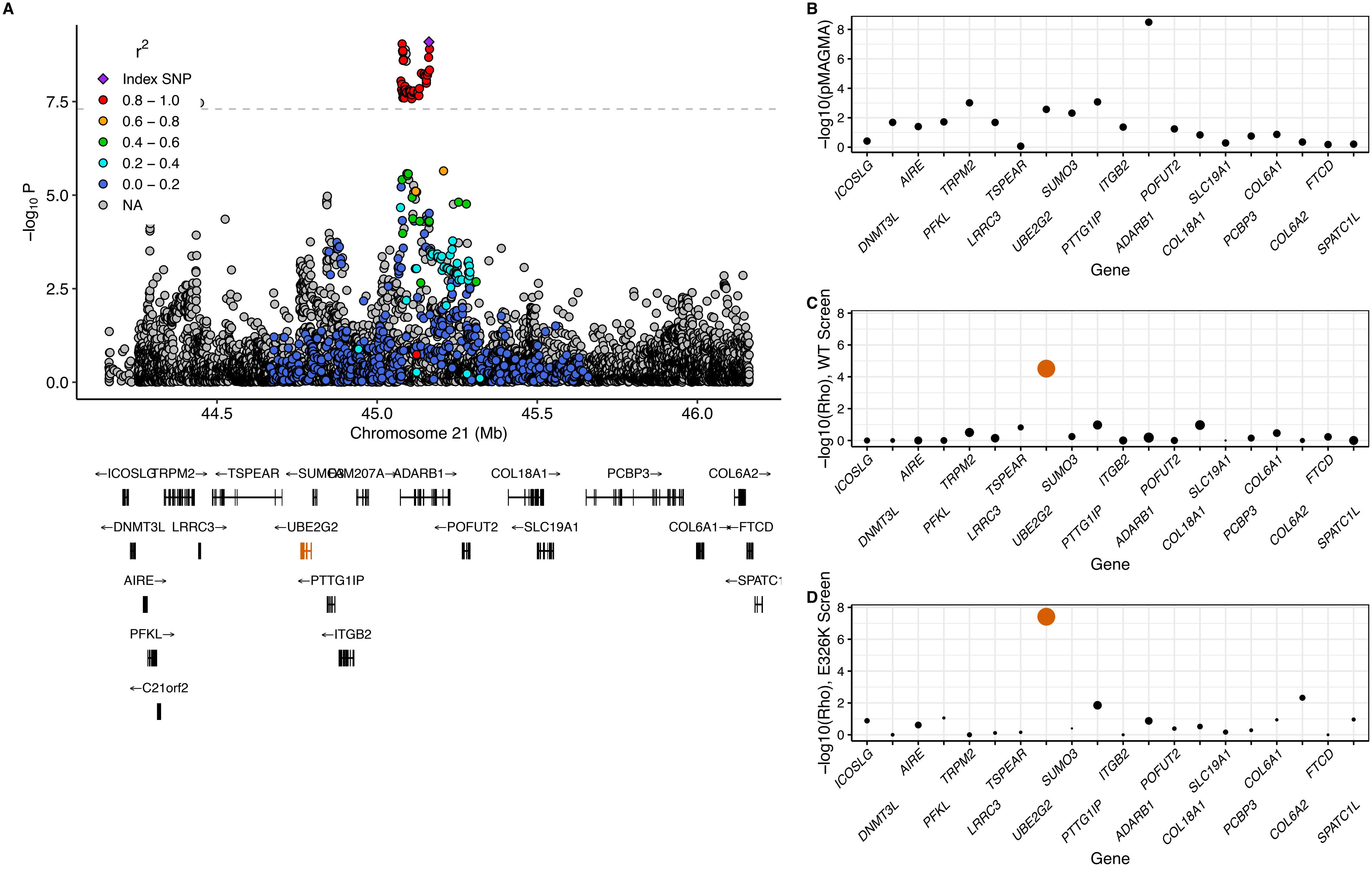

### Supplementary Figure 67: Raw western blots from Extended Data Figure 7

#### **A** Extended Data Figure 7A western blots

Top blots (WT)

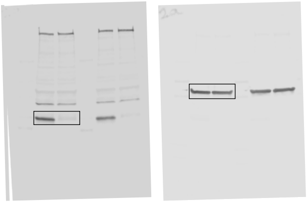

Bottom blots (E326K)

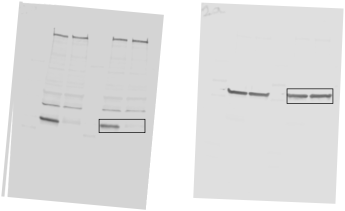

#### **B** Extended Data Figure 7B western blots

Top blots (WT)

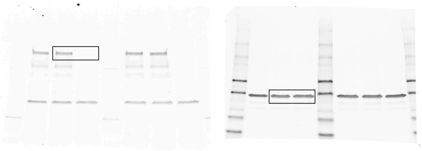

Bottom blots (E326K)

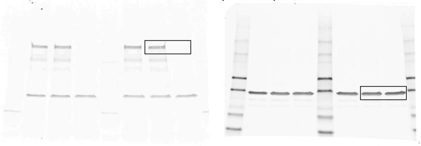

#### **C** Extended Data Figure 7C western blots

Top blots (WT)

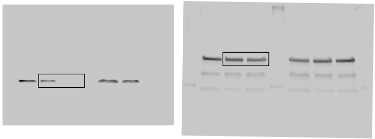

Bottom blots (E326K)

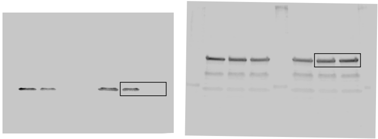

#### **D** Extended Data Figure 7D western blots

Top blots (WT)

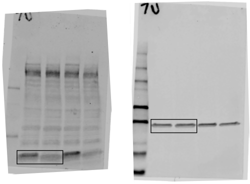



Bottom blots (E326K)

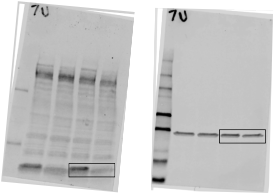



#### **E** Extended Data Figure 7E western blots

Top blots (WT)

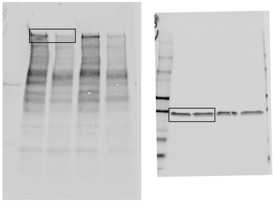

Bottom blots (E326K)

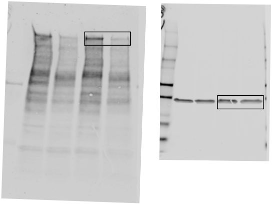
